# Inverted substrate specificity in a thermostable NylB-type nylonase: structural basis and engineering for nylon-6 degradation

**DOI:** 10.64898/2026.12.20.775558

**Authors:** Zhenyu Hu, Jaeick Lee, Gaia Rota, Daria Trofimova, Alana M. M. Rangaswamy, Jeffrey W. Keillor, George C. diCenzo, John S. Allingham, David L. Zechel, Graeme W. Howe

**Author notes:** These authors contributed equally to this work (Zhenyu Hu, Jaeick Lee). Present address: Department of Chemistry, McGill University, 801 Sherbrooke Street West, Montreal, QC H3A 0B8, Canada.

## Abstract

Presumed to hydrolyse only chain ends, NylB-type nylonases have been less studied than the endohydrolytic NylC enzymes. Sequence similarity networks identified TmbB, a NylB-type enzyme from a *Thermomicrobiales* bacterium, more thermostable than NylB_p2_ (*T*_m_ = 59.7 vs. 45.7 °C) and retaining activity over seven days at 40 °C, where NylB_p2_ is completely inactivated within 3 hours. Against nylon oligomers and mimics, TmbB inverts NylB_p2_ specificity, disfavouring substrates with terminal amines, and preferring longer oligomers over the nylon-6 dimer. Structures of the apoenzyme and four enzyme-substrate complexes, the first for a natural NylB-type enzyme, reveal the molecular basis for these differences. In TmbB, H212 replaces the aspartate that anchors the dimer substrate’s ammonium group in NylB_p2_, so TmbB cannot bind this substrate productively, while compounds lacking terminal ammonium groups bind with their scissile carbonyl positioned in TmbB’s oxyanion hole. A tetrameric nylon-6 analogue adopts two binding registers, one positioning an internal amide in the active site, consistent with the observed cleavage of this bond in solution. The NylB family is therefore not strictly exohydrolytic. Structure-guided substitutions increased monomer release from nylon-6 film 23-fold, making the NylB family, with no member discovered since 1993, a credible starting point for nylon biorecycling catalysts.

**Entry for the Table of Contents:** No naturally occurring NylB-type nylonase had been described since 1993. Mining thermophile genomes yielded TmbB, which is stable to 55 °C and, unlike the archetype NylB_p2_, prefers longer nylon-6 (PA6) oligomers over the dimer. Crystal structures of four enzyme-substrate complexes reveal an open active-site channel that permits cleavage of internal amides, and guided variants that release 23-fold more monomer from nylon-6 film.

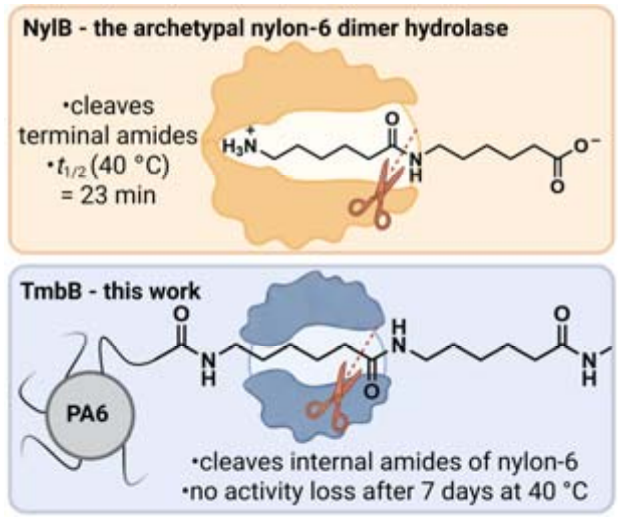

## Introduction

Plastics are essential to modern society, and their durability and chemical inertness underpin their widespread utility.[1] However, this stability has also led to the global plastic waste crisis, as most waste plastic cannot be recycled or degraded in an economically viable and sustainable manner. Consequently, enormous quantities of plastic waste accumulate in landfills and natural ecosystems worldwide.[1, 2] Biocatalysis offers a route to sustainable biorecycling of plastics with hydrolysable bonds, as shown for polyethylene terephthalate (PET), where protein engineering has produced hydrolases that are being piloted for PET depolymerization at industrial scale.[3–7] Far less progress has been made with nylon hydrolases (nylonases), despite polyamide production reaching 8.7 million tonnes in 2024, and almost none of the corresponding wastes being recycled.[4] For example, the Plastics-Active Enzymes Database (PAZy) lists over 300 functionally characterized PETases, but only 65 nylonases.[8–10]

Nylonases were first identified in *Paenarthrobacter ureafaciens* KI72, which grows on nylon-6 oligomers as its sole carbon and nitrogen source. [4, 11] Three enzymes were proposed to convert nylon-6 to 6-aminohexanoate (6-AHA): the cyclic dimer hydrolase NylA_p2_, the linear dimer hydrolase NylB_p2_ (UniProt ID: P07061), and the oligomer hydrolase NylC_p2_, which degrades nylon-6 to the linear dimer (Scheme 1).[12] The NylC family has attracted the greatest interest, because these enzymes cleave nylon-6 strands at many points within a chain (i.e. endohydrolytically) rather than only at its ends.[13] This has motivated the discovery of new NylCs through culture-based isolation and genome mining, with one recent study almost doubling the number of known NylCs.[4, 11, 14, 15] However, no naturally occurring NylC-type enzyme identified to date has the catalytic efficiency required for industrial nylon biorecycling.[8, 13, 14] Since nylon depolymerization is slow, thermostable enzymes with prolonged active lifetimes will be essential for the development of scalable nylon biorecycling.

**Scheme 1.**
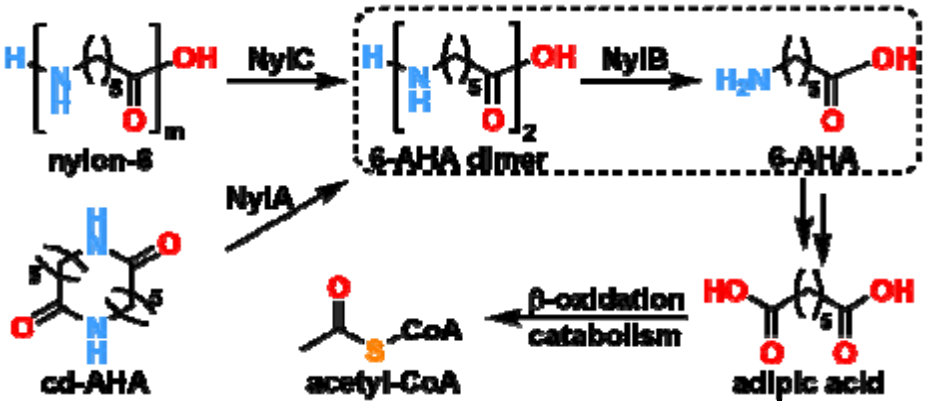
The proposed nylon-6 metabolic pathway in *P. ureafaciens* KI72.[12, 16] NylC hydrolases cleave polymer strands to produce the linear dimer of 6-AHA, while NylA hydrolases cleave the cyclic by-product of nylon-6 manufacturing (cd-AHA) to produce the same product. NylB hydrolases, the focus of this study, are annotated as exohydrolases that convert the linear dimer to 6-AHA.

In contrast to the NylC family, the NylB hydrolases have been little studied.[9, 13] The PAZy Database lists only NylB_p2_, NylB′_p2_, and NylB_NK87_ (a homologue from *Pseudomonas* sp. NK87) versus 62 NylC homologues.[8, 10] No new naturally occurring NylBs have been described since NylB_NK87_ was characterized in 1993.[17] NylB-type enzymes have recently been shown to be active towards both solid nylon-6 and nylon-6,6.[18] In the case of nylon-6, the monomer 6-AHA is the only product released,[19] while nylon-6,6 yields hexamethylenediamine and adipic acid as the major products.[18] It is unclear from these studies if NylB enzymes are producing these products in an exo- or endohydrolytic fashion. Overall, the lack of knowledge surrounding the NylB family, along with the need for nylonases with higher activities and thermostabilities, motivated our search for new NylB enzymes.

In this work, the thermostable NylB homologue TmbB was identified in the genome of a *Thermomicrobiales* bacterium using sequence similarity networks (SSNs). Activities against nylon oligomer mimics, site-directed mutagenesis, and five crystal structures reveal a substrate specificity that is inverted relative to the homologous NylB_p2_. TmbB also cleaves internal amides, indicating that the NylB family is not strictly exo-hydrolytic, as originally suggested for the founding member NylB_p2_. Rational active-site substitutions produced TmbB variants with increased activity towards nylon-6 film, a 23-fold increase in monomer yield compared with wild-type TmbB. Together, these results indicate that the NylB family has been mischaracterized, not merely understudied.

## Results and Discussion

### Identification of NylB-type Nylonases through Genome Mining

To search for new NylB-type nylonases, the InterProScan webtool was used to assign NylB_p2_ (UniProt ID: P07061) to the “β-lactamase-related” protein family (IPR001466).[20] A SSN of the ~21,400 members of this family (UniRef50) was generated using the Enzyme Function Initiative’s Enzyme Similarity Tool (EFI-EST).[21] SwissProt annotations were then used to evaluate various alignment scores.[22] Ultimately, an alignment value of 55 (corresponding to a clustering cutoff of ~22% sequence identity) was used to generate a putatively isofunctional SSN. The cluster harbouring the three known NylB-type enzymes (NylB_p2_, NylB′_p2_, and NylB_NK87_) contained 1,167 other representative nodes (or ‘repnodes’ representing nearly 11,000 unique UniProt entries) (Figure S1). Other than the three known NylB enzymes, no other nodes contained in this cluster had associated SwissProt descriptions. Next, reported growth temperatures of the host organisms were used to identify potential thermostable homologues. This led to the selection of NylB-type sequences from *Thermomonospora curvata* (TmcB; UniProt ID: D1A6D3), *Thermophagus xiamenensis* (TpxB; A0A1I2F3J1), *Schleiferia thermophila* (SftB; A0A369A6W4), a hydrothermal vent metagenome (HvmB; GeneBank ID: CUS52656.1), and an unclassified *Thermomicrobiales* bacterium (TmbB; TXG83554.1). These five NylB-type enzymes share 21% – 32% sequence identity with NylB_p2_ (Table S1) and bear the conserved Ser-Lys-Tyr catalytic triad (Figure S2).[19, 23] AlphaFold3 models of each homologue aligned closely with the experimentally determined structures of Hyb-24,[24] a chimera of NylB_p2_ and NylB′_p2_ and the only NylB-type enzyme for which structures have been reported (Table S2). Residues at positions equivalent to D181 and N266 of NylB_p2_ differed between candidates (Figure S3), with TmbB predicted to carry a histidine in place of D181.

### Characterization of the Activity and Thermostability of TmbB Using Simple Substrates

Codon-optimized genes specifying the NylB-type homologues with an *N*-terminal His_6_ tag were expressed in *Escherichia coli* BL21(*DE3*) cells. Of the five homologues, SftB yielded no detectable protein, and of the four that were expressed, only TmbB gave a strong overexpression band in the soluble fraction (Figure S4). Following purification by immobilized Ni^2+^ affinity chromatography, TmbB was characterized *via* size exclusion chromatography yielding an apparent molecular weight consistent with a homodimer in solution (Figure S5), as observed for NylB_p2_.[12] The melting temperatures of TmbB and NylB_p2_ were characterized using the SYPRO Orange dye assay, yielding *T*_m_ values of 59.7 ± 0.1 °C for TmbB and 45.7 ± 0.1 °C for NylB_p2_ (Figure S6). The activity of TmbB was then evaluated against *p*-nitrophenyl butyrate (*p*NPB) and *N*-(4-nitrophenyl)hexanamide (*p*NPH) at pH 8.0 and 45 °C. Both substrates were found to be hydrolysed by TmbB, with the specific activity against *p*NPH (0.24 ± 0.02 µmol·min^−1^·mg^−1^) observed to be 658-fold lower than against the ester *p*NPB (158 ± 1 µmol·min^−1^·mg^−1^). Maximal initial rates of hydrolysis of both *p*NPB and *p*NPH were observed at 55 °C and pH 8 (Figure S7).

Next, the resistance of TmbB to thermal inactivation was evaluated by incubating samples of TmbB at various temperatures and testing the activity of aliquots removed at various time points against *p*NPB. TmbB showed no significant loss in activity at 40 °C after 7 days (Figure 1A). At 45 °C, TmbB lost approximately 20 – 30% of the initial activity over one hour, followed by no further loss in activity over the next 7 days (Figure S8A). This sequence of rapid loss of a portion of the initial activity, followed by a prolonged period with no further activity loss, has been observed with some thermostable PETases and a recently characterized thermostable NylA-type nylonase.[25, 26] At 50 °C, an abrupt loss of activity was again observed, accounting for 43 ± 4% of the total, after which the remaining activity declined gradually over the course of the incubation, necessitating a fit to a biphasic exponential (dashed line; Figure 1B) rather than a simple first-order decay (solid line; Figure 1B).

**Figure 1.**
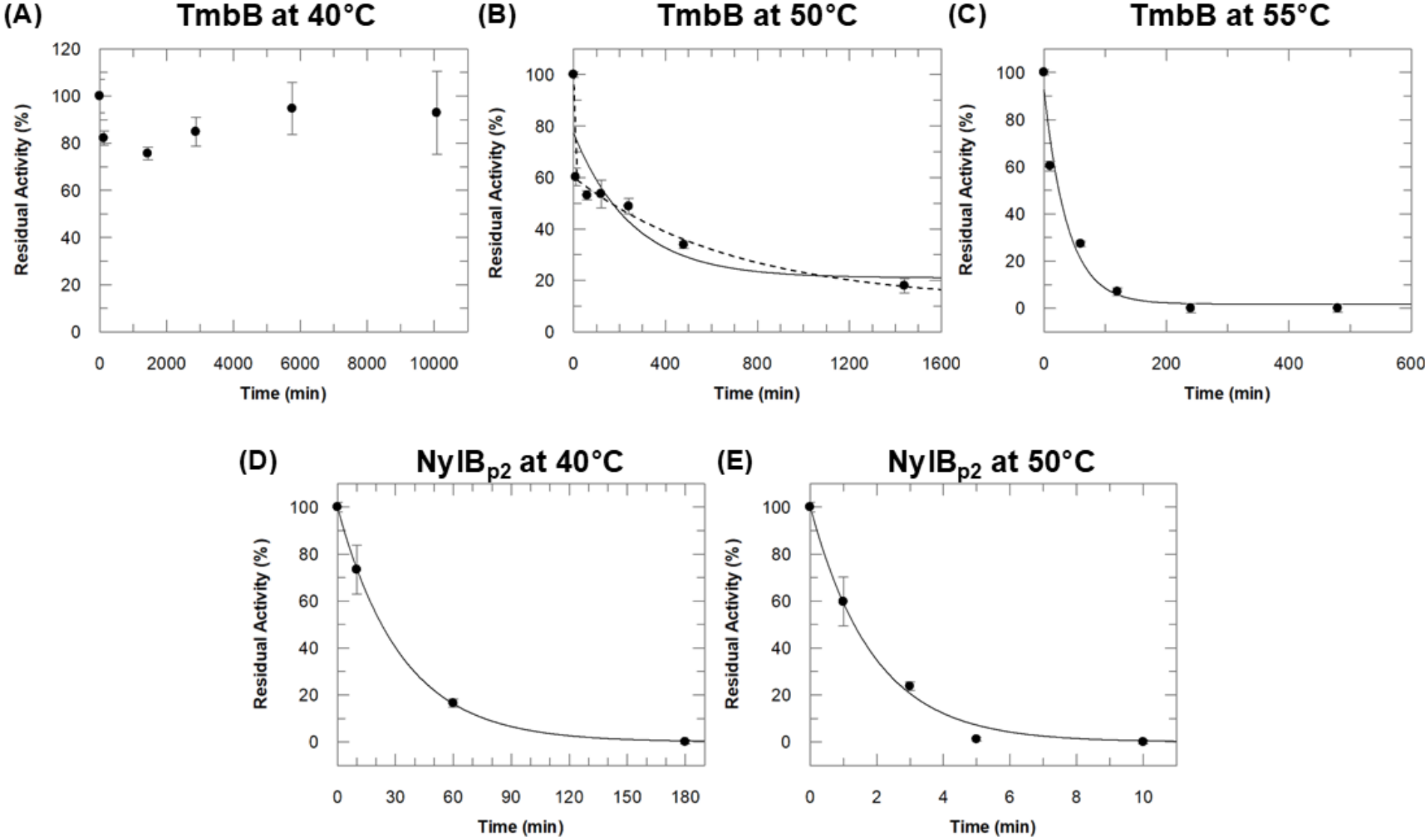
Thermal inactivation of TmbB and NylB_p2_ at various temperatures. Residual activity was assayed against *p*NPB. Solid lines represent fits to a first-order exponential decay, while the dashed line in Panel B represents the fit to a biphasic exponential.

Inactivation of TmbB at 55 °C followed a roughly first-order exponential decay (Figure 1C), with a half-life of *t*_1/2_ (55 °C) 27 ± 9 min (Table 1). At 60 °C, TmbB was rapidly inactivated after 5 minutes of incubation (Figure S8B). In contrast to TmbB, NylB_p2_ was completely inactivated after only 3 hours of incubation at 40 °C, 30 minutes at 45 °C, and 5 minutes at 50 °C (Figure 1D and E, Figure S8C).

**Table 1.** Apparent half-lives of thermal inactivation of TmbB and NylB_p2_ at various temperatures.

| **Incubation temperature (°C)** | **Half-lives of inactivation<br>(*t*<sub>1/2</sub>; minutes)** |  |
|  | **TmbB** | **NylB<sub>p2</sub>** |
|---|---|---|
| 40 | –<sup>[a]</sup> | 22.9 ± 0.3<sup>[c]</sup> |
| 45 | –<sup>[a]</sup> | 2.8 ± 0.3<sup>[c]</sup> |
| 50 | 790 ± 90; 2.7 ± 1.1<sup>[b]</sup> | 1.3 ± 0.1<sup>[c]</sup> |
| 55 | 27 ± 9<sup>[c]</sup> | –<sup>[a]</sup> |
| 60 | 1.1 ± 0.4<sup>[c]</sup> | –<sup>[a]</sup> |

[a] – = not determined. [b] Values and errors derived from fit of data to a biphasic exponential decay. Fits indicated that the fast and slow decays accounted for 43 ± 4% and 57 ± 2% losses in activity. [c] Values and errors derived from fit of data to a first-order exponential decay.

### Activity of TmbB Towards Small Molecule Analogues of Nylon-6 and Nylon-6,6

The substrate specificity of TmbB was first examined with a series of small molecule mimics of nylon-6. A standard reaction condition of 10 µM TmbB, 0.5 mM substrate, 50 °C, pH 8.0, and 4 hours was employed, and the mixture was subsequently analysed by UPLC-MS. TmbB was essentially unreactive towards 6-AHA dimer **1** under these conditions (Table 2), with only marginal conversion observed by using 10-fold enzyme (100 µM) and performing the reaction at 55 °C over 24 hours (Figure S9). This lack of activity by TmbB towards **1** mirrors what was observed with NylB′_p2_, which shares 88% sequence identity with NylB_p2_ yet retains only 0.5% activity against **1**.[27] Interestingly, although trimeric 6-AHA **2** was unreactive under the standard conditions (Table 2), increasing the enzyme concentration 10-fold and performing the reaction at 55 °C over 24 hours enabled 58% conversion (Figure S10). In contrast to these results, Trylon-6 (**3**), a mimic of **2** that lacks charged *N*- and *C*-termini,[11, 28] was completely converted by TmbB over 4 hours with 10 µM enzyme (Table 2). This marked difference in reactivity highlights the utility of **3** as a mimic of the internal regions of nylon-6, where charged termini are absent. Of the two non-equivalent amides within **3**, TmbB preferentially hydrolyses the amide that leads to the release of hexanoate (Scheme S1 and Figure S11). This selectivity is opposite to that of all NylCs evaluated to date, including TvgC.[11, 28] Likewise, compound **4**, a mimic of **1** lacking both *N*- and *C*-termini, was completely hydrolysed over 4 hours (Table 2). Analogues of **1** lacking either *N*- or C-termini (**5** and **6**, respectively) were subjected to equivalent assays. **5** was hydrolysed completely, while **6** was unreactive (Table 2). The cyclic dimer of 6-AHA (**7**) was also unreactive as a substrate. Collectively, these results suggest that TmbB favours longer, linear substrates, with a distinct specificity for those that lack an *N*-terminal amino group.

**Table 2.**
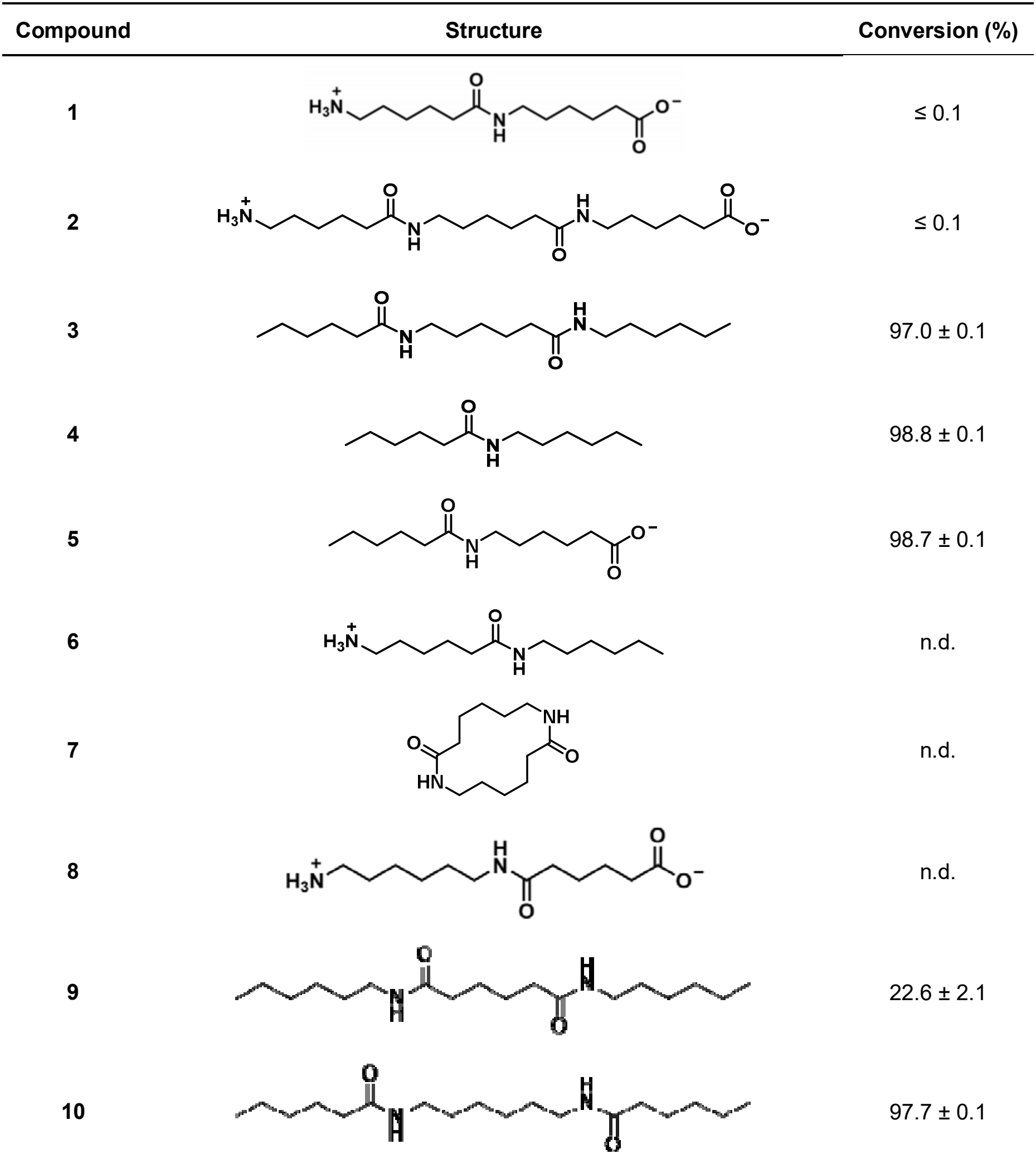
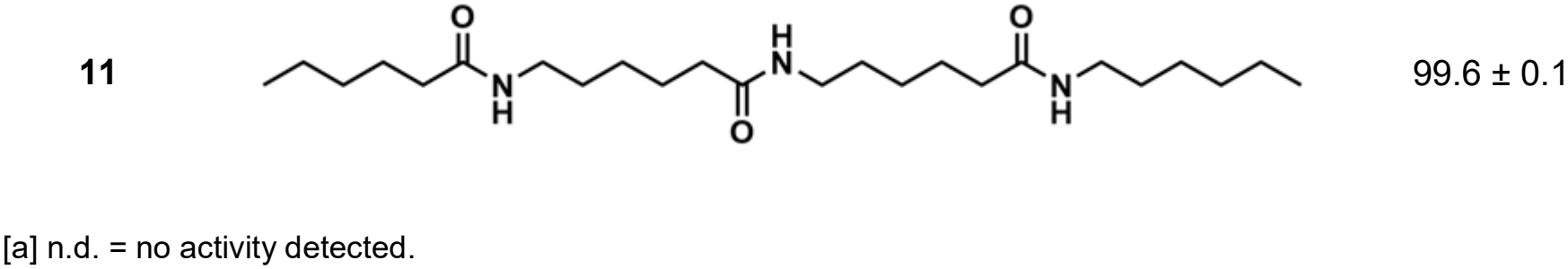
Hydrolysis of nylon-like oligomers by TmbB.^[a]^

| **Compound** | **Structure** | **Conversion (%)** |
|---|---|---|
| **1** |  | ≤ 0.1 |
| **2** |  | ≤ 0.1 |
| **3** |  | 97.0 ± 0.1 |
| **4** |  | 98.8 ± 0.1 |
| **5** |  | 98.7 ± 0.1 |
| **6** |  | n.d. |
| **7** |  | n.d. |
| **8** |  | n.d. |
| **9** |  | 22.6 ± 2.1 |
| **10** |  | 97.7 ± 0.1 |
| **11** |  | 99.6 ± 0.1 |

[a] n.d. = no activity detected.

To further examine the specificity of TmbB towards nylon-6, the tetrameric analogue **11** was evaluated. **11** has the overall structure of ABBC, where A is hexanoate, B is 6-AHA, and C is 1-aminohexane. TmbB completely converted **11** over 4 hours using the standard conditions above (Table 2). The reaction of **11** with TmbB was then monitored by UPLC-MS as a function of time (Figure 2 and Figure S12). Within a few minutes of the reaction of **11**, the compounds ABB, BBC, and AB are each observed as products and continue to increase in lockstep over 30 minutes. A slightly slower rate of BC production is also observed. Although AB and BC could potentially arise from sequential hydrolysis reactions (i.e., ABBC → ABB → AB and ABBC → BBC → BC), two observations argue against this being the primary route. First, the relatively slow reactions of TmbB with substrates **2** and **6** suggest that substrates containing an *N*-terminal amino group are poor substrates, making rapid formation of BC through hydrolysis of BBC less likely. Second, AB appears without the lag that would be expected if it arose from ABB. Therefore, direct cleavage of **11** at the central AB–BC amide bond is the more likely route responsible for the early appearance of AB and BC. BBC retains a free terminal amine yet is still hydrolysed, predominantly at the BB-C bond: BB accumulates steadily between 60 and 240 minutes while BC plateaus (Figure 2). A free amine therefore slows hydrolysis rather than preventing it, and the slowing is weakened with increasing chain length: the dimers **1** and **6** are barely turned over, trimer **2** reaches 58% conversion only under forcing conditions, and BBC is cleaved during the reaction of **11**. Overall, these results indicate that TmbB exhibits distinct amide bond selectivity while retaining the ability to cleave both terminal and internal amide bonds of **11**.

**Figure 2.**
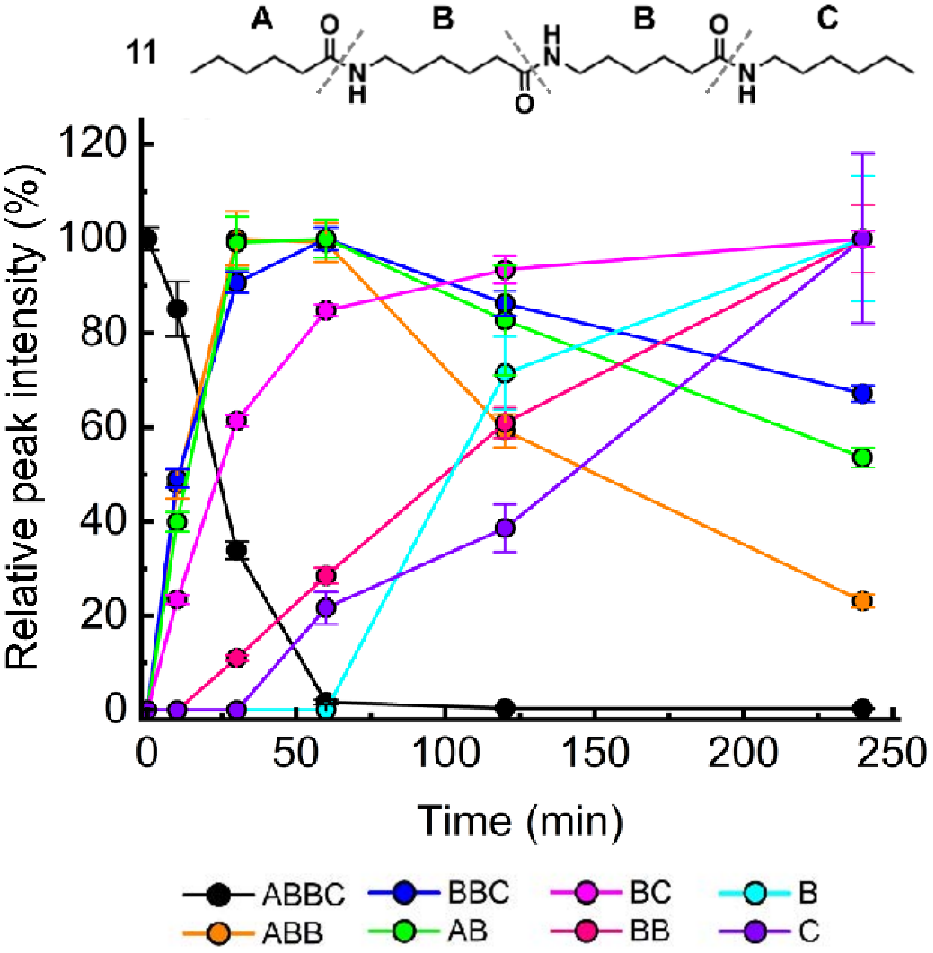
Product distribution over time for the hydrolysis of **11** by TmbB. The monomer composition of **11** is annotated as ABBC as shown in Table 2, where **A** corresponds to hexanoate, **B** to 6-AHA, and C to 1-aminohexane. Each compound is scaled to its own maximum peak intensity.

The specificity of TmbB for oligomeric analogues of nylon-6,6 was evaluated next. No reaction was observed with the nylon-6,6 heterodimer **8** (Table 2), the condensation product of adipic acid and hexamethylenediamine. Two constitutional isomers mimicking a trimeric oligomer were then examined. Analogue **9** is the C-centred condensation product of adipate with two equivalents of 1-aminohexane, whereas the N-centred analogue **10** has a central hexamethylenediamine unit condensed with two equivalents of hexanoate (Table 2). TmbB exhibited a distinct preference for **10**, hydrolysing this substrate completely over 4 hours, whereas only 23% of **9** was converted over the same period (Table 2). This suggests that TmbB discriminates between substrates based on spacing and orientation of sequential amide bonds, with a selectivity opposite to that of NylCs, highlighting the complementary catalytic specificities of the two nylonase families.

### X-ray Crystallographic Analysis of TmbB-S141A with Small Molecule Nylon Mimics

To rationalize this specificity, the structure of the catalytically inactive S141A variant was determined by X-ray crystallography (Table S3). The asymmetric unit contains a single dimer (Figure 3A), consistent with the oligomeric state inferred from size-exclusion chromatography (Figure S5). The monomer adopts the two-domain architecture of the β-lactamase-related family.[29] No structures of NylB_p2_ or NylB′_p2_ have been reported, so TmbB was compared with the structures of unliganded Hyb-24DN (PDB: 1WYC)[27] and Hyb-24ADN bound to **1** (PDB: 2DCF)[30]. Hyb-24DN is a NylB_p2_/ NylB′_p2_ chimera with G181D and H266N substitutions that are required for activity against **1**. Hyb-24ADN additionally carries an S112A substitution of the catalytic nucleophile. The overall fold and the Ser-Lys-Tyr catalytic triad of TmbB superimpose closely on those structures (Table S2). Two prominent structural differences were immediately apparent in the active sites. First, D181 in Hyb-24ADN, which forms a salt bridge with the ammonium terminus of **1**, is replaced by H212 in TmbB-S141A, eliminating an interaction proposed to facilitate productive binding of the nylon-6 dimer. H212, particularly when protonated, likely disfavours substrates with a terminal amino group due to electrostatic repulsion, while favouring substrates lacking a free amine.[27] Second, the mobile loop that caps the Hyb-24ADN active site (residues N167 – V177) adopts a markedly different conformation from that of the corresponding loop in TmbB-S141A (Y196 – I207; Figure 3B). The S141A, K144Q, Y242A, and Y242F variants of TmbB were each inactive against **1, 2, 9**, and **10**, consistent with these residues comprising the catalytic triad of TmbB (Figure S13).

**Figure 3.**
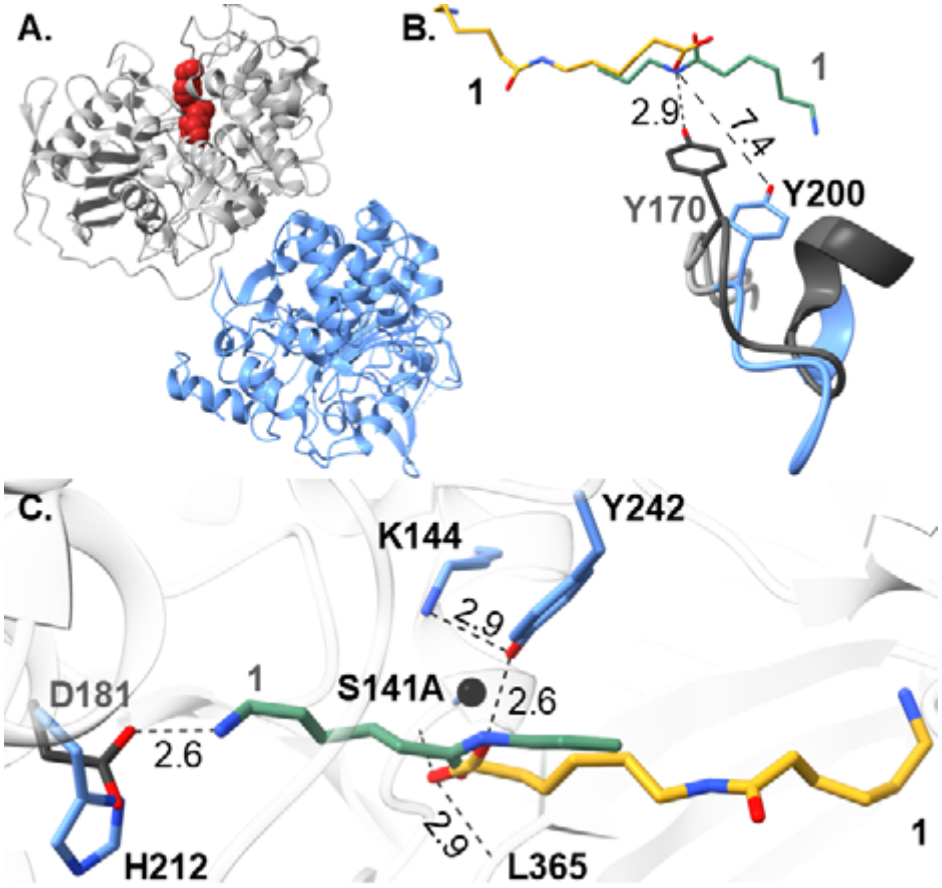
TmbB-S141A bound to nylon-6 dimer **(1)**. Throughout, TmbB-S141A is blue and its bound **1** gold. Hyb-24ADN (PDB: 2DCF) is grey and its bound **1** sage. (A) Apo homodimer (PDB: 38MI), with monomers in grey and blue. Spheres mark the catalytic triad (S141A, K144, Y242) in one monomer’s cleft. (B) Superposed lids (PDBs: 39AR; 2DCF), each bound to **1**. Distances (Å) from conserved lid Tyr to the amide or carboxylate of **1**. In 2DCF, **1** was modelled with 12 of 17 heavy atoms. (C) **1** bound to TmbB-S141A superposed with **1** bound to Hyb-24ADN. The black sphere marks the C_β_ of S141A. Dashes indicate select hydrogen bonds, with distances given in Å.

TmbB-S141A was subsequently co-crystallized with compounds **1, 3, 10**, and **11** (Table S3, Figures 3 – 4, and S14 – S15). Each asymmetric unit contained four copies of the protein, with substrate bound in every chain. In the TmbB-S141A complex with **1**, the substrate is bound in a nonproductive orientation in all four chains. The terminal carboxylate of **1** engages the oxyanion hole formed by the backbone amides of S141A and L365 (H-bond distances of ~2.9 Å each), positioning the scissile amide bond approximately 9 – 11 Å away from the expected position of the S141 nucleophilic side chain (Figure 3C). The active site lid, comprising residues Y196 – I207, undergoes a displacement of approximately 10 Å (as measured at the C_α_ atom of F202) relative to unbound TmbB-S141A. By contrast, in the Hyb-24ADN complex, **1** is bound in a flipped orientation, with the amide carbonyl engaging the oxyanion hole and the position of the C_β_ atom of A112 consistent with nucleophilic attack by the catalytic serine on the *re* face of the amide carbonyl. Binding of **1** to Hyb-24ADN also draws the N167 – V177 lid into the active site, with Y170 H-bonding with the amide of **1** (Figure 3B); the Y170F variant retains only 1.4% of wild-type activity.[23] The distance from the Y200 hydroxyl to the A141 C_β_ is 9.3 Å in the TmbB-S141A complex with **1**, versus 6.0 Å between the equivalent atoms in Hyb-24ADN.

In contrast, **3, 10**, and **11** were each observed bound to TmbB-S141A in productive catalytic orientations, with the C_β_ atom of A141 positioned consistently with nucleophilic attack by S141 on the *re* face of the substrate amide carbonyl. In the complex with **10**, the active-site lid adopts a more enclosed conformation, with the distance between the Y200 hydroxyl and the S141A C_β_ reducing to 6.0 Å. Additionally, Y200 hydrogen bonds to the amide of **10** in all four chains, and the F202 side chain π-stacks with the H212 imidazole (ring centroids 3.7 Å apart, interplanar angle below 4°). The lid accordingly buries 41 – 45 Å^2^ of **10** but only 2 Å^2^ of **1**, compared with 33 Å^2^ for the Hyb-24ADN lid on **1**. The extent of lid closure is not determined solely by substrate length: **3** and **10** are constitutional isomers, yet the lid adopts a more closed conformation only in the complex with **10**, whereas in the complex with **3**, the Y200 hydroxyl remains 9.2 Å from the A141 C_β_ and the lid buries only 21– 30 Å^2^ of **3**.

In the TmbB-S141A complex with **11**, the substrate is bound in all four chains in the same orientation but in two distinct binding registers. In three chains, the central AB-BC amide is positioned adjacent to the A141, with the amide carbonyl oriented for nucleophilic attack on its *re* face and accepting hydrogen bonds from the backbone amides of A141 and L365 (2.8 – 3.2 Å; Figure 4). In the fourth chain, **11** is modelled in two conformations, each with an occupancy of 0.5, that place the A-BBC amide adjacent to A141, shifting the substrate by one 6-AHA unit (Figure S15). In one conformation, the A-BBC amide carbonyl of **11** occupies the oxyanion hole (with H-bonds of 2.8 Å to both backbone amides), whereas in the other conformation, the amide carbonyl rotates approximately 180° away from the oxyanion hole in a non-productive binding mode. TmbB therefore accommodates **11** in more than one binding register, consistent with the apparent action of the enzyme against each of the three amides of **11** (Figure S12).

**Figure 4.**
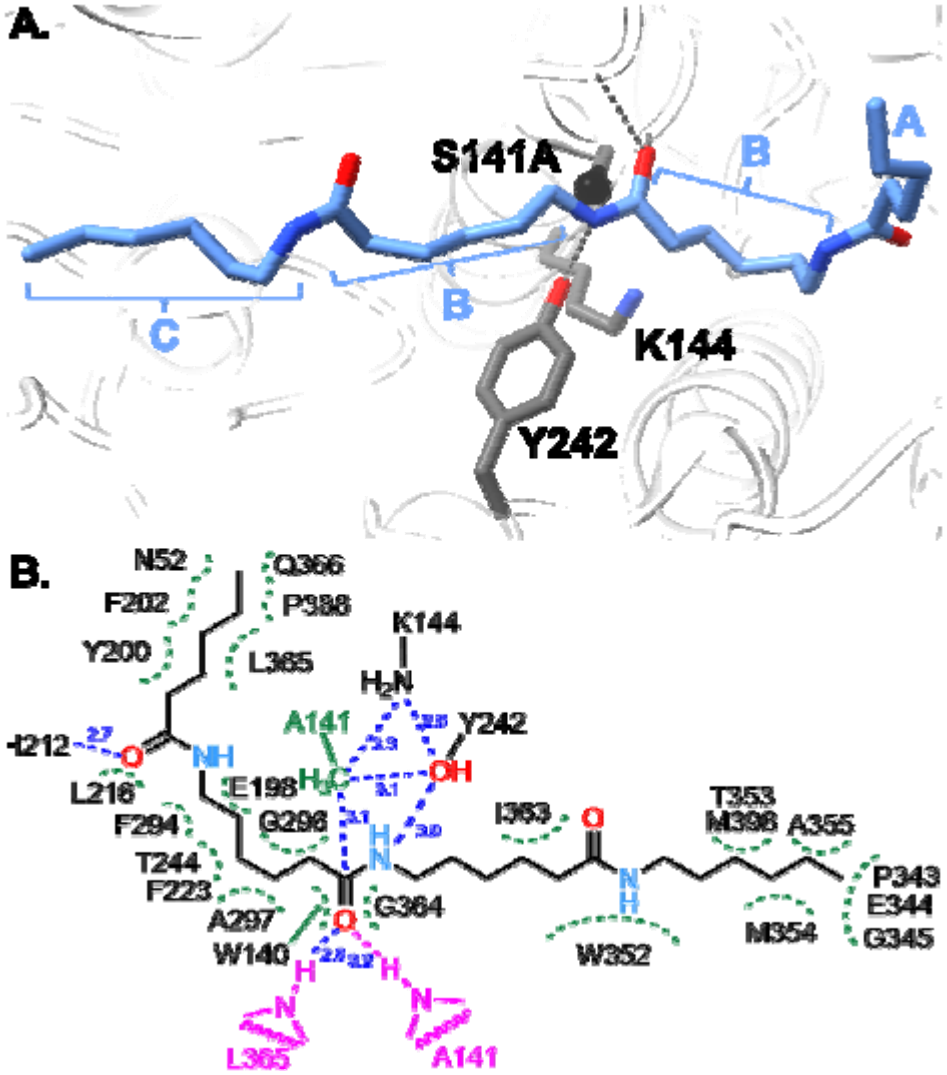
TmbB-S141A complexed with the nylon-6 like oligomer **11**. (A) Compound **11** bound in chain A of the TmbB-S141A complex (PDB 38ZB). The black sphere marks the C_β_ of S141A. The substrate is engaged at the AB-BC amide, with the chain extending away from the catalytic centre in both directions. Dashed lines are hydrogen bonds from the amide carbonyl oxygen to the backbone amides of S141A and L365 (3.2 and 2.8 Å; backbone atoms omitted for clarity), and from the amide nitrogen to the Y242 hydroxyl (3.0 Å), and from the Y242 hydroxyl to K144 (2.6 Å). (B) Contacts of **11** within chain A. Blue dashed lines give interatomic distances in Å. Those involving the −CH_3_ group of S141A describe the geometry of the nucleophile position rather than hydrogen bonds. Contacts within 5.0 Å are shown with green arcs.

Accommodation of the extended substrate in alternative binding registers is facilitated by an open channel at the active site entrance, where TmbB has a short, flexible coil spanning G342 – G346 that approaches the bound substrate at distances of 2.9 – 4.1 Å, the closest contact being the E344 carboxylate accepting a hydrogen bond from an amide N–H of **11** in one of the four chains. The corresponding region of Hyb-24ADN forms an α-helix (D314 to F321), and superimposing the two enzymes places this helix directly across the channel, where the F317 and F321 side chains would clash with the distal end of **11**, coming within 1.0 – 2.7 Å of its atoms. A substrate of this length could therefore not occupy the Hyb-24ADN channel unless F317 and F321 rotated out of the channel, whereas the coil in TmbB leaves the channel open, offering a structural rationale for the observed endohydrolytic activity.

Overall, across the sixteen active sites in this series, the twelve that engage the substrate productively hold the scissile amide carbonyl carbon 3.1 – 3.7 Å from the S141A C_β_, with the amide carbonyl oxygen bound by the oxyanion hole. The two productive binding registers of **11** therefore position amide bonds in essentially the same catalytic geometry, and what differs between them is only which amide that is. The ends of each ligand, by contrast, adopt visibly different conformations among the crystallographically independent protein chains and are stabilized primarily by hydrophobic contacts within the active site. Overall, the substrate-bound structures reveal considerable conformational plasticity within the TmbB active site, providing a molecular explanation for endohydrolytic cleavage of oligomeric substrates.

### Engineering TmbB for Enhanced Activity Towards Nylon-6 Oligomers

Previous mutational studies of Hyb-24 variants led Negoro to propose that D181 and N266 are required for the hydrolytic activity of NylB_p2_ towards **1**.[27] As TmbB harbours histidine and glycine residues at these positions, mutagenesis was used to install aspartate or glutamate at H212 and asparagine at G296 to enhance equivalent dimer hydrolase activity in TmbB. Residues contacting the substrate were identified from docking models of TmbB with **1** and **2**, built before the crystal structures were available, and were subsequently examined in the TmbB-S141A complexes (Figure S16); six were selected for substitution. In the docking model, the carboxylate of **1** sits in a pocket formed by H212, E198, F223 and G296; therefore, E198 and F223 were replaced by glutamine and aspartate to change the electrostatic and hydrogen-bonding character of that pocket. In the X-ray crystal structures, the alkyl chains of **3, 10**, and **11** reach into this pocket, whereas those of **1** do not; it binds non-productively with F223 and H212, more than 9 Å away. N52 lies 10.7 Å from the S141A C_β_, too far to contact the scissile amide, but where the distal end of a longer substrate would lie, and was replaced by arginine. L365 and G394 contact the poorly constrained alkyl chain of the bound substrates, while G391 lies 18 Å from the S141A C_β_, beyond every ligand in this series and able to contact only longer substrates. L365 was replaced by phenylalanine and the two glycine residues by tryptophan, increasing hydrophobic contacts and reducing the space available within the binding cleft. The variants were then assessed for thermostability, with most giving similar *T*_m_ values as wild-type TmbB (59.7 °C). In contrast, the H212E, H212D, and F223D variants showed reduced stability, with *T*_m_ values of 48 – 52 °C (Table S4; Figure S17). Variant activities were therefore measured at 40 °C. At this temperature, wild-type TmbB hydrolysed **2** to form **1** and 6-AHA. This hydrolytic activity was negligible over 4 hours at 50 °C (Table 2), consistent with the enzyme retaining activity longer at the lower temperature (Figure 1). Conversion of **2** exceeded that of **1**, opposite to the selectivity reported for NylB_p2_.[27]

TmbB variants were first assayed in parallel with dimer **1** and trimer **2** using thin-layer chromatography to rapidly resolve the dansylated hydrolysis products. This initial assay identified variants H212E and F223D as the most active towards **1** and **2** (Figures S18 and S19). The reactions were then quantified by UPLC-MS (Figure 5). Relative to wild type, TmbB variants H212E, F223D and G391W increased 6-AHA release from **2** by 3.1-, 1.8-, and 1.6-fold and **1** release by 3.8-, 2.0-, and 1.5-fold, respectively. Similarly, H212E, F223D and G391W increased 6-AHA release from **1** by 4.2-, 2.4-, and 1.7-fold, respectively. H212D increased 6-AHA release from **1** by 1.6-fold but reduced both products from **2** to 0.7-fold of wild type. E198Q and G296N were inactive towards both **1** and **2**, whereas N52R, L365F, and G394W lost activity towards **1** while retaining partial activity towards **2** (Figure 5). The observed gains in activity with the H212E and F223D variants against **1** and **2** are consistent with these substitutions introducing favourable interactions with the terminal amine of nylon-6 oligomers. In contrast, TmbB-G296N showed no activity against **1**, indicating that the determinants of dimer hydrolysis identified in NylB_p2_ and the Hyb-24 series do not transfer directly to TmbB.

**Figure 5.**
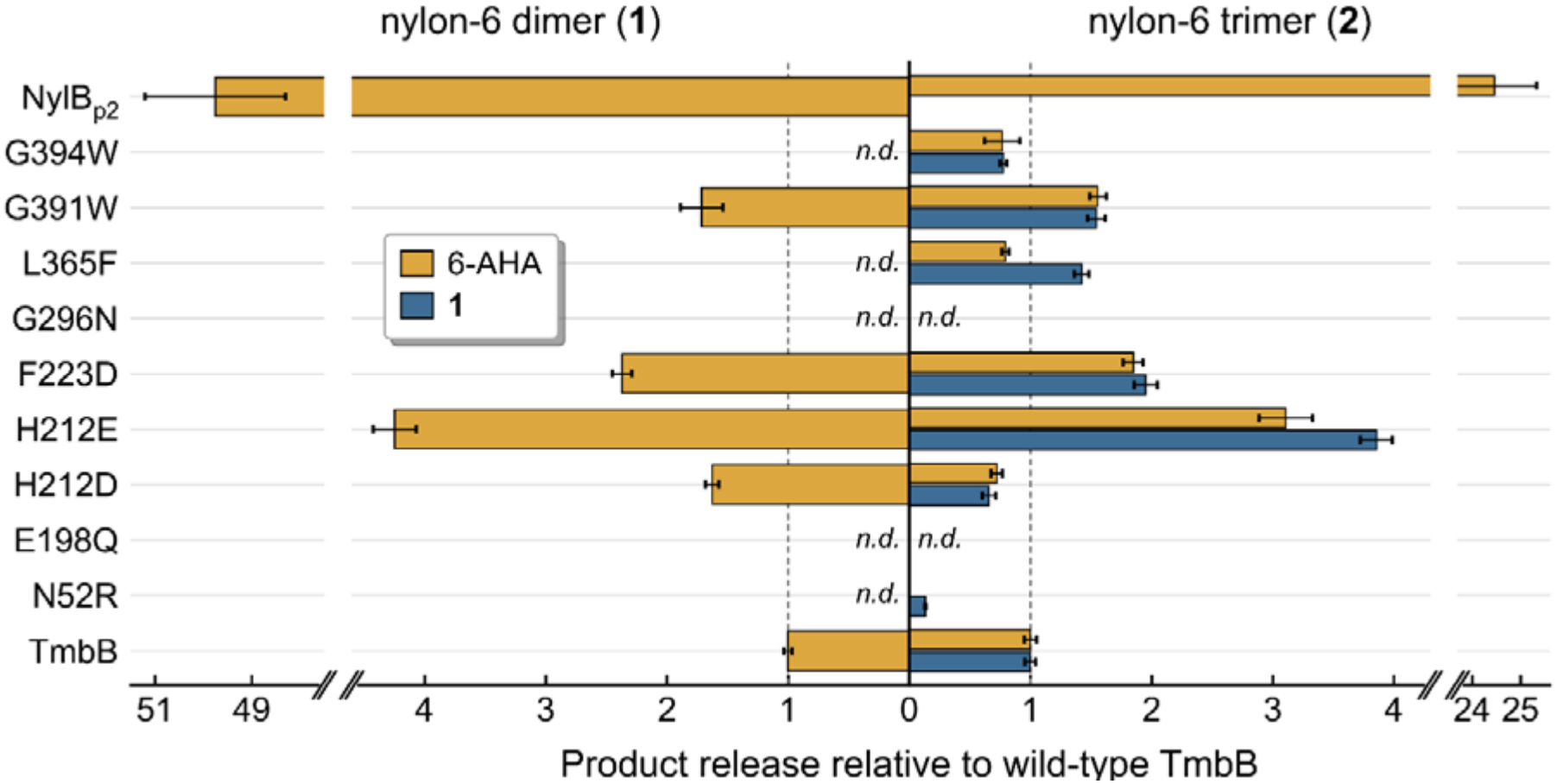
Hydrolysis products generated from nylon-6 dimer **(1)** and trimer **(2)** by NylB_p2_, TmbB, and TmbB variants. The left panel shows the 6-AHA monomer released from **1**. The right panel shows 6-AHA and **1** released from **2**. Each product is expressed relative to wild-type TmbB for that same degradant, so the two bars within a row are independent ratios and are not additive. Bars and error bars are the mean ± SD of three independent reactions. n.d.: no product detected.

The TmbB variants were next tested against the constitutional isomers **9** and **10**, which differ in the arrangement of their amide bonds, and also lack the terminal amine and carboxylate groups (Figure 6). E198Q and G296N variants were inactive against both isomers, whereas L365F, G391W and G394W increased product formation from both relative to wild type. In contrast, H212D was less active towards **9** relative to wild type, and, with **10**, accumulated the singly cleaved product **13** without releasing hexamethylenediamine (Scheme S2B). In contrast, variants H212E and F223D displayed activities close to wild type. The substitutions therefore act on residues important for activity against the nylon-6,6 mimics as well as the nylon-6 oligomers, rather than on anything specific to nylon-6. The exception is N52R, which lost most of its activity toward **9** while retaining activity toward **10**. These two isomers differ precisely in where their amides sit along the chain, so N52R may influence which amide is presented for attack rather than directly affecting catalysis. In contrast, NylB_p2_ was inactive towards **9** and produced slightly more degradant than TmbB with **10**.

**Figure 6.**
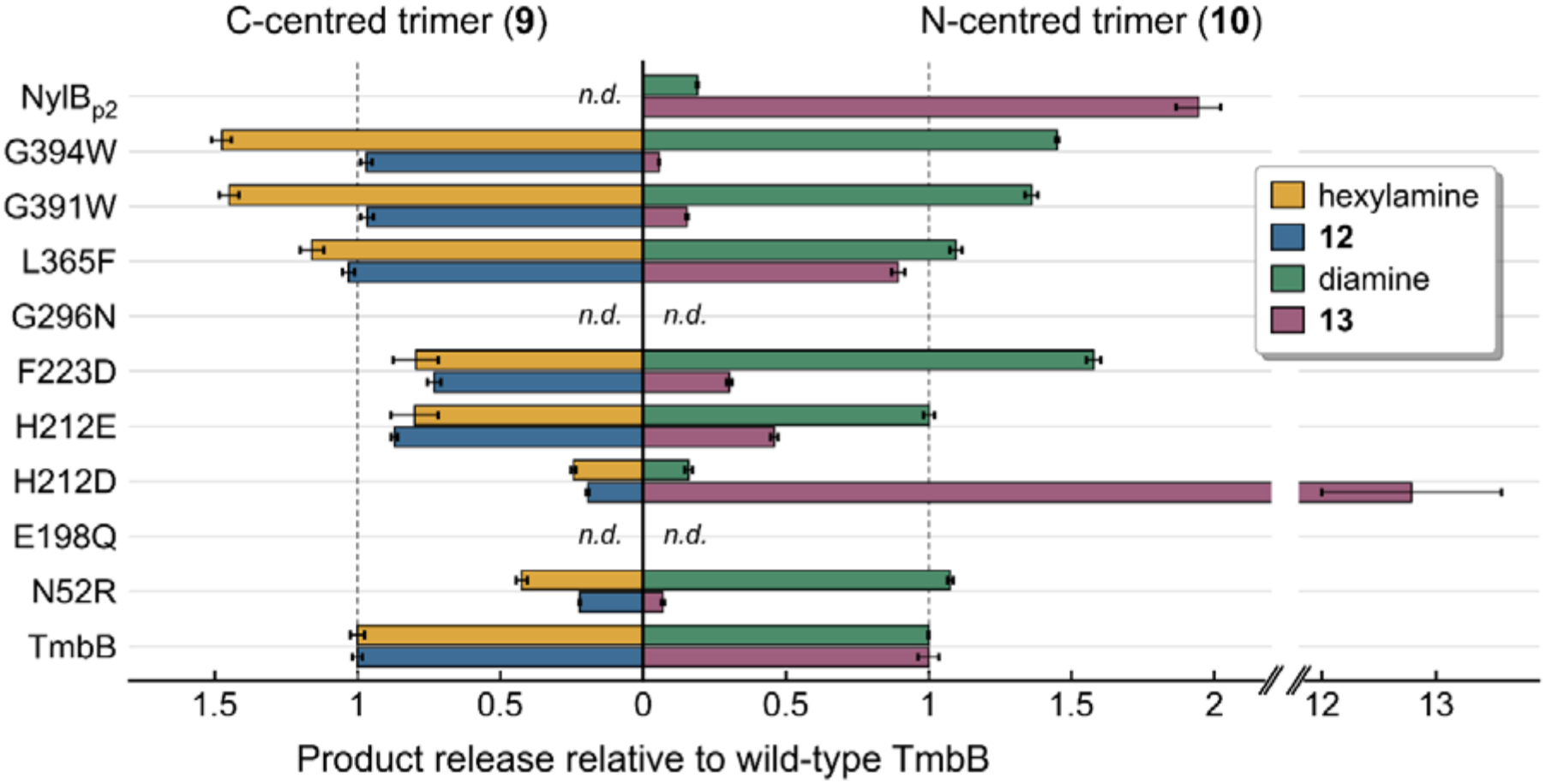
Products released from the two nylon-6,6 trimer analogues by NylB_p2_, TmbB, and TmbB variants. In **9**, hexylamine is a terminal unit and is released by cleavage of either amide, while 6-(hexylamino)-6-oxohexanoate (**12**; Scheme S2A) is the singly cleaved product. In **10**, hexamethylenediamine is the central unit and is released only when both amides are cleaved, while *N*-(6-aminohexyl) hexanamide (**13**; Scheme S2B) is the singly cleaved product. Bars are ratios to wild-type TmbB for that same product and are not additive; mean ± SD, n = 3; n.d.: no product detected.

### Activity of TmbB and Variants towards Nylon-6 and Nylon-6,6

We next investigated the activity of TmbB and variants towards polymeric nylon-6. Incubation of TmbB with nylon-6 films (100 µM enzyme (15.6 wt%), 45 °C, pH 8) resulted in the time-dependent production of the monomer 6-AHA, dimer **1**, and trimer **2**, as detected by UPLC-MS (Figure 7A). TmbB produced 8 ± 1 µM of the monomer 6-AHA and 26 ± 3 µM of dimer **1** over 7 days (Figure S20). In contrast, NylB_p2_ was inactive against nylon-6 film. However, NylB_p2_ is completely inactivated within 30 minutes at the temperature (45 °C) of this assay (Figure 1D and E), which alone could account for the difference. Interestingly, TmbB generated an apparent burst of trimer **2** over the first day of the reaction, with decreasing amounts observed at later time points. This was unexpected, given the poor activity of TmbB against **2** (Table 2). However, the prolonged incubation and high concentration of TmbB might allow for slow hydrolysis of **2** over the course of the assay (Figure S20). Because **1** and **2** are turned over slowly, the fragments released from the polymer survive the reaction, whereas NylB′-SCY, an engineered variant of NylB′_p2_ (R187S/F264C/D370Y), converts **1** and **2** to 6-AHA within 30 minutes, so only the monomer is detected.[19] Both **1** and **2** are poor substrates for TmbB (Table 2), and **1** accumulates to 26 µM against 8 ± 1 µM of 6-AHA, so these fragments are released directly from the polymer rather than appearing *only* as transient intermediates. Cleavage at a fixed distance from a chain terminus would release a single-length degradant, so the polymer must be cleaved at more than one position relative to the chain end.

**Figure 7.**
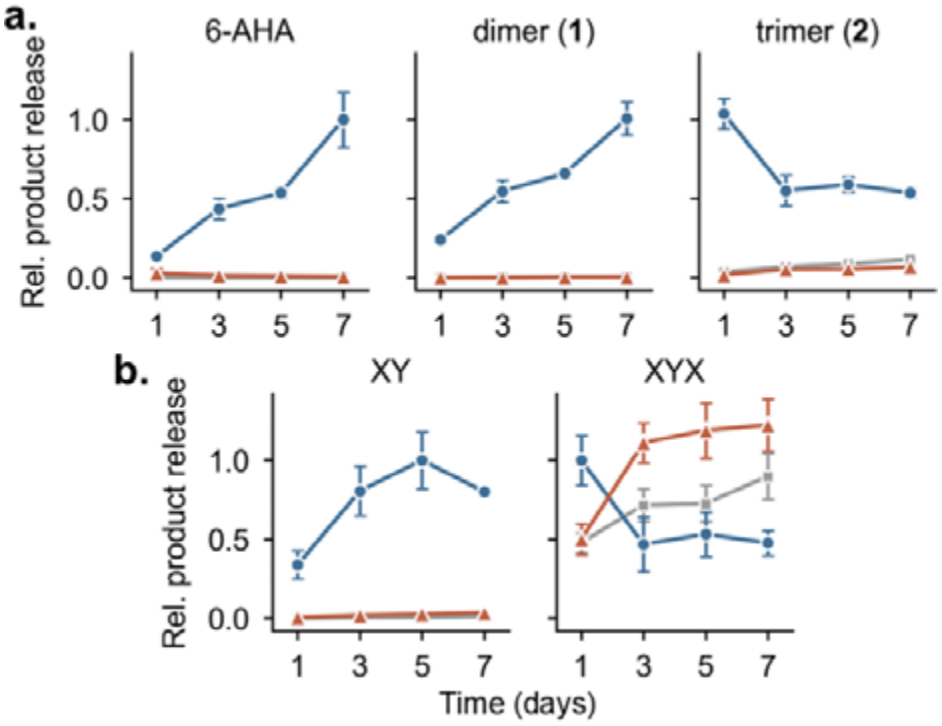
Hydrolysis of nylon-6 and nylon-6,6 films by TmbB 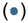 and NylB_p2_ 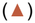, alongside buffer-only controls 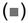. (A) Release of 6-AHA, dimer (**1**) and trimer (**2**) from nylon-6 films. (B) Release of XY and XYX from nylon-6,6 films, where X and Y denote adipate and hexamethylenediamine units. Each value is set relative to the maximum quantity released by TmbB treatment, so panels are not comparable with one another. Data are the mean ± SD of three independent experiments.

TmbB was also evaluated against nylon-6,6 films. Negative controls lacking enzyme showed that, despite extensive washing, the film leached nylon-6,6 oligomers into solution throughout the assay. Oligomers XYX, XYXY, and YXY all accumulate over seven days (where X = adipic acid and Y = hexamethylenediamine; Figure S21). In the presence of TmbB, each of these instead remained below the no-enzyme control, with XYXY suppressed 8- to 24-fold, XYX falling below the control from day three onward, and YXY undetectable at every time point, while XY accumulated to 68- to 173-fold above the control (Figure 7B, Figure S21). NylB_p2_ showed the opposite pattern, leaving XYX, XYXY and YXY above the control throughout and releasing only 3- to 4-fold more XY (**8**) than the control. The same pattern holds for the small-molecule mimics, where TmbB is active against **9** and **10** but not against XY (**8**), which therefore accumulates (Table 2). Consistent with this, free Y was not detected in any film reaction. Because the film releases oligomers continuously, however, this experiment does not distinguish cleavage of the film from cleavage of oligomer already released from it; separating the two would require incubating TmbB with film leachate alone. What the film does provide is a series of authentic nylon-6,6 oligomers that were not available synthetically and TmbB hydrolyses every one of them, whereas NylB_p2_ leaves all three above the no-enzyme control at the reaction temperature of 45 °C. Depolymerization extents remain low for all nylonases reported to date, a limitation attributed to the accessibility of the solid substrate rather than to enzyme deactivation or product inhibition.[9, 18]

The TmbB variants were next evaluated against nylon-6 film. A lower reaction temperature of 40 °C (versus 45°C) was utilized because several variants have reduced *T*_m_ values (Table S4). After 24 hours, the active variants released the same products as wild-type TmbB, dominated by 6-AHA monomer and **1** with smaller amounts of **2** (Figure 8). G394W, L365F and H212D were essentially inactive. G391W was the most effective single substitution, increasing 6-AHA release ~12-fold and giving the highest levels of **1** (~8.5-fold) and **2** (~9-fold), while F223D produced more modest gains (~3-fold 6-AHA and **1**, ~7.5-fold **2**) and H212E produced ~2-fold more **2** without increasing **1**. Combining the G391W and H212E substitutions increased the production of 6-AHA by ~23-fold over wild type, the largest improvement observed, along with a ~6-fold increase in **1**. The G391W substitution affords a far greater increase in activity towards nylon-6 film than against the oligomers 1 and 2, where it afforded only 1.5- to 1.6-fold increases. This is likely because the position of G391W is observed far beyond the reach of the oligomeric substrates, as observed in the TmbB-S141A complexes, and possibly affords additional interactions with longer polymeric chains.

**Figure 8.**
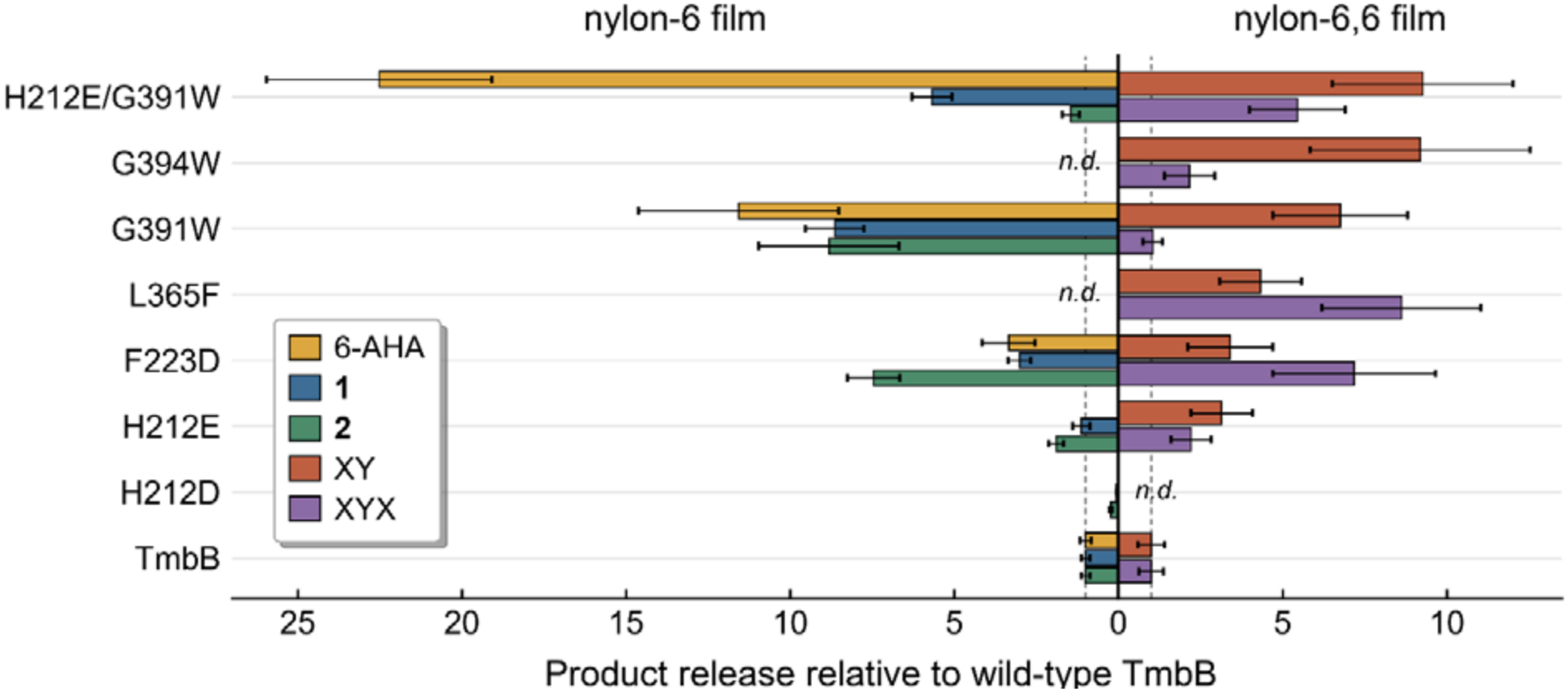
Hydrolysis of nylon-6 and nylon-6,6 films by TmbB variants. Nylon-6 and nylon-6,6 were treated with TmbB variants for 24 h. The left panel shows the 6-AHA monomer, dimer **1** and trimer **2** released from nylon-6. The right panel shows XY and XYX released from nylon-6,6, where X and Y denote adipic acid and hexamethylenediamine, respectively. Bars are ratios to wild-type TmbB for that same product and are not additive; mean ± SD, n = 3; n.d.: no product detected.

The TmbB variants were then evaluated against nylon-6,6 films. After 24 hours, all variants produced the oligomer XY (**8**) as the dominant product, together with smaller amounts of XYX (Figure 8). The TmbB variants increased XY production by 3.5- to 9-fold relative to wild type, with H212E/G391W again the most active (~9-fold XY, ~3-fold XYX) and G391W and G394W nearly as active. The catalytic improvements therefore carry across both film assays, with one informative exception. The TmbB-L365F variant was inactive towards nylon-6 film, but against nylon-6,6 it produced the highest XYX levels with comparatively little XY (**8**). L365 contacts the bound substrates directly, with its side chain packing against the ligands at 3.2 – 3.4 Å, so the bulkier L365F substitution remodels the active site precisely where small oligomers bind. Therefore, the L365F mutation may have generated a new specificity rather than simply reduced activity.

## Conclusion

TmbB represents a new thermostable NylB-type nylonase that expands the scope of substrate reactivity in the NylB family. Although NylB enzymes are annotated as 6-AHA dimer (**1**) hydrolases, TmbB is essentially unreactive towards **1**. Instead, TmbB is proficient in hydrolysing nylon-like oligomers that lack free amine and carboxylate termini. Additionally, unlike the exo-hydrolytic activity observed for the archetypal NylB enzyme NylB_p2_, TmbB can cleave both internal and terminal amides and thus represents the first example of an endo-acting hydrolase in the NylB family. X-ray crystal structures of TmbB bound to substrate analogues reveal active-site determinants of this specificity, with H212 disfavouring oligomeric substrates with terminal amino groups.

TmbB also shows notable activity toward nylon-6 film, producing oligomeric products rather than monomers, and hydrolyses the oligomers that leach from nylon-6,6 films. Rationally selected active-site substitutions yielded TmbB variants with enhanced nylonase activity toward nylon-6 film and nylon-6,6 oligomer leachate. Crucially for potential industrial applications, TmbB is far more thermostable than NylB_p2_. These results suggest that the NylB family is an underexplored source of potentially useful biocatalysts for nylon biorecycling.

## Supporting Information

The authors have cited additional references within the Supporting Information.[31–45]

## Acknowledgements

The authors are grateful for the assistance of the Canadian Light Source. ZH acknowledges the support from the CLSI Travel Support Program, and AMMR is grateful for financial support through a Canada Graduate Scholarship-Doctoral from the Natural Sciences and Engineering Research Council of Canada (NSERC). This research was supported by the “Optimizing a microbial platform to break down and valorize waste plastic” project funded by the Government of Canada through Genome Canada and Ontario Genomics (OGI-207) and the Government of Ontario through an Ontario Research Fund (ORF)-Large Scale Applied Research Project (LSARP) grant (#18414) to GCD, DLZ, and GWH. JWK (RGPIN-2025-06384), JSA (RGPIN-2025-05002), DLZ (RGPIN-2025-04520), and GWH (RGPIN-2020-04455) gratefully acknowledge NSERC for additional financial support through the Discovery Grant program.

