## Supplemental Information for "Inverted substrate specificity in a thermostable NylB-type nylonase: structural basis and engineering for nylon-6 degradation"

^1^Department of Chemistry, Queen’s University, Kingston, ON K7L 3N6, Canada; ^2^Department of Biology, Queen’s University, Kingston, ON K7L 3N6, Canada; ^3^Department of Biomedical & Molecular Sciences, Queen’s University, Kingston, ON K7L3N6, Canada; ^4^Department of Chemistry and Biomolecular Sciences, University of Ottawa, Ottawa, ON K1N 6N5, Canada; ^5^Department of Chemical Engineering, Queen’s University, Kingston, ON K7L 3N6, Canada.

[**Figure S12.** A stacked series of chromatograms obtained after incubating 10 µM TmbB against 500 µM **11** for 0, 10, 30, 60, 120 and 240 min at pH 8.0 (100 mM Tris) at 50 °C. All traces share one intensity scale, given by the scale bar, so a peak may be compared directly between time points. The x-axis is broken between 4.2 and 7.0 min, a window in which no trace carries a peak. The ABBC peak exceeds the intensity range at 0 and 10 min, as indicated by breaks across these traces, and the numerical peak height observed for each. Products are labelled using the nomenclature in Figure 2. ABB and AB co-elute at 8.6 min.	41](#_Toc248685087)

**Materials & Methods**

**General remarks.** Compounds **1**, **2**, **7**, **8**, and all reagents and solvents were purchased from commercial sources and used without further purification. Compounds **3**, **5**, **6**, **9**, and **10** were synthesized and purified according to published protocols.^28^ ^1^H and ^13^C NMR spectra were recorded on a Bruker AVANCE 300 MHz or a Bruker AVANCE NEO 400 MHz spectrometer, and chemical shifts were reported in ppm, referenced to the deuterated solvent peak. Mass spectra were obtained with a quadrupole time-of-flight (QTOF) analyser and electrospray ionization (ESI). Thin-layer chromatography (TLC) was performed using aluminium-backed silica plates and visualized as specified.

**Bioinformatic Analysis.** The archetypal NylB from *Paenarthrobacter ureafaciens* (UniProt accession ID: P07061) was analysed using the InterProScan webtool and assigned to the “Beta-lactamase-related” protein family (IPR001466), which contains ~ 150,000 entries that cluster into ~ 21,400 UniRef50 representatives. The Enzyme Function Initiative’s Enzyme Similarity Tool (EFI-EST) was then used to carry out an all-by-all BLAST for all members of this family contained within the UniRef50 database. Cytoscape 3.10.1 was used to analyse the results,^31^ with an alignment score of 55 (corresponding to a clustering cutoff of ~22% sequence ID) resulting in an SSN wherein putatively isofunctional clustering was observed (as evaluated by available SwissProt descriptions). When the RepNode 50 network was analysed, the cluster harboring the known NylB-type enzymes contained 1,167 other nodes (representing nearly 11,000 unique UniProt entries), and no other nodes contained therein had associated SwissProt descriptions. Reported growth temperatures of host organisms were then used to prioritize candidate genes, with sequences from *Thermomonospora curvata* (TmcB; UniProt ID: D1A6D3), *Thermophagus xiamenensis* (TpxB; A0A1I2F3J1), *Schleiferia thermophila* (SftB; A0A369A6W4), and an unclassified *Thermomicrobiales* bacterium (TmbB; GeneBank ID: TXG83554.1) being selected. These genes, in addition to a hydrothermal vent metagenome-associated sequence (HvmB; CUS52656.1), were selected for further *in silico* analysis. These sequences were aligned with the archetypal NylB from *P. ureafaciens* (NylB_p2_; P07061) using the Clustal Omega webtool,^32^ and the conservation of key catalytic residues in NylB_p2_ within the other genes was evaluated. Structural similarities were evaluated by aligning the AlphaFold3-predicted structure of each putative nylonase to the experimentally derived structure of the Hyb-24 NylB′/NylB chimera (PDB ID: 1WYC) (Table S2 and Figure S3). The selected genes were synthesized and cloned into separate pET-28a (+) plasmids to permit the overexpression of the corresponding *N*-terminally His_6_-tagged proteins by BIO BASIC inc., Markham, ON, CA (Figure S22).

**Mutagenesis for TmbB.** pET28-TmbB variants were generated by site-directed mutagenesis using primers synthesized by Sigma Aldrich (Oakville, ON, Canada) and Eurofins Genomics (Louisville, KY, US) (Table S5). Mutagenesis reactions (50 µL) contained 2.5-20 ng template DNA, 0.5 µM each of the forward and reverse primers, 200 µM dNTPs, and 1 U Phusion^TM^ DNA polymerase in 1x Phusion^TM^ HF buffer (New England Biolabs Ltd., Whitby, ON, Canada). After that, mutant plasmids were amplified under 98 °C for 2 min, followed by 18 cycles of 98 °C for 10 s, a temperature gradient (*T*_m_ ± 5 °C) for 20 s, 72 °C for 6 min, and a final extension step was performed at 72 °C for 10 min, followed by a 4 °C hold (Method 1) or 98 °C for 3 min, followed by 18 cycles of 98 °C for 30 s, 60-65 °C for 30 s, and 72 °C for 6 min, followed by a 4 °C hold (Method 2).

The resulting DNA products were analysed by 0.8% or 1% agarose gel electrophoresis, treated with kinase, ligase, and DpnI (KLD) enzyme mix (New England Biolabs Ltd., Whitby, ON, Canada) or with only DpnI (New England Biolabs Ltd., Whitby, ON, Canada) at 37 °C for 2 h, and subsequently transformed into the corresponding cell lines for further experiments. Mutations were confirmed by sequencing.

**Heterologous overexpression and purification procedures.** *Escherichia coli* BL21 (*DE3*) cells were transformed with pET28 constructs encoding NylB or TmbB variants for recombinant protein overexpression. Single colonies were used to inoculate 3-10 mL of Lysogeny Broth (LB) medium supplemented with 50 µg/mL kanamycin and cultured overnight at 37 °C with shaking at 180 rpm. The following day, starter cultures were diluted 1:100 into 50-100 mL of LB medium supplemented with 50 µg/mL kanamycin and grown at 37 °C to an optical density at 600 nm (OD_600_) of 0.6-0.8. Protein expression was induced with 0.1-0.5 mM isopropyl β-D-1-thiogalactopyranoside (IPTG), followed by incubation either at 20 °C for 24 h or 37 °C for 3 h.

Cells overexpressing wild-type TmbB or TmbB variants were harvested by centrifugation at 4000 × *g* for 10 min at 4 °C and resuspended in binding buffer containing 50 mM Tris-HCl (pH 7.6), 20 mM imidazole, 300 mM NaCl, and 10% (v/v) glycerol. Cells were lysed with a Qsonica Q500 Sonicator at 30% amplitude, with cycles of 3-10 s on and 3-10 s off over 2.5-5 min, and then centrifuged at 16,000 x g for 30-60 min at 4 °C. The clarified supernatant was loaded onto either Ni–NTA affinity resin (Ni Sepharose^TM^ HP) or an Ni-NTA affinity prepacked column (1mL, HisTrap^TM^ HP) (Cytiva, Vancouver, BC, Canada) pre-equilibrated with five resin or column volumes of binding buffer. The resin or column was subsequently washed with 10 resin or column volumes of wash buffer containing 50 mM Tris-HCl (pH 7.6), 20-40 mM imidazole and 300 mM NaCl. Bound protein was eluted in 1 mL fractions using elution buffer containing 50 mM Tris-HCl pH 7.6 containing 500 mM imidazole and 300 mM NaCl.

Elution fractions containing TmbB were pooled and buffer-exchanged into either 20 mM sodium phosphate (pH 7.5) or 50 mM Tris-HCl (pH 7.6) containing 300 mM NaCl and 10% (v/v) glycerol prior to subsequent experiments.

***N*-(*p*-nitrophenyl)hexanamide synthesis.** *N*-(4-nitrophenyl)hexanamide was synthesized using published protocols.^11^ Briefly, *p*-nitroaniline (1.75 g, 12 mmol) was condensed with hexanoyl chloride (1.71 mL, 12 mmol) in acetone. The mixture was then diluted, made basic with sodium bicarbonate, and placed on ice to precipitate the crude product. The crude product was recrystallized twice from methanol, and dried under vacuum to yield the purified amide (1.30 g, 43.4% yield). ^1^H and ^13^C NMR spectra were in agreement with previously reported values. ¹H NMR (300 MHz, CDCl₃): δ 8.53 (br s, 1H), 8.15 (d, *J* = 9.2 Hz, 2H), 7.74 (d, *J* = 9.2 Hz, 2H), 2.40 (t, *J* = 7.6 Hz, 2H), 1.71 (quint, *J* = 7.4 Hz, 2H), 1.35–1.30 (m, 4H), 0.87 (t, *J* = 6.9 Hz, 3H) ppm. ¹³C NMR (75 MHz, CDCl₃) δ: 172.8, 144.5, 143.2, 125.1, 119.2, 37.8, 31.5, 25.2, 22.5, 14.0 ppm.

**General procedure for amide coupling reactions.** Unless otherwise noted, the carboxylic acid (1.1 equiv.), HBTU (1.6 equiv.), and DIPEA (3 equiv.) were stirred in DCM (0.16 M with respect to the limiting reagent) for 30 minutes at room temperature. Following addition of the amine (1 equiv.), reaction progress was monitored by TLC (10% MeOH, 45% DCM, 45% hexanes) and ninhydrin staining. When the reaction was complete, the mixture was evaporated *in vacuo*, and the residue was purified as specified.

**General procedure for Boc deprotection.** To a solution of Boc-protected amine in DCM (0.2 M) was added an equal volume of HCl (4 M in dioxane). The reaction was monitored by TLC (10% MeOH, 45% DCM, 45% hexanes) and visualized with ninhydrin stain. Upon completion, the mixture was evaporated *in vacuo*, and the residue was purified as specified.

**Example coupling. Synthesis of 4.** A solution of hexanoic acid (68 μL, 0.543 mmol), HBTU (300 mg, 0.790 mmol), and DIPEA (172 μL, 0.988 mmol) in DCM (3 mL) was stirred at room temperature for 30 minutes (Scheme S3). Subsequently, hexylamine (65 μL, 0.494 mmol) was added. Reaction progress was monitored by TLC (10% MeOH, 45% DCM, 45% hexanes), with plates being visualized with ninhydrin staining. The reaction was complete after 4 hours, whereupon the solvent was removed *in vacuo* and the remaining residue was redissolved in ethyl acetate. The organic phase was washed sequentially with 10% acetic acid (2 × 10 mL), brine (10 mL), saturated sodium bicarbonate (3 × 10 mL), and brine (10 mL). The organic phase was then dried over MgSO_4_ and evaporated *in vacuo* to give a colourless oil (82 mg, 84% yield). The ^1^H NMR of the resulting material was consistent with previous literature (Figure S23).^33^ ^1^H NMR (400 MHz, CDCl_3_) δ 5.52 (br. s, 1H), 3.22 (m, 2H), 2.14 (t, *J* = 7.6 Hz, 2H), 1.61 (qu, *J* = 7.5 Hz, 2H), 1.47 (m, 2H), 1.29 (m, 10H), 0.87 (m, 6H).

**Synthesis of Boc-AHA.** Amine protection of 6-AHA was carried out according to published protocols.^34^

**Synthesis of Boc-6.** Amide coupling was performed as described using **Boc-AHA** and *n*-hexylamine.^34^

**Synthesis of 6.** Quantitative removal of the Boc protecting group was achieved using the described protocol.^28^ Spectral data was in good agreement with previously reported values. ^1^H NMR (400 MHz, DMSO-d_6_) δ 7.83 (m, 4H), 2.99 (q, J = 6.5 Hz, 2H), 2.73 (s, 2H), 2.04 (t, J = 7.4 Hz, 2H), 1.49 (m, 4H), 1.35 (m, 2H), 1.22 (m, 8H), 0.84 (t, J = 6.8 Hz, 3H). ^13^C NMR (101 MHz, DMSO) δ 172.2, 38.9, 38.6, 35.3, 31.1, 29.2, 26.9, 26.2, 25.6, 25.0, 22.2, 14.1. HRMS (ESI) calc’d for C_12_H_27_N_2_O ([M+H]^+^): 215.2123 Da, found: 215.2123 Da.

**Synthesis of Boc-S1.** The general amide coupling protocol described above was used to couple amine **6** (250 mg, 0.997 mmol) with **Boc-AHA**. Following evaporation of the reaction mixture, the residue was redissolved in 2-methyl-THF (20 mL), then washed sequentially with an equal volume of 10% AcOH, brine (10 mL), saturated NaHCO_3_ (3 × 10 mL), and brine (10 mL). The organic phase was dried over MgSO_4_ and evaporated to give a white solid (233 mg, 54% yield). ^1^H NMR (400 MHz, CDCl_3_) δ 5.75 (s, 1H), 5.67 (s, 1H), 4.61 (s, 1H), 3.23 (m, 4H), 3.09 (q, J = 6.5 Hz, 2H), 2.16 (m, 4H), 1.64 (m, 4H), 1.49 (m, 6H), 1.43 (s, 9H), 1.31 (m, 10H), 0.87 (t, J = 6.6 Hz, 3H) (Figure S24). ^13^C NMR (101 MHz, CDCl_3_) δ 172.9, 172.8, 156.2, 79.1, 40.4, 39.6, 39.1, 36.6, 36.5, 31.5, 29.8, 29.6, 29.2, 28.4, 26.6, 26.4, 26.3, 25.4, 25.1, 22.6, 14.1 (Figure S25). HRMS (ESI) calc’d for C_23_H_45_N_3_O_4_Na ([MNa]^+^): 450.3308, found: 450.3292.

**Deprotection of Boc-S1.** Deprotection of **Boc-S1** (90 mg; 0.212 mmol) was done using the general protocol described above. Following evaporation of the solvent, the residue was resuspended in 1:1 (v/v) DCM/hexanes mixture and triturated with sonication. The supernatant was decanted off and the solid dried under high vacuum, then used without further purification.

**Synthesis of 11.** The general amide coupling protocol described above was used to couple **S1** (40 mg; 0.110 mmol) and hexanoic acid. Following evaporation of the reaction mixture, the residue was redissolved in 2-MeTHF (10 mL) and washed sequentially with 10% AcOH (3 × 10 mL), brine (10 mL), saturated NaHCO_3_ (3 × 10 mL), and brine (10 mL). The organic phase was collected, dried over MgSO_4_ and evaporated. The remaining solid was washed with a mixture of 1:1 (v/v) hexanes: ethyl acetate, before the supernatant decanted off and the solid dried under vacuum to give the product as a white powder (33 mg, 71% yield). ^1^H NMR (400 MHz, CD_3_OD) δ 3.15 (dt, J = 2.4, 7.0 Hz, 6H), 2.17 (m, 6H), 1.61 (sextet, J = 7.6 Hz, 6H), 1.51 (m, 6H), 1.33 (m, 14H), 0.91 (dt, J = 2.0, 7.13 Hz, 6H) (Figure S26). ^13^C NMR (101 MHz, CD_3_OD) δ 176.2, 176.00, 175.98, 40.4, 40.2, 37.1, 37.0, 32.7, 32.5, 30.4, 30.1, 27.7, 27.5, 26.8, 26.7, 26.7, 23.7, 23.4, 14.4, 14.3 (Figure S27). HRMS (ESI) calc’d for C_24_H_47_N_3_O_3_Na ([M+Na]^+^): 448.3515, found: 448.3517.

**Determination of optimal temperature and pH for esterase and peptidase activities of TmbB.** To measure optimal temperature of esterase and peptidase activities, 0.05 µM or 10.4 µM WT-TmbB were incubated in 100 mM citrate/phosphate^35^ pH 8.0 with 200 µM *p*-nitrophenyl butyrate (*p*NPB) (Sigma Aldrich, Oakville, ON, Canada) or 200 µM in-house synthesized *N*-(4-nitrophenyl)hexanamide (*p*NPH) at 20-70 °C for 10 min. For optimal pH, the same concentration of WT-TmbB was used in reactions that were performed in 100 mM citrate/phosphate pH 5.0-pH 8.0, 100 mM sodium phosphate pH 8.0-pH 9.0, or 100 mM 2-(Cyclohexylamino)ethanesulfonic acid (CHES) pH 9.0-pH 10.0 with 200 µM of the same substrates at 55 °C for 10 min. The change in absorbance was measured at 405 nm during the reaction time in a glass cuvette (1 mL) in Cary 3500 Multicell UV-Vis Spectrophotometer (Agilent, Santa Clara, CA, USA).

**Analysis of melting temperatures.** Each wildtype and variant protein was diluted to a final concentration of 10 µM in storage buffer (Tris-HCl pH 7.6 300 mM NaCl, 10% glycerol) and aliquoted in 25 µL portions into the wells of a Hard-Shell® 96-well PCR plate (BIO-RAD, Hercules, CA, USA). A SYPRO^TM^ Orange Gel Stain stock solution (Invitrogen, Carlsbad, CA, USA) was 100 times diluted with deionized water as a working solution (5,000 x to 50 x). Then, 2.5 µL of the diluted dye solution was added to each well. The plate was sealed with the Microseal® ‘B’ seal film (BIO-RAD, Hercules, CA, USA) to prevent evaporation.

Thermal unfolding experiments were carried out using the CFX Connect^TM^ Real-time PCR system (BIO-RAD, Hercules, CA, USA). The melt-curve protocol was programmed to increase the temperature from 10 °C to 100 °C in 0.5 °C increments, holding for 10 s at each step before reading fluorescence. The scan mode was set to FRET, and the melt peak was obtained by plotting the derivative of relative fluorescence units with respect to temperature (-d(RFU)/dT) versus temperature to determine the protein melting temperature (*T_m_*). Each protein sample was measured in triplicate.

**Measurement of thermostability.** The desired enzyme was diluted in reaction buffer (100 mM Tris–HCl, pH 8.0) to a final concentration of 0.1 µM and aliquoted into appropriate volumes. The diluted enzyme samples were incubated in a water bath at different temperatures for predetermined time intervals. At each point, the corresponding microcentrifuge tube was removed and centrifuged at 10,000 × *g* for 5 min to remove any precipitate.

A total of 190 µL of the supernatant was transferred into each well of a 96-well microplate (Greiner Bio-One, Monroe, NC, USA), followed by the addition of 10 µL of *p*NPB dissolved in acetonitrile to yield a final substrate concentration of 0.5 mM. The reaction was monitored at 405 nm for 5 min at 30 °C using the Synergy H1microplate reader (BioTek instruments, Winooski, VT, USA). The initial reaction rates were determined and compared to those of the unheated enzyme to evaluate the loss of enzymatic activity over time at different temperatures. Each enzyme was measured in a triplicate.

**Size exclusion chromatography.** After buffer exchange into a glycerol-free storage buffer (100 mM Tris, pH 7.5, 0.1 M NaCl), the quaternary structure of TmbB was assessed using size exclusion chromatography (SEC) on a Cytiva Superdex 200 Increase 10/300 GL column (bed volume ~24 mL, particle size ~8.6 µm) coupled to a Bio-Rad NGC FPLC system. The column was first equilibrated with SEC buffer (50 mM Tris, pH 7.5, 0.1 M NaCl) at a flow rate of 0.75 mL/min. Column calibration was performed by sequential injection of standard proteins of known molecular weight: 1 mg/mL blue dextran to determine the void volume (V₀), 10 mg/mL bovine serum albumin (BSA; MW 66 kDa), 2 mg/mL β-amylase (MW 200 kDa), 2 mg/mL cytochrome C (MW 12.4 kDa), 3 mg/mL carbonic anhydrase (MW 29 kDa), and 5 mg/mL alcohol dehydrogenase (MW 150 kDa).

The elution volumes of these standards were used to generate a calibration curve plotting elution volume against log molecular weight, allowing determination of the molecular mass of unknown proteins. TmbB was loaded onto the column at a concentration of 2 mg/mL (~1 mL injection volume) and eluted under isocratic conditions with SEC buffer at 0.75 mL/min. The elution profile was monitored by UV absorbance at 280 nm. The elution volume of the peak corresponding to TmbB was compared to the calibration curve to determine Mw of the enzyme and deduce the oligomeric state.

**Hydrolase activity screening for TmbB and variants with mimic nylon-6 and-6,6 substrates.** Tested substrates were dissolved in either water or methanol (**1** – **6**, **8** in water; **7**, **9** – **11** in methanol). The reaction mixtures with 10 µM enzyme and 500 µM substrate were incubated in 100 mM Tris-HCl pH 8.0 at 50 °C for 4 h. The samples were collected and analysed by UPLC-MS using the method described below.

**Dansylation for variant activity screening.** A 40 µL reaction mixture containing 10 µM enzyme in sodium phosphate pH 8.0 and 500 µM of either **1** or **2** was incubated at 40 °C for 24 h. Following incubation, 8 µL of 0.2 M NaOH, 12 µL of saturated NaHCO₃, and 80 µL of 1% dansyl chloride (Sigma Aldrich, Oakville, ON, Canada) in acetone were added, and the mixture was incubated at 40 °C for 45 min. To quench excess reagent and stabilize the fluorescent adducts, 4 µL of 28–30% ammonium hydroxide was added and incubated at room temperature for 30 min. Finally, 280 µL of acetonitrile was added, and the mixture was centrifuged at 2,500 × g for 5 min to remove precipitates prior to analysis.^36^ A 1 µL aliquot of the dansylated sample was spotted in triplicate onto a TLC silica gel 60 F254 plate (Sigma-Aldrich, Oakville, ON, Canada) for thin-layer chromatography (TLC). The plate was developed using a solvent system of acetonitrile and ethyl acetate (20:80, v/v) containing 1% formic acid. After drying the plate, the fluorescence of the dansylated product was visualized under UV light at 364 nm (UVP UVGL-55, Analytik Jena US, CA, USA) (Figure S28).

**Nylon-6,6 synthesis.** Initial evaluation of TmbB activity against nylon-6,6 used commercial films purchased from Goodfellow. However, this material was found to be unsuitable for the UPLC-MS-based assay. Incubations with this material introduced a persistent contaminant that fouled the UPLC-MS flow path and required exceedingly long decontaminations between runs. Nylon-6,6 films were prepared in house by interfacial polymerization, following the precedent of Nagai et al., who prepared thin polyamide films by the same route to quantify rates of enzymatic hydrolysis at a polymer surface.^37^ Nylon-6,6 was synthesized *via* interfacial polycondensation between hexamethylenediamine (Sigma-Aldrich, Oakville, ON, Canada) and adipoyl chloride (Sigma-Aldrich, Oakville, ON, Canada). The organic phase was prepared by dissolving adipoyl chloride (0.50 mL, 3.44 mmol) in 9.5 mL of cyclohexane, while the aqueous phase was prepared by dissolving hexamethylenediamine (0.44 g, 3.8 mmol) in 10 mL of deionized water. To maintain basic conditions and neutralize the HCl generated during polymerization, a few drops of 10% NaOH solution were added to the aqueous phase. The organic phase was carefully poured onto the aqueous solution to form two distinct layers, and vigorous mixing was avoided to allow formation of a continuous polymer film at the interface. Upon contact, a thin nylon-6,6 film immediately formed at the liquid–liquid interface. The film was carefully drawn from the interface using a hook, and the recovered polymer was thoroughly washed with water, followed by sonication in water (10 min) and methanol (10 min). This washing cycle was repeated three times to remove residual monomers and impurities. After a final water rinse, the nylon-6,6 was dried in an oven overnight. Drying was continued until no further polymer formed at the interface. On drying, the accumulated film consolidated into a dense, non-tacky solid (16% yield), which was fragmented with tweezers before use. The resulting pieces were therefore irregular and thicker than the commercial nylon-6 film, so surface area per unit mass did not match between the two polymers. The resulting material was characterized by Fourier Transform Infrared (FTIR) spectroscopy in Attenuated Total Reflectance (ATR) mode to confirm its chemical structure (Figure S29).

**Washing protocols for polyamide film substrates.** Commercial nylon-6 film (UOM Code: 559-148-57, Goodfellow) and nylon-6,6 film produced in house were used as substrates. Nylon-6 films were cut into uniform discs using a single hole punch, whereas nylon-6,6 films were manually fragmented by tweezers. Substrates were weighed in triplicate, and the average mass was calculated to standardize the amount of polymer used per assay (7.2 ± 0.05 mg). Nylon-6 films were cleaned by sequential sonication in methanol (3 min) and deionized water (3 min), followed by air drying to remove residual oligomers and contaminants. Nylon-6,6 films were washed as described under nylon-6,6 synthesis, comprising three cycles of sonication in water (10 min) and methanol (10 min).

**Nylon-6 and nylon-6,6 film time-course assay method.** Nylon-6 (21.8% crystallinity by differential scanning calorimetry (DSC)) and nylon-6,6 films were incubated separately with enzymes in independent reaction mixtures in triplicate. In parallel, a triplicate set of negative control reactions lacking enzyme was included to establish a baseline for background signals and substrate-derived peaks. Reactions were performed in triplicate in 100 mM Tris-HCl buffer (pH 8) in a final volume of 250 µL, containing 7.2 mg of nylon film and 100 µM enzyme. All reactions were incubated at 45 °C with shaking at 400 rpm for 7 days. The samples were collected after certain time intervals and analysed by UPLC-MS using the method described below.

**TmbB variant activity assays with nylon-6 and nylon-6,6 films.** To evaluate engineered variants of TmbB, the same assay setup as the time-course experiment was employed, with modifications to duration. Selected variants were incubated under identical conditions as WT-TmbB, with both nylon-6 and nylon-6,6 films. Reactions were performed in triplicate and quenched after 24 h to assess product release after one day.

**Calibration curves.** Calibration curves for the nylon-6 monomer (6-AHA) and dimer (**1**) were prepared in triplicate and used to determine product conversion at each time interval. Calibration standards were prepared in 50 mM Tris-HCl buffer (pH 7.5) by serial dilution and analysed using UPLC–MS (ESI⁺) following the same sample preparation procedure described for the film degradation assays. Both monomer and dimer calibration curves were constructed in triplicate, correlating peak area with known concentrations (μM), and used to calculate the mass of products released per milligram of nylon-6 film (wt%). The concentrations of monomer and dimer detected in the reaction mixtures were determined from their respective calibration curves. The measured concentrations were multiplied by two to correct for the dilution factor introduced upon addition of the 0.1% TFA quenching solution and subsequently converted to mass. Final conversions are reported as milligrams of monomer or dimer released per initial milligram of film substrate (wt%).

**UPLC-MS sample treatment and method.** After incubation, aliquots (12 µL) were quenched with an equal volume of 0.1% trifluoroacetic acid (TFA) in H₂O/acetonitrile (1:1, v/v). Quenched samples were kept on ice for 1 h and stored at 4 °C for 12 h prior to analysis. Samples were centrifuged for five minutes at 21,300 × *g* before removing 20 μL of supernatant and placing in UPLC vials for analysis. UPLC-MS analyses were performed on a Waters® ACQUITY® UPLC coupled to a Waters® MassLynx® mass spectrometer operating in positive electrospray ionization (ESI^+^) mode. Product detection and tentative identification were performed using selected ion recording (SIR) of target mass traces. Chromatographic separation was performed on a Cortecs UPLC T3 column (1.6 µm, 2.1 × 100 mm) with a 1 µL injection volume and a flow rate of 0.2 mL min⁻¹. The mobile phases consisted of water, acetonitrile (ACN), and formic acid (1%), and separations used the following method: 85% water, 5% ACN, 10% formic acid (1%) for the first 2 min; a linear transition to 50% water, 40% ACN, 10% formic acid (1%) over 4 min; ramping to 0% water, 90% ACN, 10% formic acid (1%) between 6 and 7.5 min, held until 9.5 min to ensure complete elution of hydrophobic compounds; and finally re-equilibration to starting conditions (85% water, 5% ACN, 10% formic acid (1%)) from 9.5 to 11 min, maintained until 13 min to restore baseline for subsequent injections. The eluents were simultaneously analysed by mass spectrometry with the MS scan covering *m/z* 50-2000 with a cone voltage of 35 V in ES+ ionization mode with a source temperature of 150 °C and a desolvation temperature of 350 °C.

**Crystallization protocols.** Purified protein was concentrated to 10 mg/mL using a 10 kDa molecular weight cutoff (MWCO) centrifugal concentrator. Prior to crystallization, the protein was buffer exchanged into the previously described storage buffer, with glycerol omitted. Initial crystallization screens were performed using Hampton Research screen (HR2-134) via the sitting-drop vapor-diffusion method. Drops consisted of 1 μL of protein solution mixed with 1 μL of reservoir solution. Crystals were obtained and subsequently optimized in a reservoir solution containing 0.005 M CoCl_2_, 0.005 M MgCl_2_, 0.1 M HEPES (pH 7.2-8.1), and 12% (w/v) polyethylene glycol (PEG) 3350. Crystals were grown at 20 °C until they reached approximate dimensions of 50 × 80 × 150 μm within 4–7 days. For the co-crystallization of protein-ligand complexes, the purified protein was pre-incubated with substrates (dissolved in ethanol) at a 1:5 protein-to-ligand molar ratio for 30 minutes at 20 °C prior to setup. Complex crystals were grown under the same optimized conditions as the apo enzyme.

For data collection, crystals were harvested and briefly soaked (approximately 20 s) in a cryoprotectant solution consisting of the mother liquor supplemented with 10–20% (v/v) ethylene glycol before being flash-cooled in liquid nitrogen. X-ray diffraction data were collected at the Canadian Light Source (CLS) on the CMCF-ID beamline at a wavelength of 0.9537 Å, utilizing an Eiger X 9M detector. Diffraction data were processed using XDS and POINTLESS.^38,39^ Data processing and scaling statistics are summarized in Table S3.

The structure was solved by molecular replacement using an AlphaFold3-predicted structure of TmbB as the initial search model in Phaser.^24,40^ Model building was performed using Coot,^41^ and crystallographic refinement was carried out using REFMAC5 within the CCP4 cloud suite.^42,43^ Water molecules were placed automatically and subsequently inspected and adjusted manually. Ligands, metal ions, and other solvent molecules were modelled into the structure where supported by distinct Fo−Fc differences in electron density. Crystal packing was examined in all five structures. The closed lid observed with **10** (PDB 38MU) makes no contact with neighbouring molecules, so its conformation is not imposed by the crystal. In the other structures, lid contacts are limited to its C-terminal end and do not involve Y200. Atomic coordinates and structure factors have been deposited in the Protein Data Bank (PDB) under accession codes (Apo TmbB-S141A - 38MI, TmbB-S141A with **1** - 39AR, TmbB-S141A with **3** - 38NO, TmbB-S141A with **10** - 38MU, TmbB-S141A with **11** - 38ZB).

**Ligand docking models for TmbB.** Co-folded complexes of TmbB with dimer **1** and trimer **2** were generated using Boltz-2 as implemented in Neurosnap.^44^ The TmbB amino acid sequence and the structure of each ligand were submitted, and the returned poses were ranked by model confidence score (0 to 1); ranks 1 and 2 for **2** are shown in Figure S16D.

**Table S1.** Sequence identity matrix demonstrating the interrelatedness of each NylB homologue identified here with NylB_p2_ (P07061), NylBʹ_p2_ (P07062), and NylB_NK87_ (GenBank: BAA01524.1).

| % | SftB | NylB_p2_ | NylBʹ_p2_ | NylB_NK87_ | HvmB | TpxB | TmcB | TmbB |
| --- | --- | --- | --- | --- | --- | --- | --- | --- |
| SftB | 100 | - | - | - | - | - | - | - |
| NylB_p2_ | 21.1 | 100 | - | - | - | - | - | - |
| NylBʹ_p2_ | 20.5 | 88.0 | 100 | - | - | - | - | - |
| NylB_NK87_ | 24.2 | 35.4 | 34.3 | 100 | - | - | - | - |
| HvmB | 23.6 | 31.9 | 31.4 | 52.2 | 100 | - | - | - |
| TpxB | 27.3 | 24.6 | 23.7 | 28.1 | 29.5 | 100 | - | - |
| TmcB | 24.1 | 28.8 | 28.5 | 30.9 | 26.6 | 29.7 | 100 | - |
| TmbB | 24.6 | 31.2 | 30.1 | 30.0 | 32.1 | 29.2 | 35.3 | 100 |

**Table S2.** Matrix summarizing alignments between the structures of 1WYC and 2DCF and the AlphaFold3-predicted structure of each putative NylB. For the sake of completion, the AlphaFold3-predicted structures of NylB_p2_, NylBʹ_p2_, and NylB_NK87_ were also included. The number of matched C_α_ atoms retained after alignment are provided (ratios describe the number of matched C_α_ atoms and the total number of C_α_ atoms), along with the pruned RMSD and the global value (in parentheses).

| RMSD | 2DCF | 1WYC | SftB | NylB_p2_ | NylBʹ_p2_ | NylB_NK87_ | HvmB | TpxB | TmcB |
| --- | --- | --- | --- | --- | --- | --- | --- | --- | --- |
| 1WYC | 376/384; 0.18 Å (0.58 Å) | - | - | - | - | - | - | - | - |
| SftB | 212/328; 1.04 Å (8.99 Å) | 202/327; 1.00 Å (9.10 Å) | - | - | - | - | - | - | - |
| NylB_p2_ | 379/384; 0.29 Å (0.59 Å) | 371/384; 0.30 Å (0.78 Å) | 208/333; 1.02 Å (9.83 Å) | - | - | - | - | - | - |
| NylBʹ_p2_ | 384/384; 0.24 Å | 377/384; 0.25 Å (0.51 Å) | 216/334; 1.06 Å (9.05 Å) | 385/392; 0.26 Å (0.67 Å) | - | - | - | - | - |
| NylB_NK87_ | 269/377; 0.94 Å (11.69 Å) | 265/377; 0.94 Å (11.65 Å) | 241/329; 1.05 Å (3.95 Å) | 273/380; 0.93 Å (12.04 Å) | 272/381; 0.93 Å (12.03 Å) | - | - | - | - |
| HvmB | 261/374; 0.86 Å (11.47 Å) | 258/376; 0.91 Å (11.58 Å) | 232/334; 1.01 Å (4.54 Å) | 270/384; 0.90 Å (11.54 Å) | 267/384; 0.89 Å (11.52 Å) | 366/394; 0.64 Å (1.40 Å) | - | - | - |
| TpxB | 226/353; 1.06 Å (9.77 Å) | 218/347; 1.06 Å (9.83 Å) | 235/343; 0.90 Å (11.74 Å) | 221/362; 1.07 Å (13.78 Å) | 228/381; 1.06 Å (13.76 Å) | 260/352; 0.91 Å (8.72 Å) | 252/363; 0.87 Å (8.36 Å) | - | - |
| TmcB | 204/346; 0.92 Å (14.91 Å) | 200/348; 0.90 Å (14.91 Å) | 227/327; 0.95 Å (16.58 Å) | 222/353; 0.95 Å (10.66 Å) | 230/362; 0.97 Å (17.14 Å) | 247/359; 0.97 Å (9.46 Å) | 238/356; 0.94 Å (7.78 Å) | 216/352; 0.85 Å (16.56 Å) | - |
| TmbB | 223/364; 0.94 Å (11.02 Å) | 220/364; 0.95 Å (11.07 Å) | 235/345; 0.92 Å (7.12 Å) | 207/362; 0.91 Å (11.83 Å) | 224/372; 0.96 Å (13.22 Å) | 292/375; 0.93 Å (6.56 Å) | 266/373; 0.86 Å (5.50 Å) | 247/359; 0.84 Å (11.65 Å) | 252/380; 0.88 Å (31.97 Å) |

### **Table S3.** Crystallographic data and structure refinement parameters for solved structures.

|  | Apo TmbB-S141A | TmbB-S141A with **1** | TmbB-S141A with **3** | TmbB-S141A with **10** | TmbB-S141A with **11** |
| --- | --- | --- | --- | --- | --- |
| **Data collection** | | | | | |
| Beamline / source | CLSI Beamline 08ID-1 | CLSI Beamline 08ID-1 | CLSI Beamline 08ID-1 | CLSI Beamline 08ID-1 | CLSI Beamline 08ID-1 |
| Wavelength (Å) | 0.95373 | 0.95373 | 0.95373 | 0.95373 | 0.95373 |
| Temperature (K) | 100 | 100 | 100 | 100 | 100 |
| Space group | C222_1_ | P12_1_1 | P12_1_1 | P3_1_21 | P12_1_1 |
| Unit cell a, b, c (Å) | 77.36 138.23 133.12 | 79.17 129.6 83.34 | 79.34 129.81 83.14 | 82.47 82.47 418.54 | 79.39 130.05 83.37 |
| Unit cell α, β, γ (°) | 90.00 90.00 90.00 | 90.00 116.95 90.00 | 90.00 117.07 90.00 | 90.00 90.00 120.00 | 90.00 117.00 90.00 |
| Resolution range (Å) | 47.94-2.47  (2.53-2.47) | 48.83-1.59  (1.63-1.59) | 48.80-2.03  (2.09-2.03) | 46.50-1.56  (1.60-1.56) | 48.93-1.75  (1.80-1.75) |
| Total reflections | 335995 | 1272556 | 527783 | 4699518 | 865604 |
| Unique reflections | 25966 | 195260 | 77243 | 236212 | 147922 |
| Multiplicity | 12.9 | 6.5 | 6.8 | 19.9 | 5.9 |
| Completeness (%) | 99.9(100.0) | 97.2(77.2) | 79.9(23.0) | 100.0(100.0) | 96.9(80.5) |
| Mean I/σ(I) | 6.1 | 10.3 | 6.2 | 10.6 | 5.7 |
| R-meas (%) | 33.3 | 11.8 | 22.7 | 16.2 | 22.3 |
| CC_½_ | 0.992 | 0.998 | 0.990 | 0.997 | 0.986 |
| Wilson B-factor (Å²) | 35.1 | 15.0 | 22.2 | 21.5 | 15.1 |
| **Refinement** | | | | | |
| Resolution range (Å) | 47.94-2.47 | 48.83-1.59 | 48.80-2.03 | 46.50-1.56 | 48.93-1.75 |
| Number of protein chains in the asymmetric unit | 2 | 4 | 4 | 4 | 4 |
| Reflections used in refinement / R-free set | 25966/1996 | 195260/2034 | 77243/1980 | 236212/2007 | 147922/1647 |
| R-work / R-free | 0.187/0.272 | 0.165/0.197 | 0.200/0.257 | 0.199/0.242 | 0.194/0.234 |
| Mean B-factors (Å²), overall | 51.0 | 25.0 | 35.0 | 32.0 | 24.0 |
| Mean B-factors (Å²), ligands | - | 61.5 | 50.6 | 61.7 | 46.4 |
| Mean B-factors (Å²), solvent | 41.6 | 34.3 | 35.9 | 39.1 | 29.0 |
| RMSD bond lengths (Å) | 0.0104 | 0.0149 | 0.0102 | 0.0111 | 0.0143 |
| RMSD bond angles (°) | 2.2720 | 2.3340 | 1.8970 | 1.9090 | 2.0530 |
| **Validation** | | | | | |
| Ramachandran favoured (%) | 94.5 | 97.3 | 96.7 | 97.2 | 97.1 |
| Ramachandran outliers (%) | 0.5 | 0.3 | 0.3 | 0.3 | 0.1 |
| Sidechain outliers (%) | 4 | 1.1 | 0.7 | 1.2 | 0.1 |
| Clashscore | 1 | 3 | 2 | 2 | 2.3 |
| MolProbity^45^ score | 1.62 | 1.28 | 1.17 | 1.18 | 1.24 |
| **Deposition** | | | | | |
| PDB ID | 38MI | 39AR | 38NO | 38MU | 38ZB |

Values in parentheses are for the highest-resolution shell.

### **Table S4.** Melting temperatures for TmbB variants and NylB_p2_, determined by SYPRO Orange thermal shift assay. Values are the mean of three replicate wells and errors are one standard deviation; differences of less than 0.5 °C are within the systematic reproducibility of the assay.

| **Enzyme** | **Variant** | ***T*_m_ (°C)** |
| --- | --- | --- |
| NylB_p2_ | WT | 45.7 ± 0.1 |
| TmbB | WT | 59.7 ± 0.1 |
|  | K144Q | 59.6 ± 0.1 |
|  | Y242A | 57.3 ± 0.1 |
|  | Y242F | 58.6 ± 0.1 |
|  | N52R | 58.9 ± 0.1 |
|  | E198Q | 55.0 ± 0.1 |
|  | H212D | 47.9 ± 0.1 |
|  | H212E | 51.7 ± 0.2 |
|  | F223D | 48.7 ± 0.1 |
|  | G296N | 54.5 ± 0.1 |
|  | L365F | 58.7 ± 0.1 |
|  | G391W | 59.1 ± 0.1 |
|  | G394W | 59.2 ± 0.1 |

**Table S5.** Primers used for site‑directed mutagenesis to generate TmbB variants. The mutated nucleotides are indicated by underlining.

| **Primer** | **Sequence** |
| --- | --- |
| N52R-F | 5’-CGCTGGCGCATGCGTGATGCAGACGTG-3’ |
| N52R-R | 5’-CACGTCTGCATCACGCATGCGCCAGCG-3’ |
| S141A-F | 5’-TATGGGCTGGGCGATGACAAAGT-3’ |
| S141A-R | 5’-AAACGCGTGCGTTCATT-3’ |
| K144Q-F | 5’-ATGACACAATCTTTGACGAG-3’ |
| K144Q-R | 5’-AGACCAGCCCATAAAACG-3’ |
| E198Q-F | 5’-GGTTGATTACGAGCAGCGCTATGACTTTG-3’ |
| E198Q-R | 5’-CAAAGTCATAGCGCTGCTCGTAATCAACC-3’ |
| H212D-F | 5’-GGCATCAAATGATATTAACGCCTTGG-3’ |
| H212D-R | 5’-GCGATACCTGGGTTGGCAAAG-3’ |
| H212E-F | 5’-GGCATCAAATGAAATTAACGCCTTGG-3’ |
| H212E-R | 5’-GCGATACCTGGGTTGGCAAAG-3’ |
| F223D-F | 5’-CGTAGCGCGTGATGCAGACGTTGC-3’ |
| F223D-R | 5’-GCAACGTCTGCATCACGCGCTACG-3’ |
| Y242A-F | 5’-TTCGCCGCTAAAACGATCGACACAGC-3’ |
| Y242A-R | 5’-TACCTCCCCCGGTTTTGACTTGCG-3’ |
| Y242F-F | 5’-TTCGCCTTCAAAACGATCGACACAGCC-3’ |
| Y242F-R | 5’-TACCTCCCCCGGTTTTGACTTGCG-3’ |
| G296N-F | 5’-TTCTCCAACGCTGGCTTCAACGC-3’ |
| G296N-R | 5’-TTCGCGACCCGTTCCTGGCT-3’ |
| L365F-F | 5’-TTCCGCGATCGGGTTTCAGGGCCAGTACG-3’ |
| L365F-R | 5’-CGTACTGGCCCTGAAACCCGATCGCGGAA-3’ |
| G391W-F | 5’-CCACCAATGGAATGGTCGGTAGGGCAG-3’ |
| G391W-R | 5’-CTGCCCTACCGACCATTCCATTGGTGG-3’ |
| G394W-F | 5’-GAAGGCTCGGTATGGCAGGAGACTATG-3’ |
| G394W-R | 5’-CATAGTCTCCTGCCATACCGAGCCTTC-3’ |

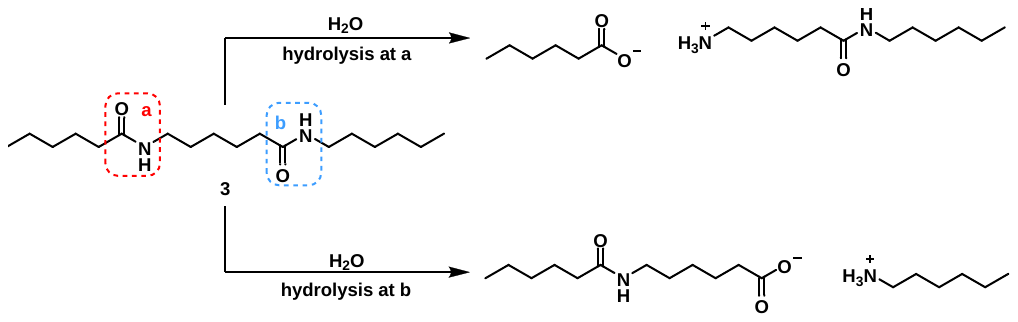

### **Scheme S1.** Hydrolysis of the two non-equivalent amides in **3** yield different products.

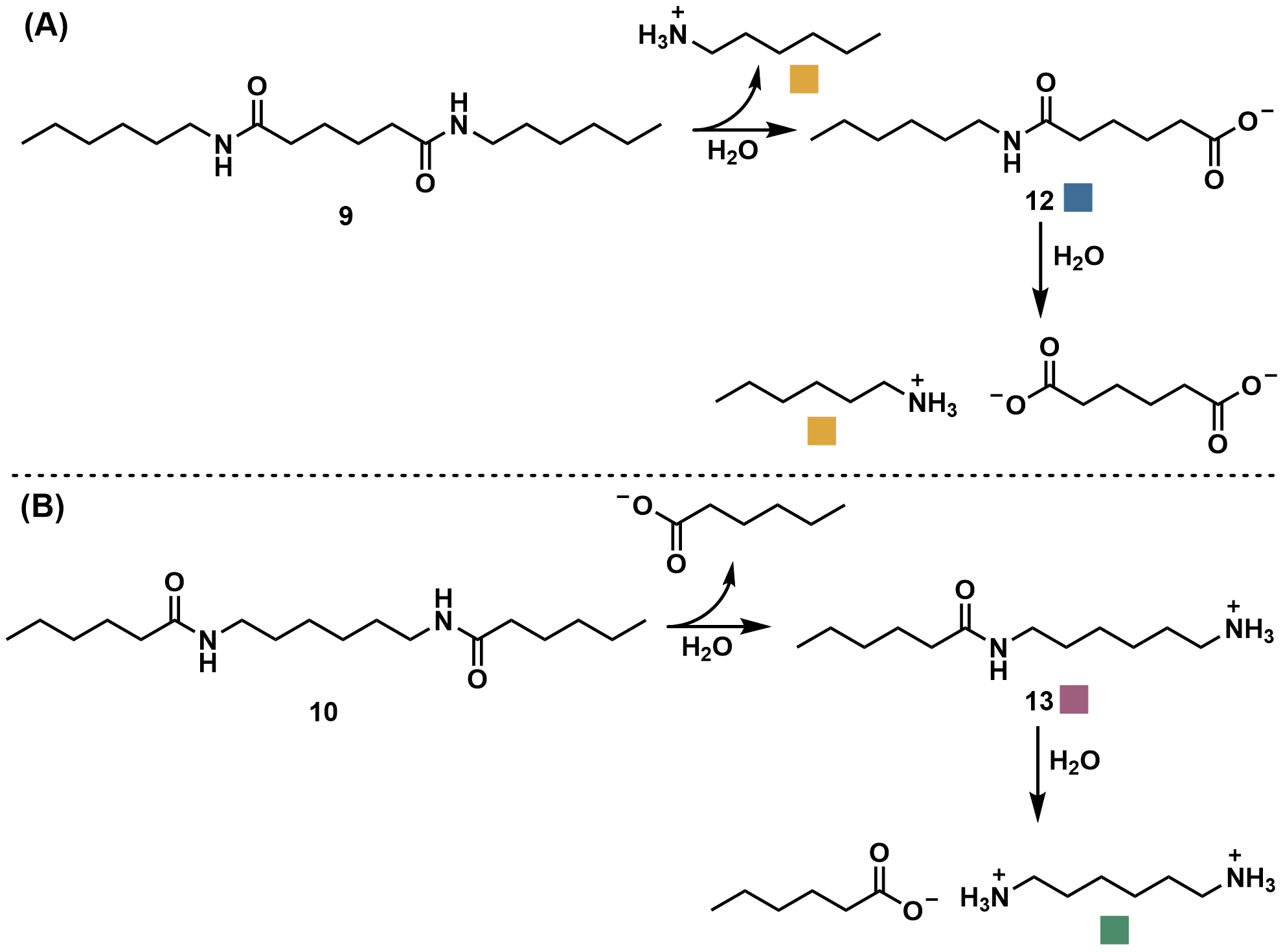

**Scheme S2.** Hydrolysis of the nylon-6,6 trimer analogues **9** and **10**. (A) The two amides of **9** are equivalent, so hydrolysis of either releases hexylamine and 6-(hexylamino)-6-oxohexanoate (**12**). Hydrolysis of **12** releases a second equivalent of hexylamine along with adipate. (B) The two amides of **10** are also equivalent, so hydrolysis of either releases hexanoate and *N*-(6-aminohexyl)hexanamide (**13**). Hydrolysis of **13** releases a second equivalent of hexanoate together with hexamethylenediamine. Coloured squares denote the species monitored by UPLC-MS (see Figure 6).

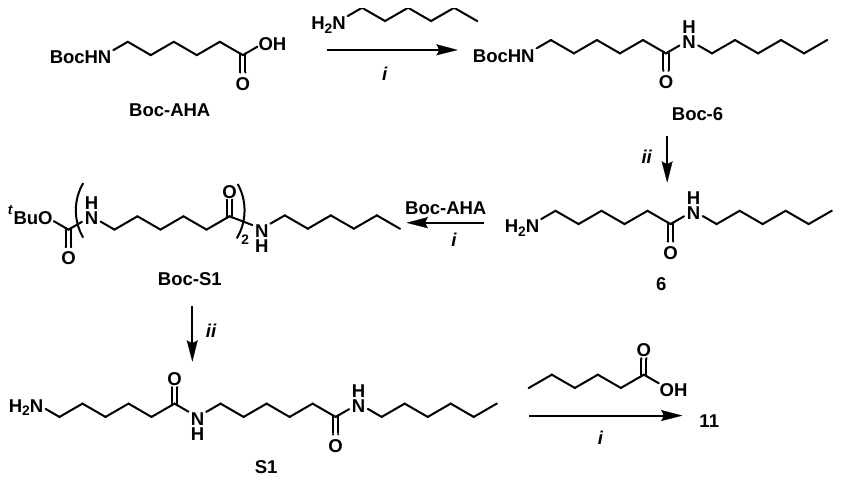

**Scheme S3.** Synthesis of **11** was afforded by a series of amide couplings (i) and Boc deprotections (*ii*; see general procedures above). Boc = *tert*-butoxycarbonyl. Deprotections afforded hydrochloride salts, which were used without further purification. Yields and characterization data are given in the Methods section.

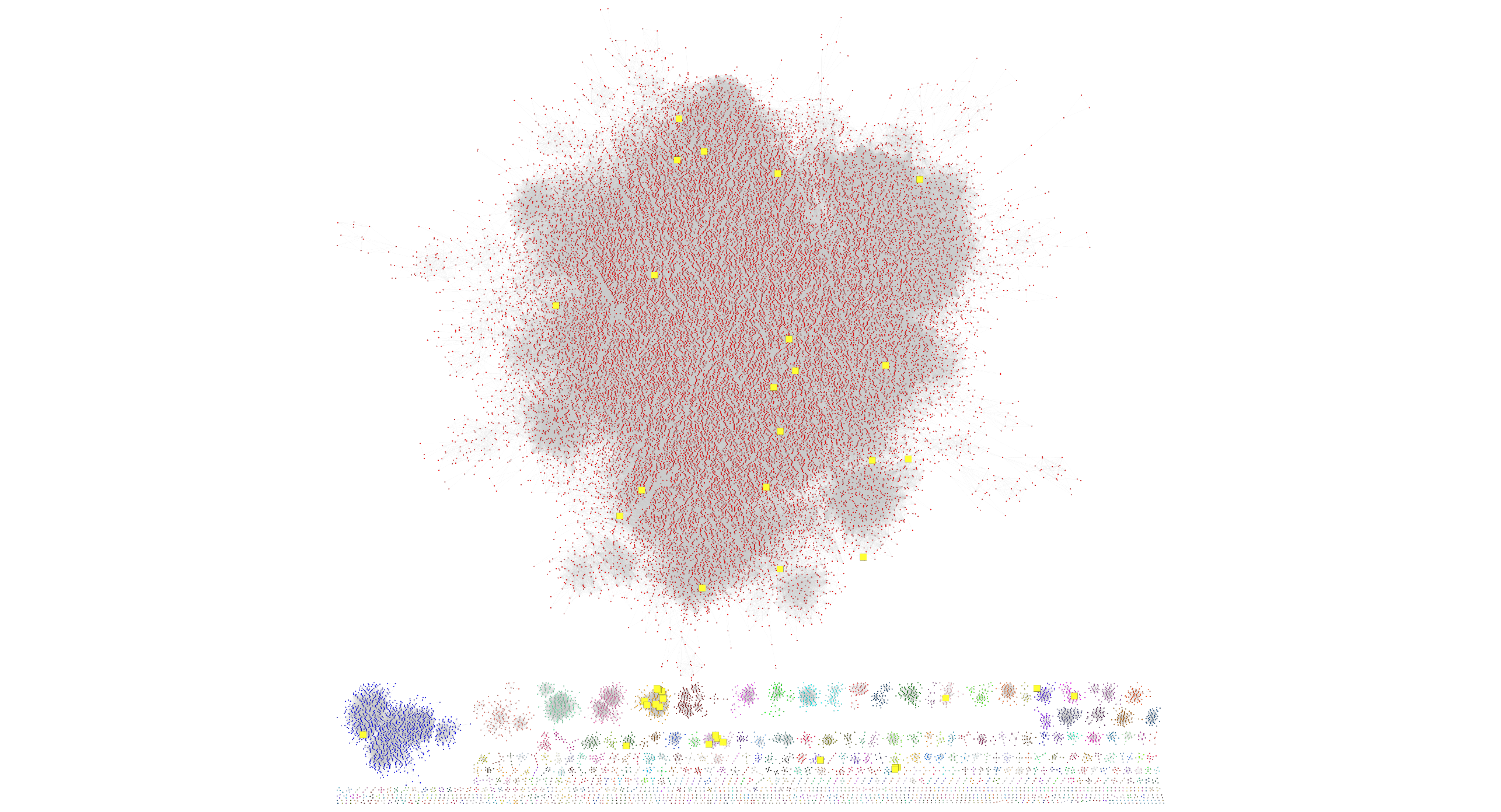

**Figure S1.** The RepNode50 sequence similarity network of IPR001466 at an alignment score of 55 (~ 22% sequence ID). All proteins with SwissProt annotations are shown with yellow nodes. The single yellow node in the second-largest cluster contains NylB_p2_ and NylB′_p2_, which share 88.0% identity (Table S1).

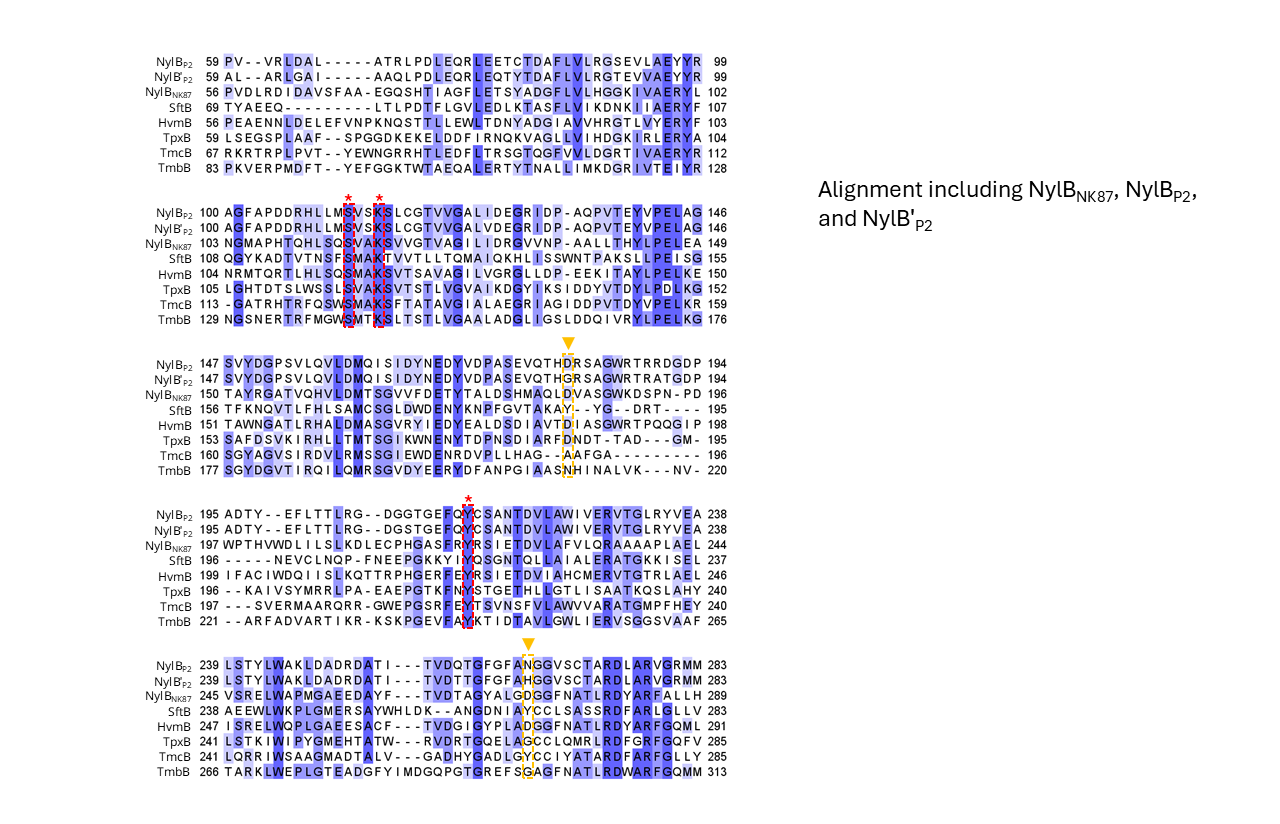

**Figure S2.** Partial sequence alignment of the NylB_p2_ and NylBʹ_p2_ from *Paenarthrobacter* *ureafaciens* KI72 and NylB_NK87_ from *Pseudomonas* sp. NK87 with the putative homologues pursued here. Residues comprising the Ser-Lys-Tyr catalytic triad are highlighted with a red asterisk (*****) while residues suggested by Negoro to be important for 6-AHA dimer (**1**) hydrolase activity are highlighted with an orange triangle (**▼**).^27^

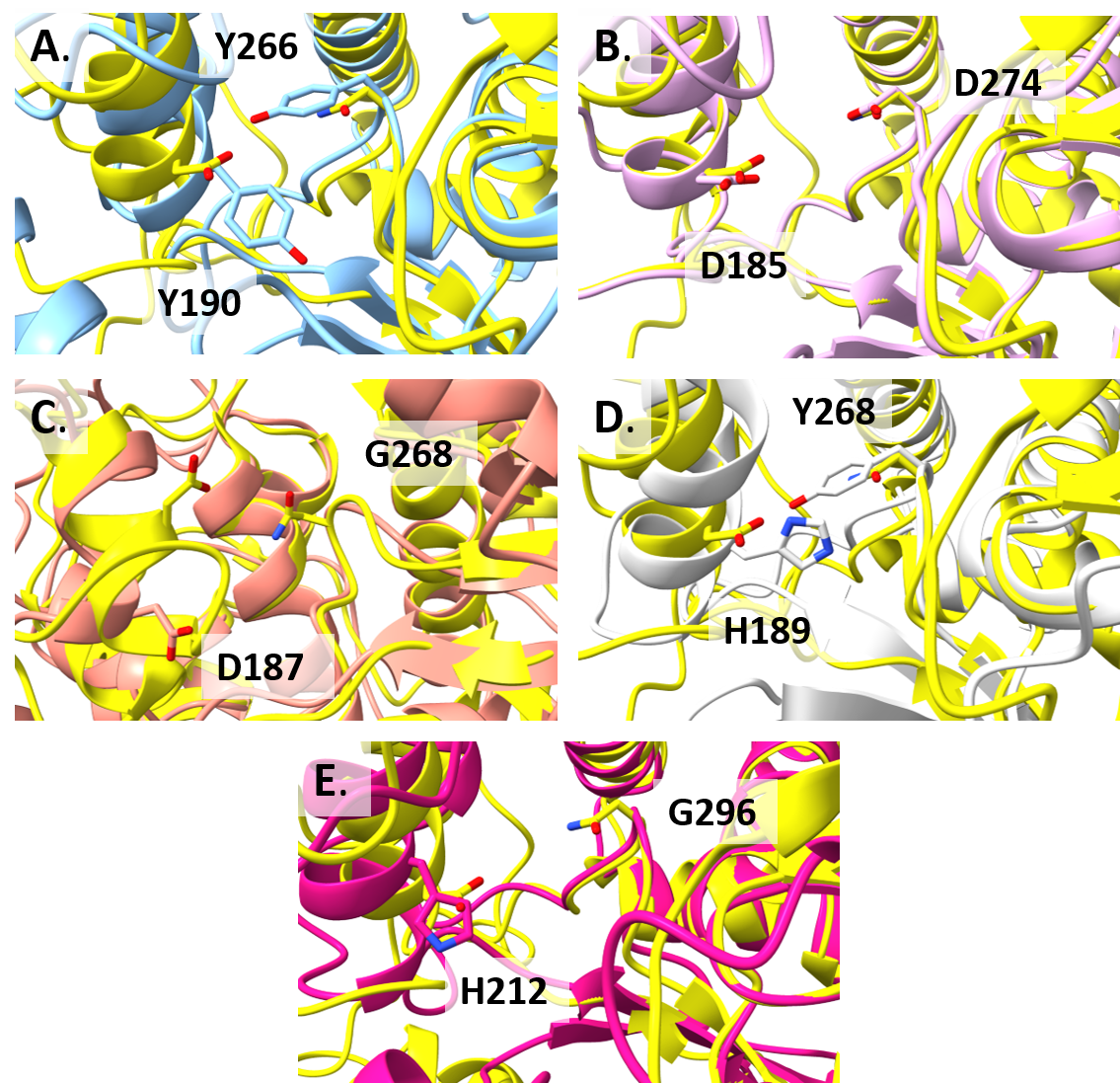

**Figure S3.** Partial structural alignment of Hyb-24DN (yellow; PDB ID: 1WYC) with AlphaFold3 predicted structures of SftB (**A**; blue), HvmB (**B**; pink), TpxB (**C**; salmon), TmcB (**D**; white), and TmbB (**E**; magenta). The sidechains that occupy the equivalent positions of the D181 and N266 residues are shown explicitly in each overlay. While D187 in TpxB (Panel C) was predicted to be conserved via multiple sequence alignment, structural predictions suggest that this residue may be positioned improperly, relative to D181 in Hyb-24DN.

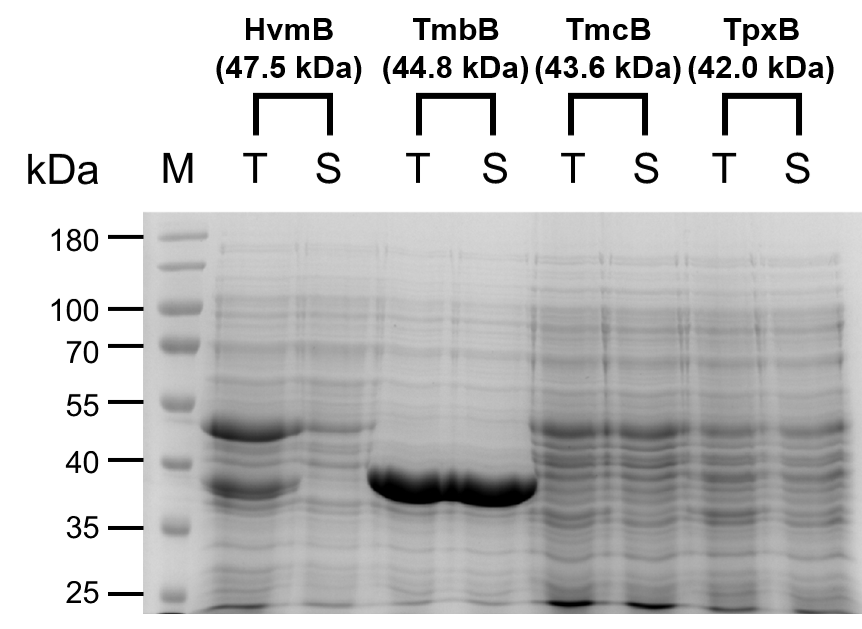

**Figure S4.** Expression of novel NylB-type nylonases in *E. coli* BL21 (DE3). Cells harboring pET28a(+) plasmids encoding the respective NylB-type nylonases were cultured in LB medium induced with 0.1 mM IPTG and grown at 20 °C with shaking at 180 rpm for 24 h. Equal volume of cell suspensions were harvested by centrifugation, lysed (total protein sample) and centrifuged to remove insoluble material. Supernatant was collected (soluble protein), Lane M: molecular weight marker, lane T: total protein and lane S: soluble protein. SftB is not shown, as no expression was detected.

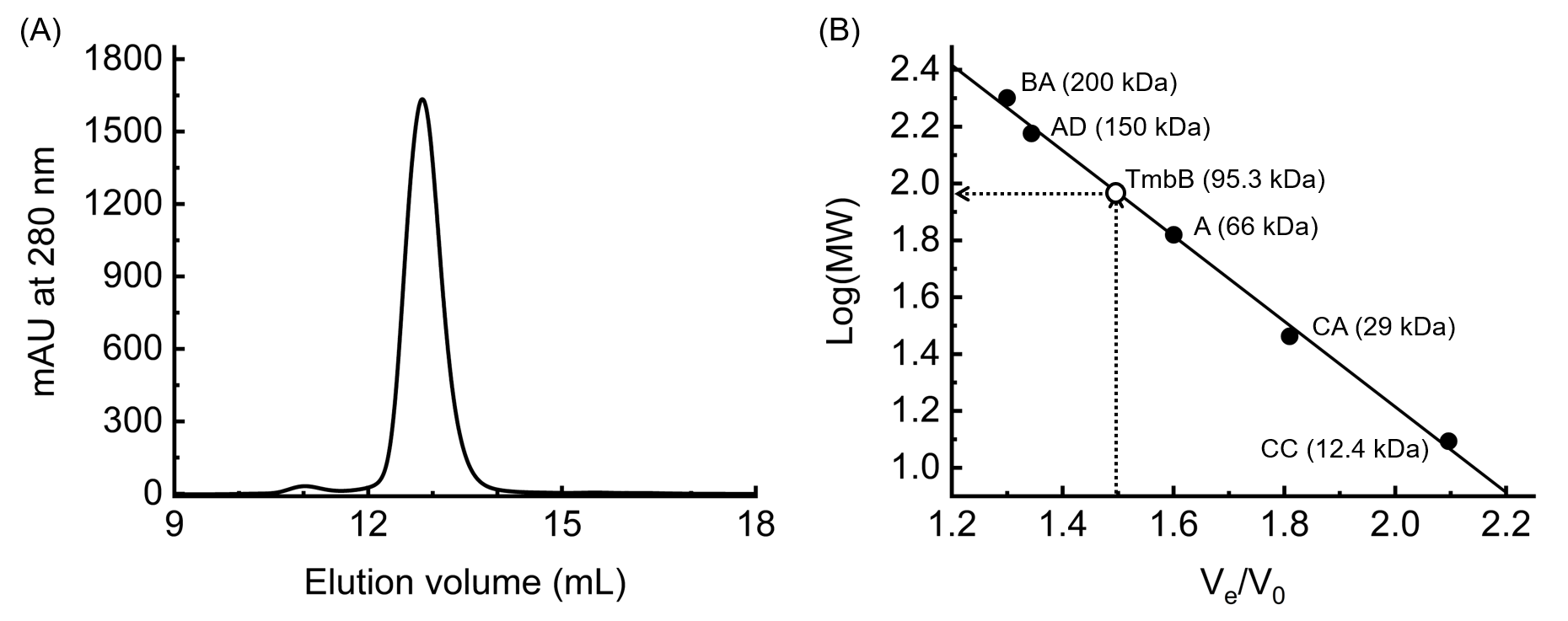

**Figure S5.** Analysis of the quaternary structure of TmbB (2.0 mg/mL) via size-exclusion chromatography in 50 mM Tris, pH 7.5, 0.1 M NaCl. (A) The major species eluted as a single peak at 12.8 mL (*V*_e_/*V*_0_; 1.49), corresponding to an apparent molecular weight of 95.3 kDa ± 0.5 kDa (Log(MW/kDa): 1.98) consistent with a dimer (theoretical monomer MW = 44.8 kDa). (B) The *V*_e_/*V*_0_ value of TmbB is indicated on a calibration curve using beta-amylase (BA, 200 kDa), alcohol dehydrogenase (AD, 150 kDa), albumin (A, 66 kDa), carbonic anhydrase (CA, 29 kDa) and cytochrome C (CC, 12.4 kDa).

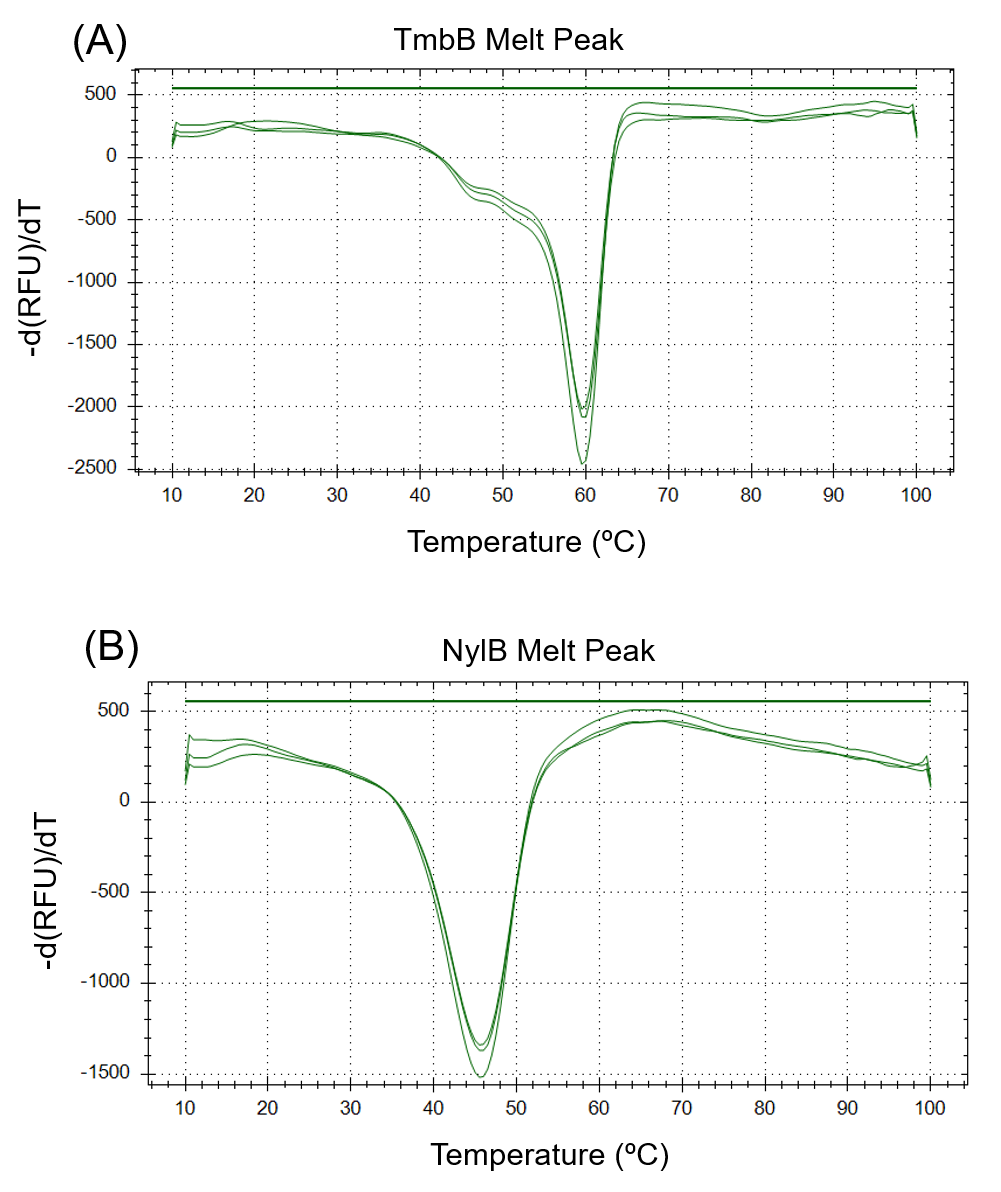

**Figure S6.** Thermal unfolding of TmbB (A) and NylB_p2_ (B). Melting temperatures were assessed by incubating 10 µM protein in 50 mM Tris-HCl buffer (pH 7.6) containing 0.3 M NaCl, 10% (v/v) glycerol, and 5x SYPRO™ Orange dye. Samples were subjected to a temperature gradient from 10 °C to 100 °C in 0.5 °C increments, with each step held for 10 seconds. Fluorescence intensity was recorded at 568 nm. Each of the triplicate unfolding curves are presented above.

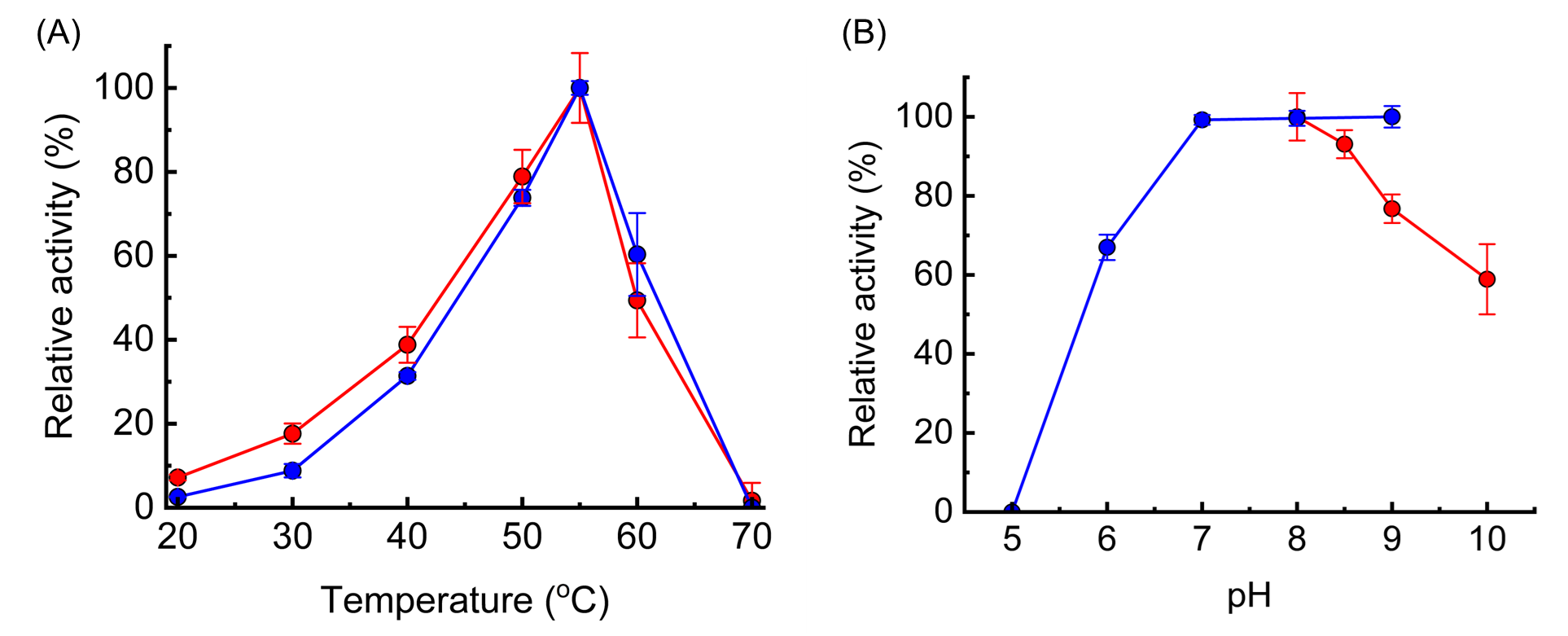

**Figure S7.** Relative initial rates of TmbB-catalysed hydrolysis of *p*NPB (red circles) and *p*NPH (blue circles) at various temperatures and pH. (A) Initial rates were measured using 0.2 mM substrate and 0.05 µM and 10.4 µM TmbB for *p*NPB and *p*NPH, respectively, in 100 mM citrate/phosphate buffer at pH 8.0. (B) Relative activities of TmbB-catalysed hydrolysis of *p*NPB (red circles) and *p*NPH (blue circles) as a function of pH. Reactions were performed at 55 °C with 0.2 mM substrate and 0.05 µM or 10.4 µM TmbB for *p*NPB and *p*NPH, respectively. Buffers used included 100 mM citrate/phosphate (pH 5.0 - 8.0), 100 mM sodium phosphate (pH 8.0 - 9.0), and 100 mM 2-(cyclohexylamino)ethanesulfonic acid (CHES) (pH 9.0 - 10.0). Absorbance at 405 nm was monitored for 10 min. Each data point represents the average (± standard deviations) from three independent measurements.

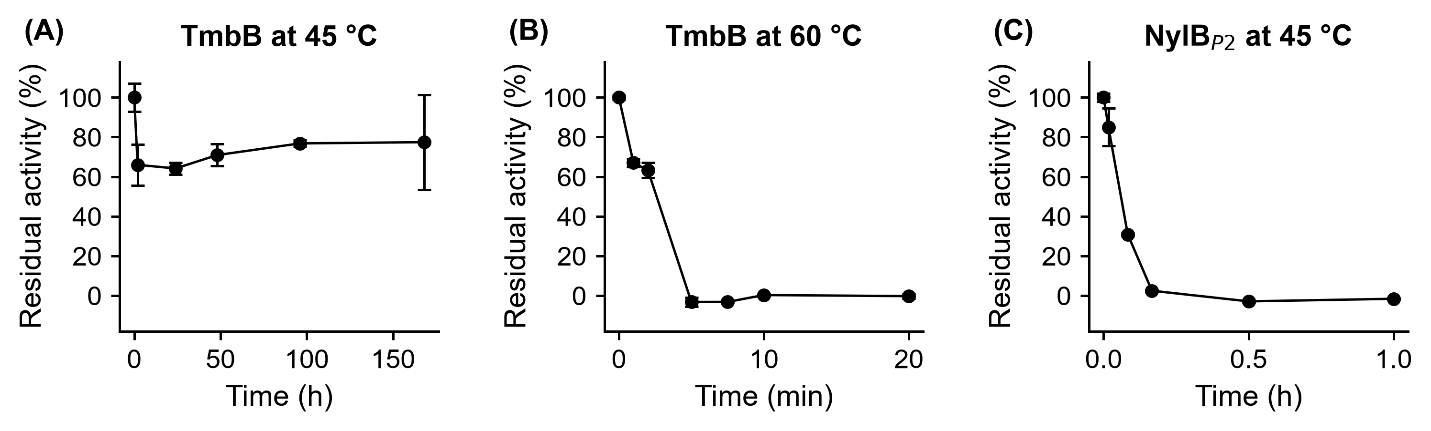

**Figure S8.** Thermal inactivation profiles for TmbB and NylB_p2_ observed during incubation at 45 °C (A, C), as well as for TmbB at 60 °C (B). Remaining hydrolytic activity against 0.5 mM *p*NPB was assessed at 30°C, pH 8.0 (100 mM Tris) for 5 minutes following incubation of 0.1 µM enzyme in 100 mM Tris, pH 8.0 at the relevant temperature for variable lengths of time. All experiments were performed in triplicate.

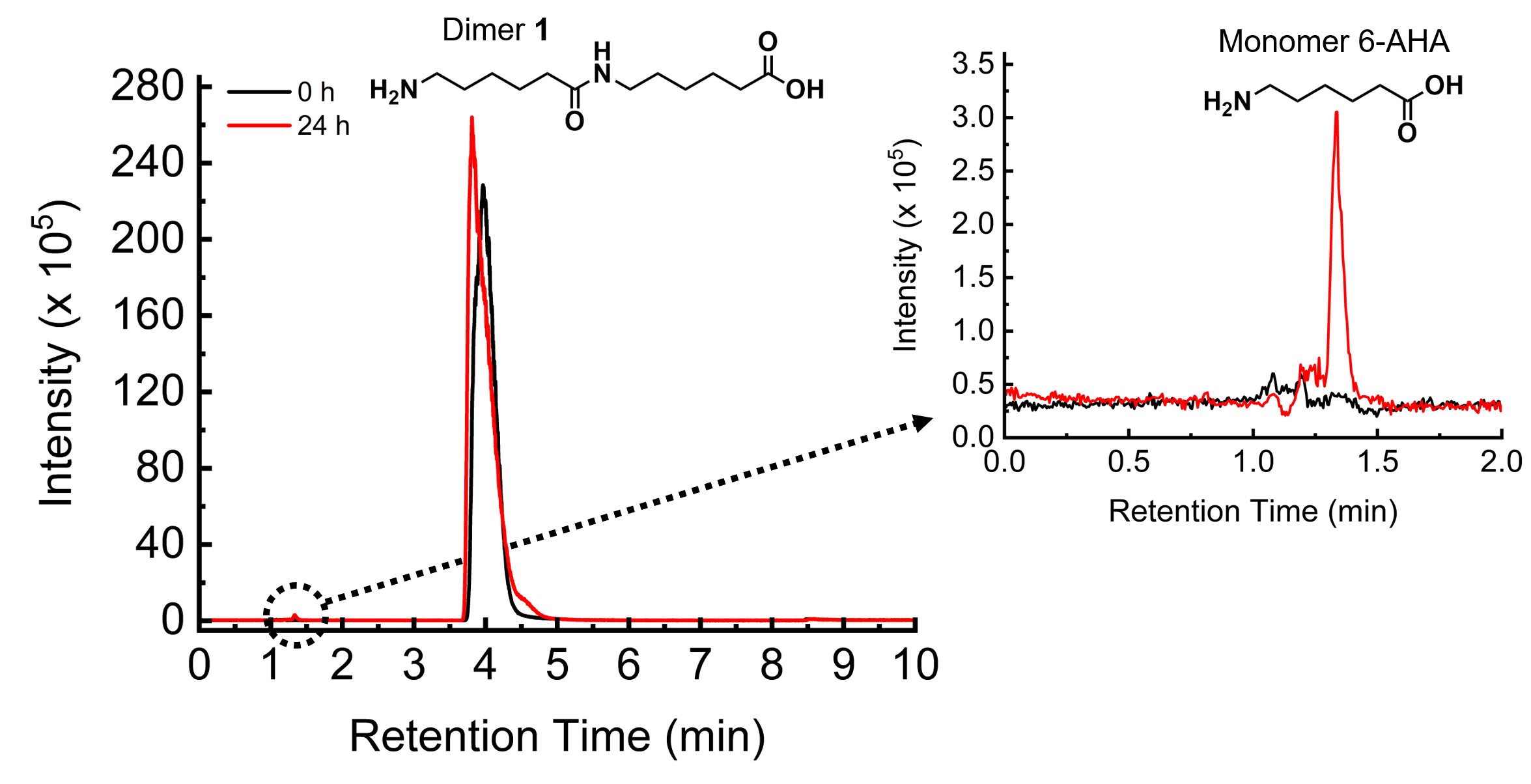

### **Figure S9.** UPLC-MS single ion recording (SIR) chromatogram (m/z (**1**): 245.33; m/z (6-AHA): 132.18) showing degradation of dimer **1** (500 µM) after incubation with 100 µM TmbB at 55 °C for 24 h.

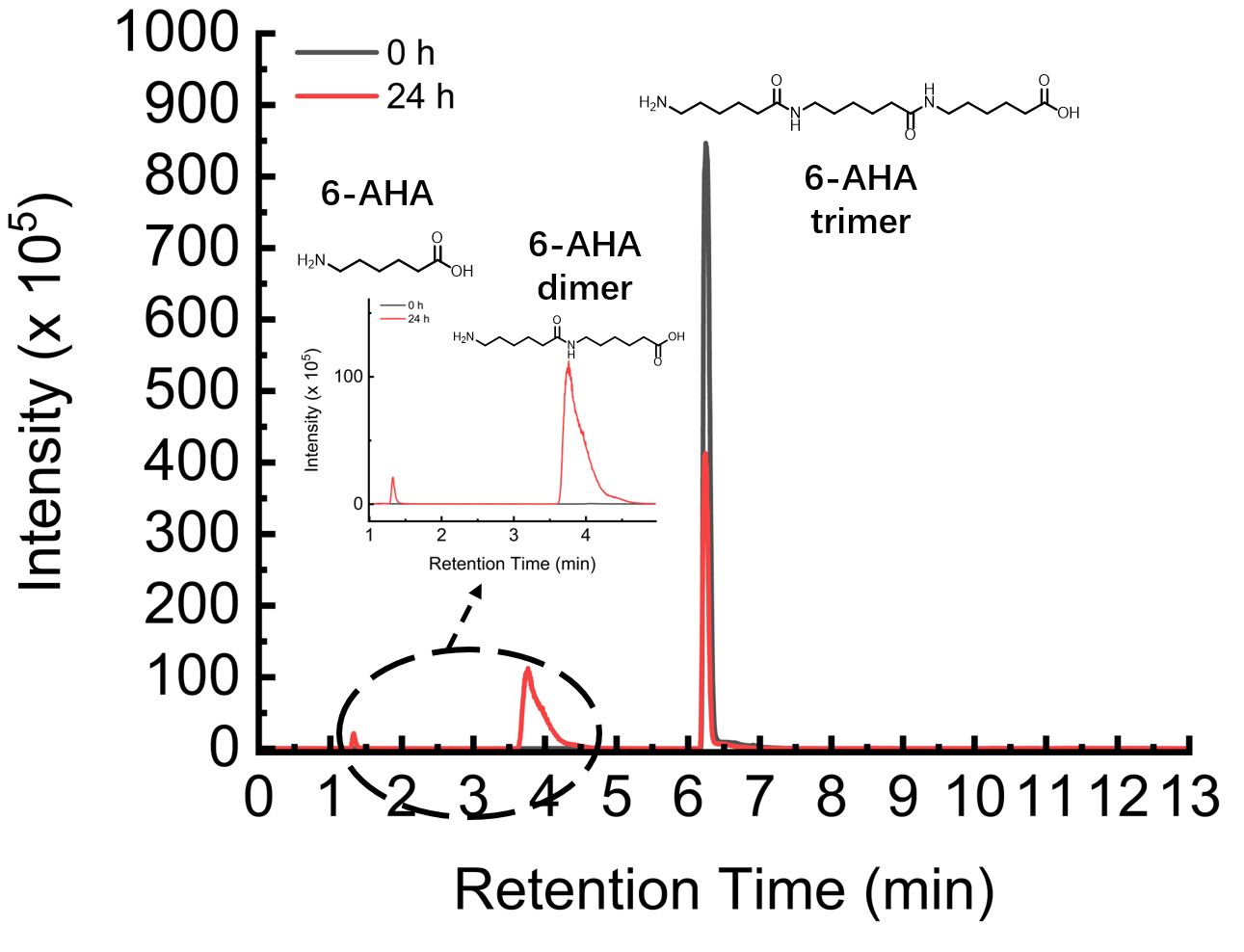

### **Figure S10.** UPLC-MS single ion recording (SIR) chromatogram (m/z (**2**): 358.49; m/z (**1**): 245.33; m/z (6-AHA): 132.18) showing degradation of **2** (500 µM) following incubation with 100 µM TmbB at 55 °C for 24 h.

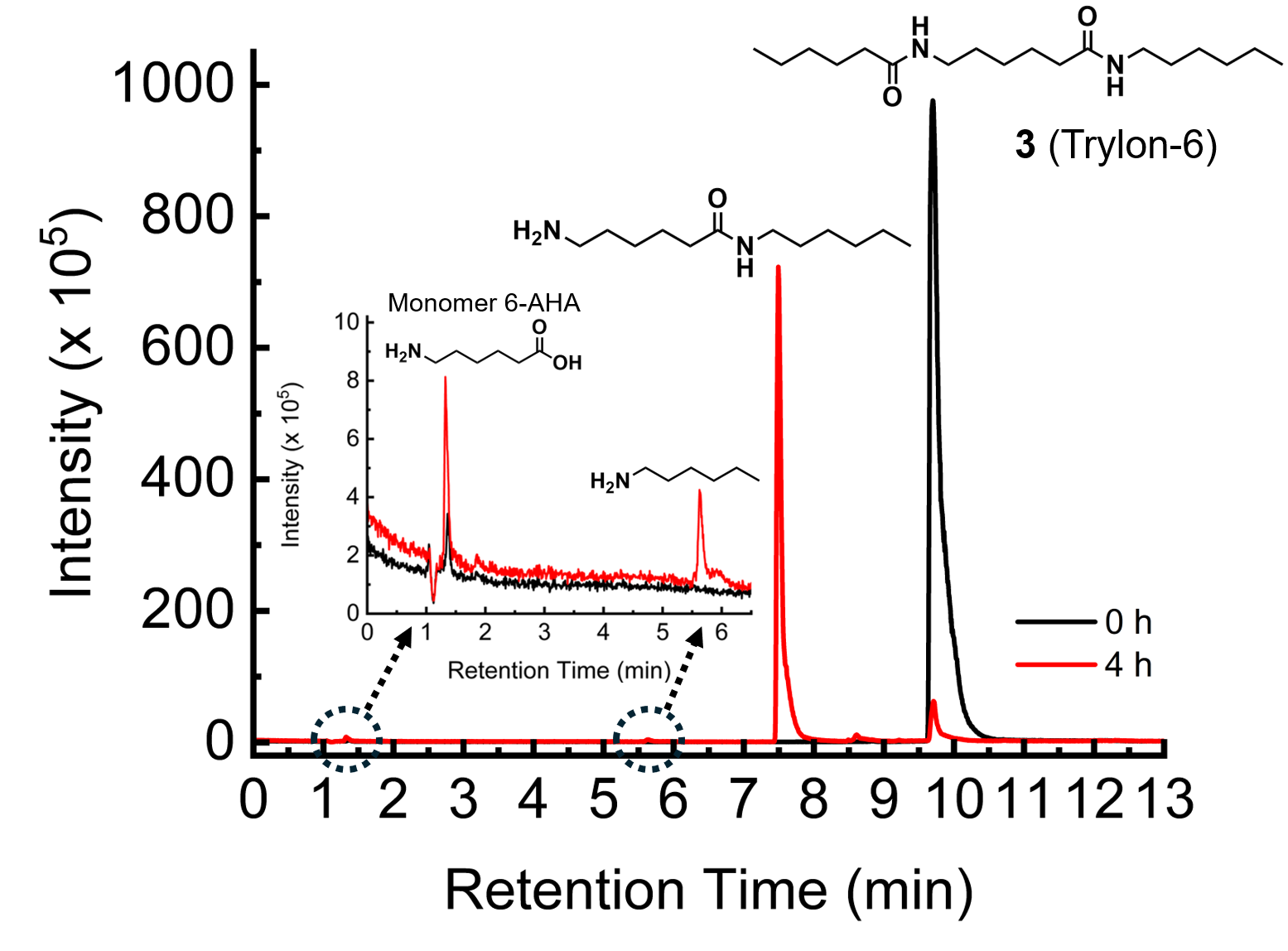

**Figure S11.** UPLC-MS single ion recording (SIR) showing degradation of **3** following incubation with 10 µM TmbB at 50 °C for 4 h. Selected m/z values: 313.51 (**3**); 215.36 (**6**); 132.18 (6-AHA); 102.20 (1-hexylamine).

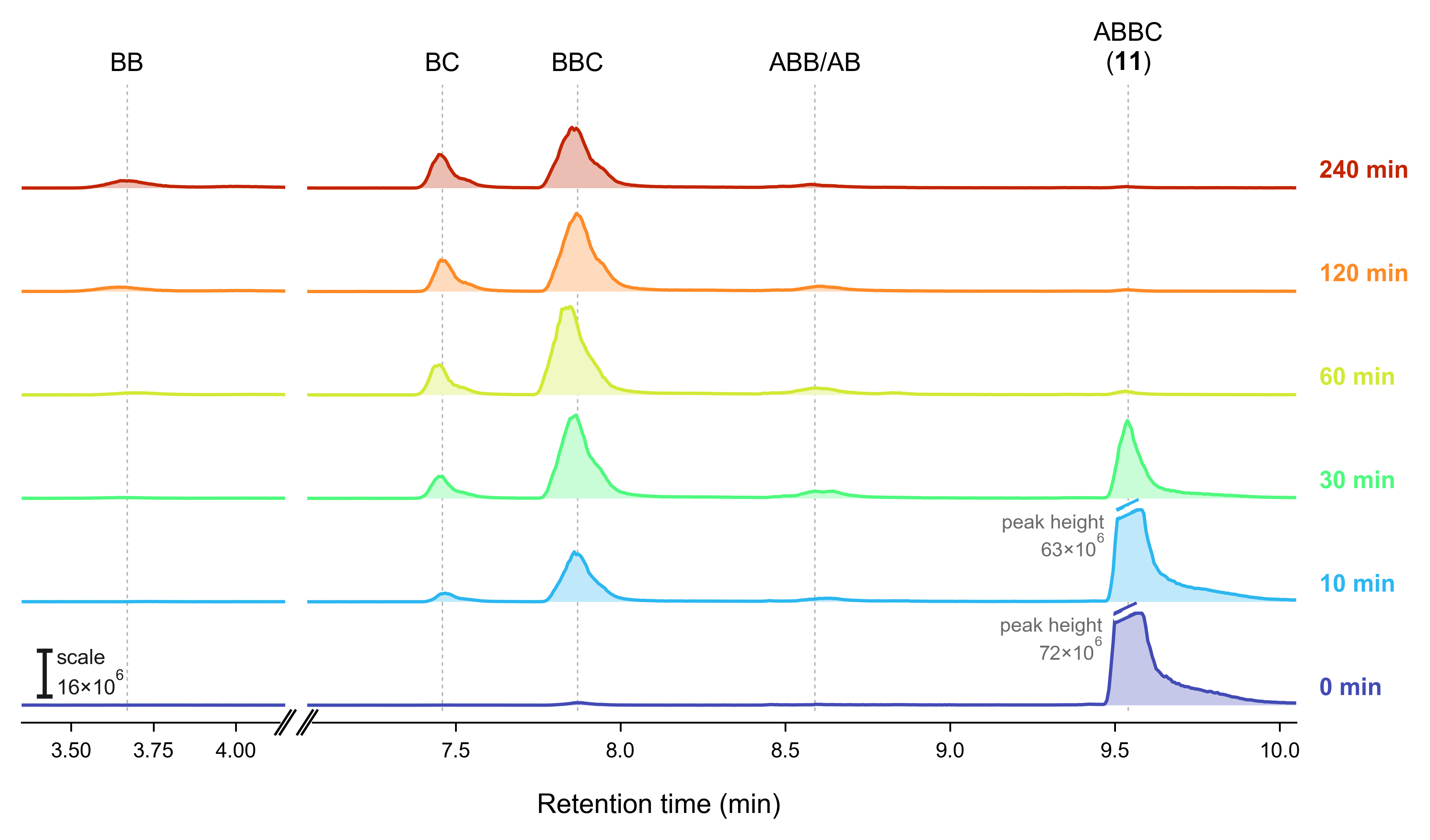

### **Figure S12.** A stacked series of chromatograms obtained after incubating 10 µM TmbB against 500 µM **11** for 0, 10, 30, 60, 120 and 240 min at pH 8.0 (100 mM Tris) at 50 °C. All traces share one intensity scale, given by the scale bar, so a peak may be compared directly between time points. The x-axis is broken between 4.2 and 7.0 min, a window in which no trace carries a peak. The ABBC peak exceeds the intensity range at 0 and 10 min, as indicated by breaks across these traces, and the numerical peak height observed for each. Products are labelled using the nomenclature in Figure 2. ABB and AB co-elute at 8.6 min.

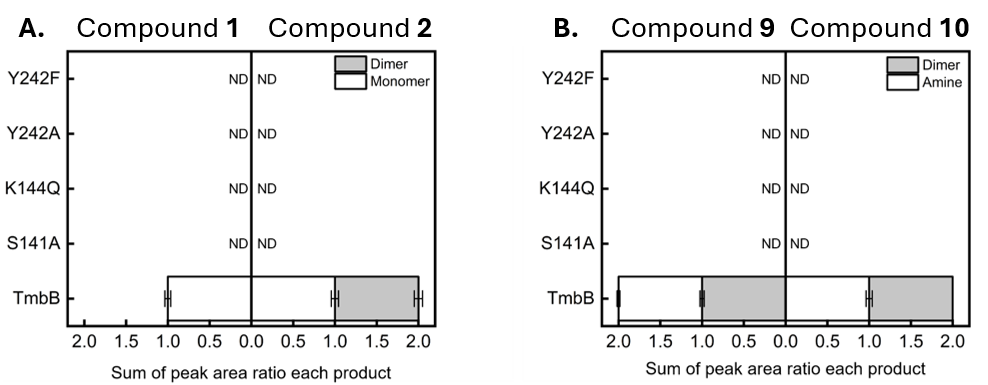

**Figure S13.** Comparison of catalytic-triad variant activities toward two substrate groups: the nylon-6 mimics (compound **1** and **2**; A), and the nylon-6,6 mimics (compound **9** and **10**; B). The compounds are listed in Table 2. Data represents triplicate assays. n.d.: no product detected.

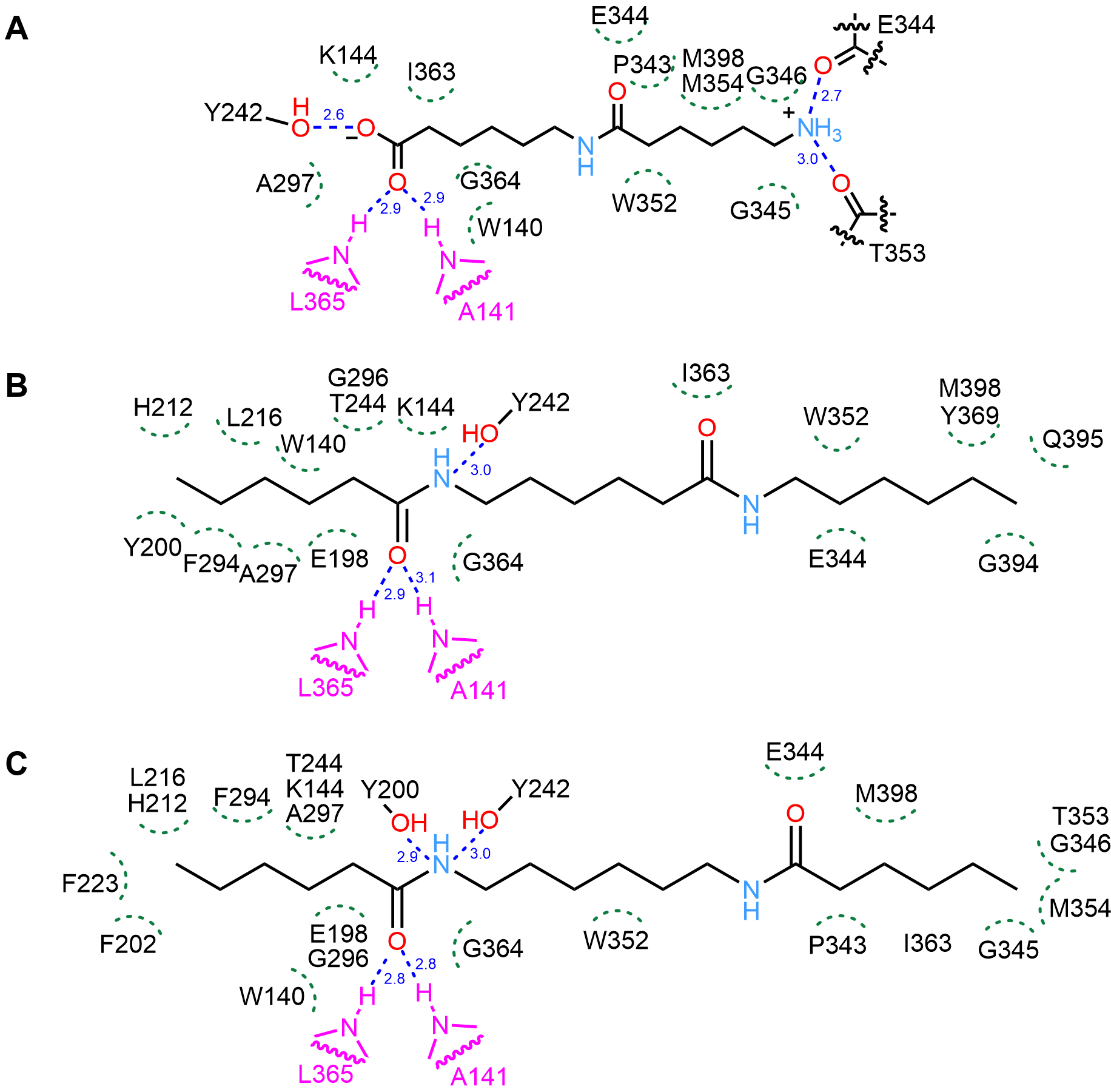

**Figure S14.** Contacts between TmbB-S141A and ligands **1** (A; PDB 39AR), **3** (B; PDB 38NO), and **10** (C; PDB 38MU). Chain A is shown for each structure, as representative of the four chains in the asymmetric unit. Blue dashed lines are hydrogen bonds, with interatomic distances in Å; A141 denotes the S141A substitution, and the magenta backbone amides of A141 and L365 form the oxyanion hole. Remaining contacts within 5.0 Å are drawn as green arcs. In (A), the terminal carboxylate of **1** occupies the oxyanion hole in place of an amide, leaving the single amide bond of compound **1** 9.6 Å from the C_β_ of S141A.

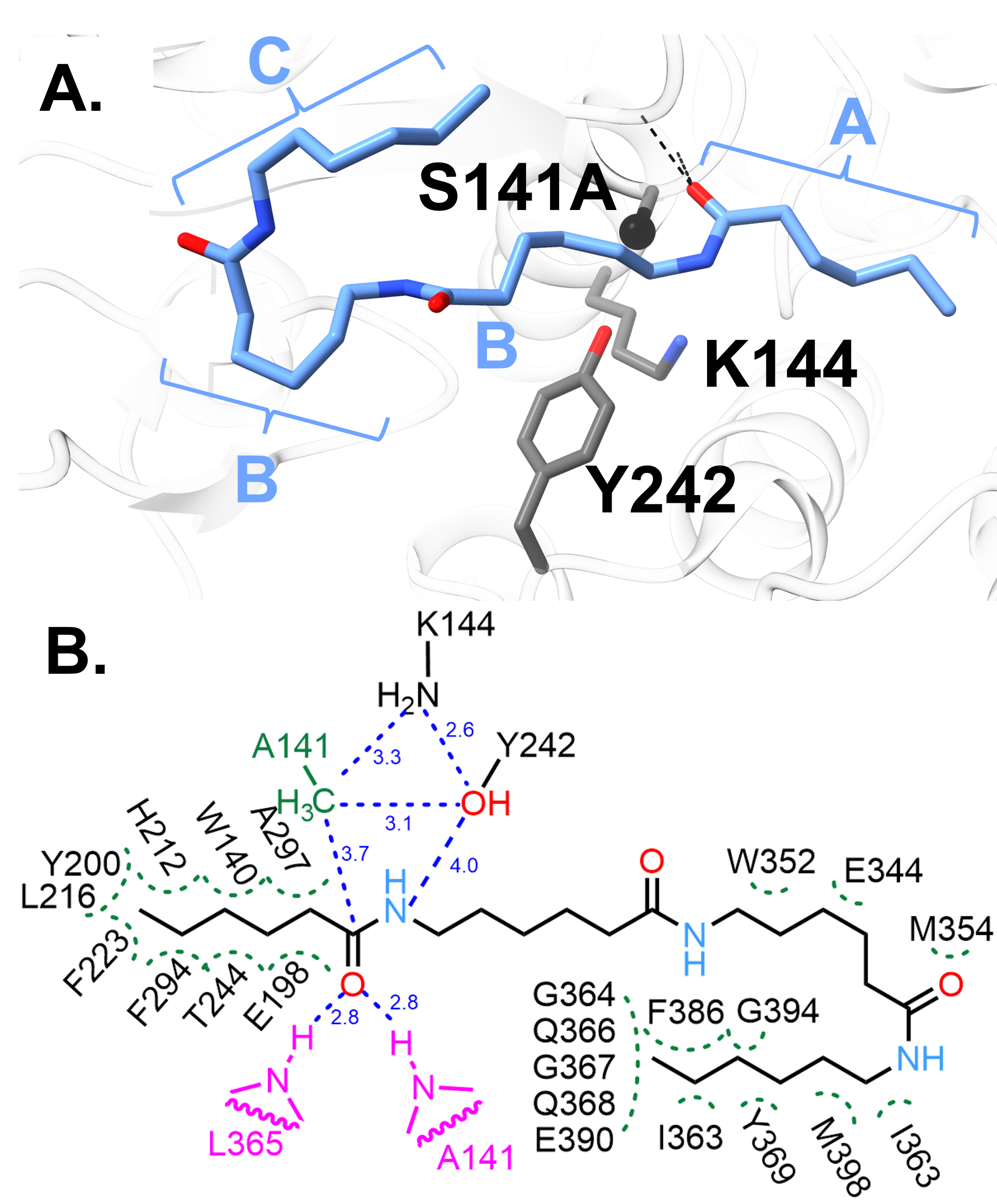

**Figure S15.** The second binding register of **11** in TmbB-S141A. (A) Compound **11** bound in chain B of the TmbB-S141A complex (PDB 38ZB), shown at the same orientation and scale as Figure 4A. The black sphere marks the C_β_ of S141A. The substrate is shifted by one 6-AHA unit relative to chains A, C and D, placing a terminal amide at the position of the nucleophile. Dashed lines are hydrogen bonds from the amide carbonyl oxygen to the backbone amides of S141A and L365 (2.8 Å each; backbone atoms omitted for clarity). In this chain, **11** is modelled as two half-occupancy conformations, of which the catalytically productive one is shown. The protein shown is that of chain A, which superposes on chain B with an RMSD of 0.10 Å over 384 C_α_. (B) Contacts of **11** in chain B in this register. Blue dashed lines give interatomic distances in Å. Those involving the -CH_3_ group of A141 describe the geometry of the nucleophile position rather than hydrogen bonds. In this register, the Y242 hydroxyl lies 4.0 Å from the amide nitrogen and makes no hydrogen bond, against 3.0 Å in chain A. Contacts within 5.0 Å are shown with green arcs.

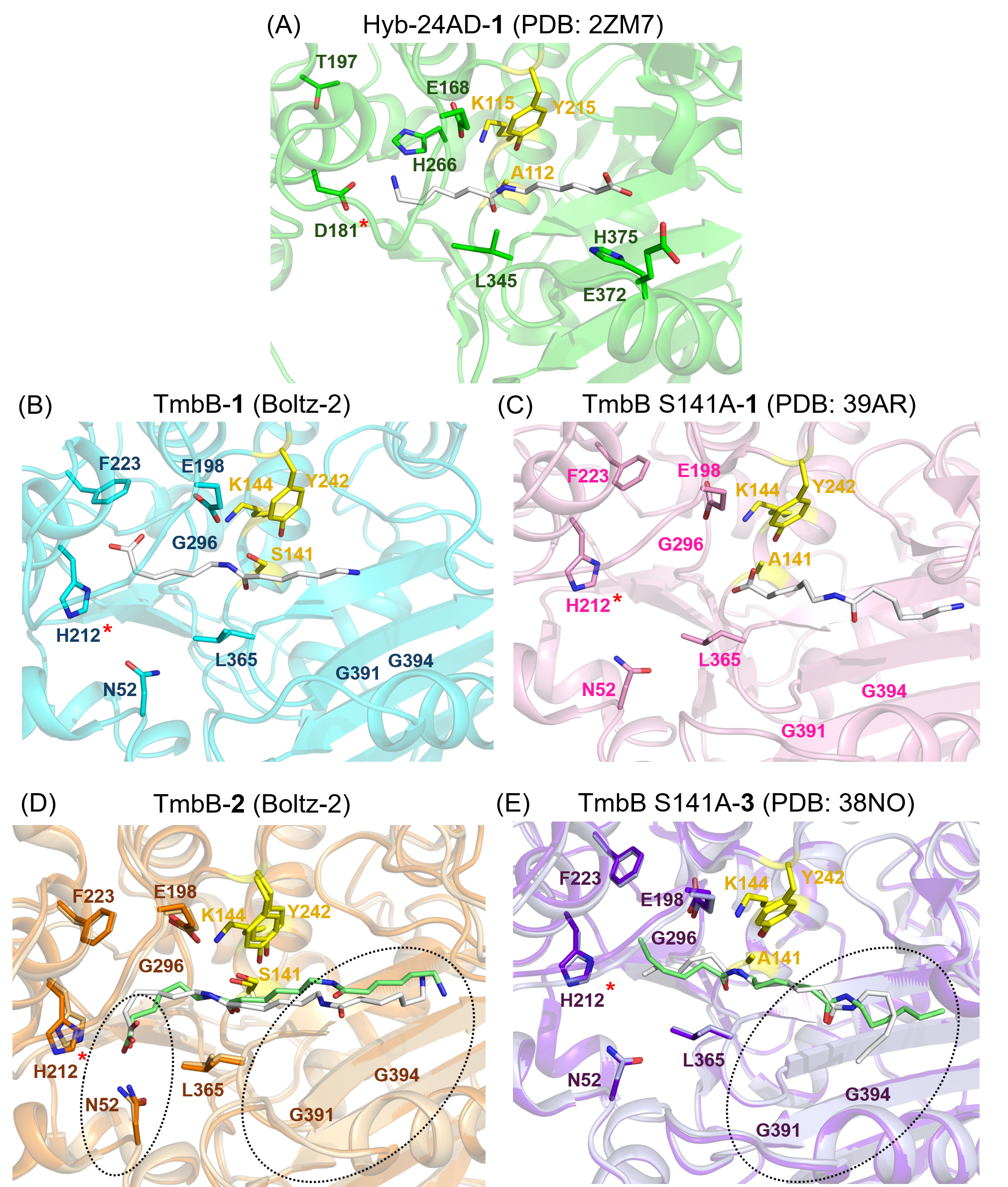

**Figure S16.** Identification of residues targeted for site-directed mutagenesis in TmbB. (A) The catalytic triad (yellow) and the critical **D**181 (asterisk) that anchor **1** in Hyb-24AD (PDB 2ZM7). (B) The Boltz-2 model for TmbB predicted that **1** would bind in the opposite orientation, still placing the central amide near the catalytic S141. (C) The crystal structure of TmbB-S141A with **1** (PDB 39AR) instead showed the substrate's carboxylate, not the amide, within the oxyanion hole. (D) Two Boltz-2 poses of the trimer **2**, rank 1 (white) and rank 2 (green), overlaid to show the conformational range available to the ligand. (E) Compound **3** in chains A (white) and C (green) of the TmbB-S141A complex (PDB 38NO), overlaid to show the same range among the crystallographic copies. The two copies differ by 1.98 Å RMSD across the 22 atoms of **3**, against 0.45 Å over 385 Cα for the protein chains themselves. Residues comprising the catalytic triad are shown in yellow, and ligands are white except where a second pose is overlaid in green. Additional residues located within the catalytic pocket are labeled with their residue numbers.

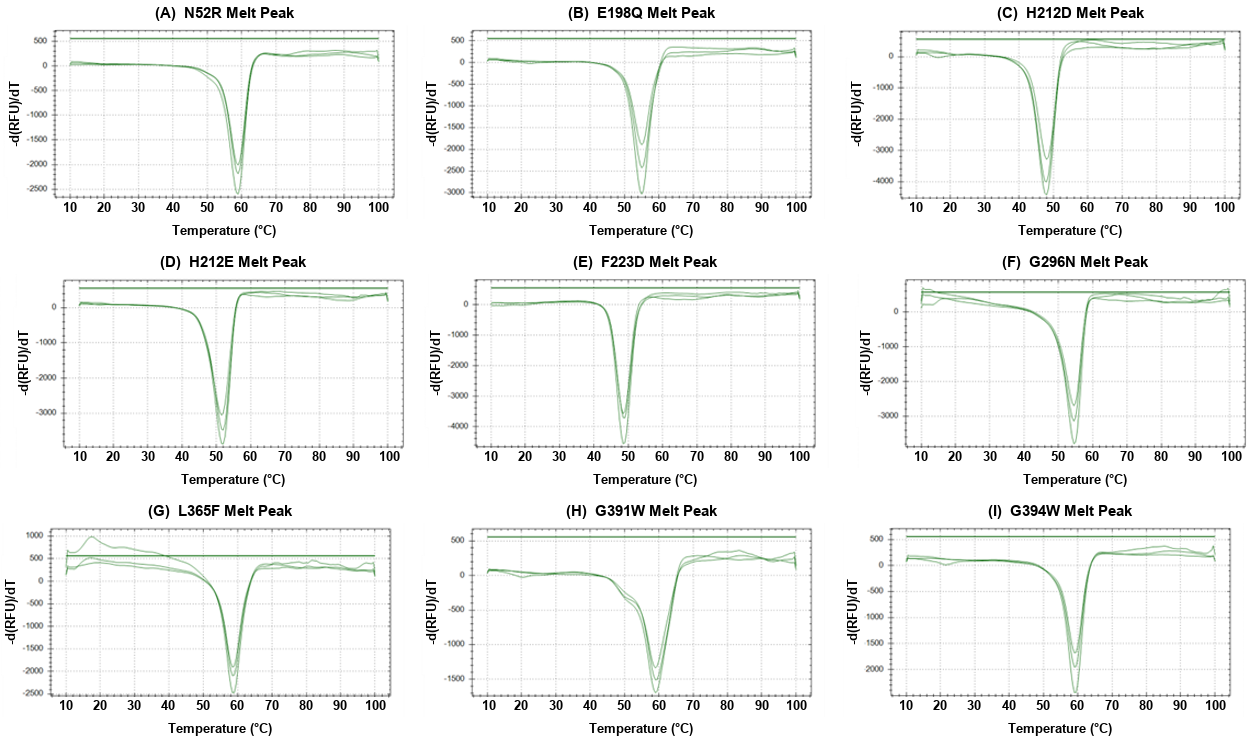

**Figure S17.** Thermal unfolding profiles of TmbB single variants. Thermal stability of the single amino acid substitution variants of TmbB was assessed, including (A) N52R, (B) E198Q, (C) H212D, (D) H212E, (E) F223D, (F) G296N, (G) L365F, (H) G391W, and (I) G394W. Each protein was incubated at a concentration of 10 µM (448 µg/mL) in 50 mM Tris-HCl buffer at pH 7.6, containing 0.3 M NaCl, 10% glycerol, and 5 x SYPRO™ Orange dye. Samples were subjected to a temperature gradient from 10 °C to 100 °C in 0.5 °C increments, with each step held for 10 seconds. Fluorescence intensity was recorded at 568 nm. All experiments were performed in triplicate, and the corresponding melting temperatures are summarized in Table S4.

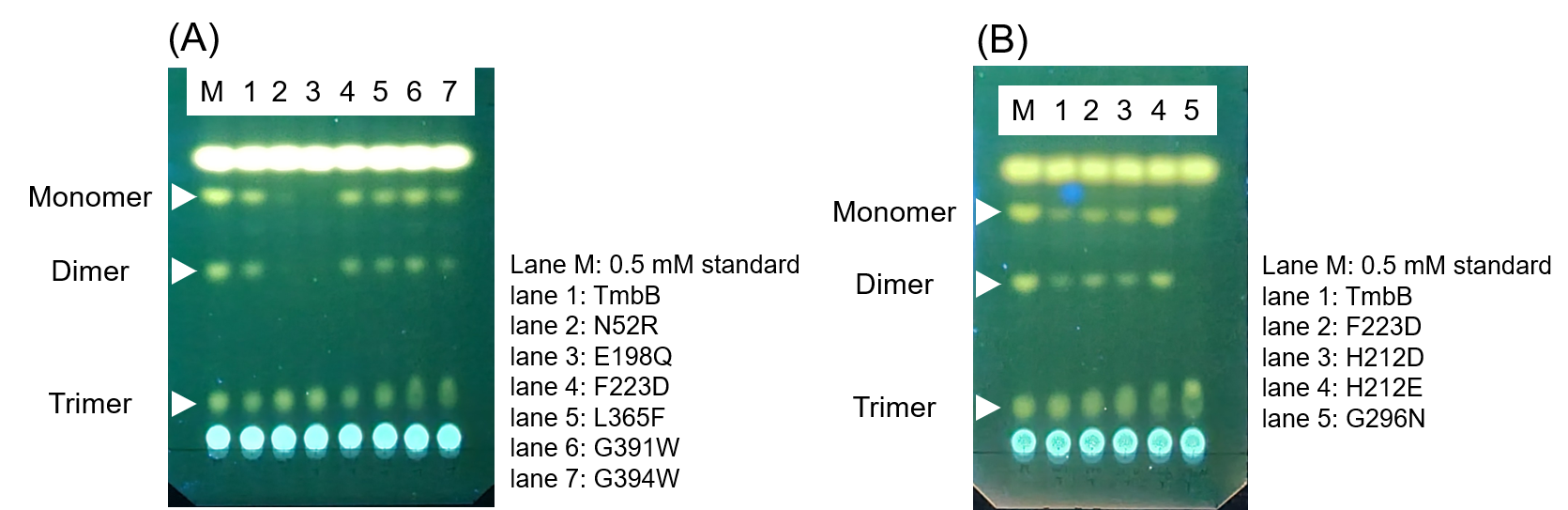

**Figure S18.** Analysis of reactions of TmbB variants with **2** by thin layer chromatography. TmbB and variants (10 µM) were incubated with 0.5 mM trimer **2**, pH 8.0, 40 °C, for 24 h. The reaction mixtures were dansylated, applied to TLC plate as three consecutive 1 µL aliquots, resolved with acetonitrile and ethyl acetate (20:80, v/v) containing 1% formic acid, then illuminated under 364 nm light. (**A**) Lane M: standards of 0.5 mM monomer 6-AHA, dimer **1**, and trimer **2**; lane 1: TmbB; lane 2: N52R; lane 3: E198Q; lane 4: F223D; lane 5: L365F; lane 6: G391W; lane 7: G394W. (**B**) Lane 1: TmbB; lane 2: F223D; lane 3: H212D; lane 4: H212E; lane 5: G296N.

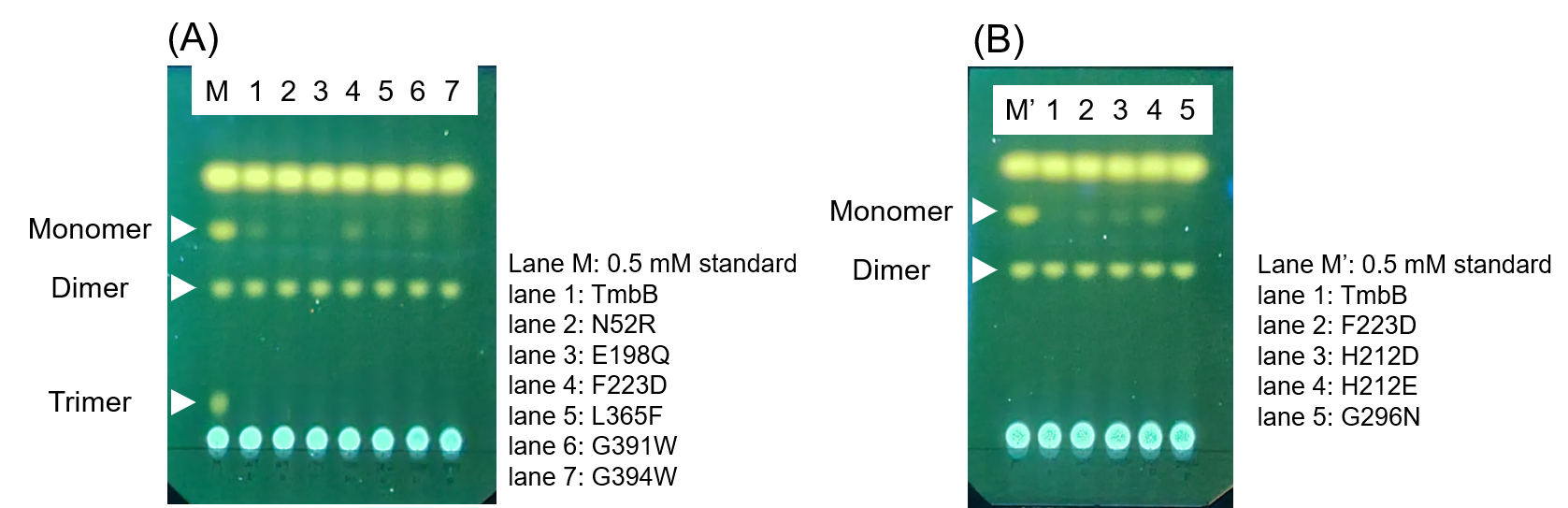

**Figure S19.** Analysis of reactions of TmbB variants with **1** by thin layer chromatography. TmbB and variants (10 µM) were incubated with 0.5 mM dimer **1**, pH 8.0, 40 °C for 24 hours. The reaction mixtures were dansylated, applied to TLC plate as three consecutive 1 µL aliquots, resolved with acetonitrile and ethyl acetate (20:80, v/v) containing 1% formic acid, then illuminated under 364 nm light. (**A**) Lane M: Mixture of 0.5 mM monomer 6-AHA, dimer **1**, and trimer **2**; lane 1: TmbB; lane 2: N52R; lane 3: E198Q; lane 4: F223D; lane 5: L365F; lane 6: G391W; lane 7: G394W. (**B**) Lane M′: Mixture of 0.5 mM monomer 6-AHA, and dimer **1**; lane 1: TmbB; lane 2: F223D; lane 3: H212D; lane 4: H212E; lane 5: G296N.

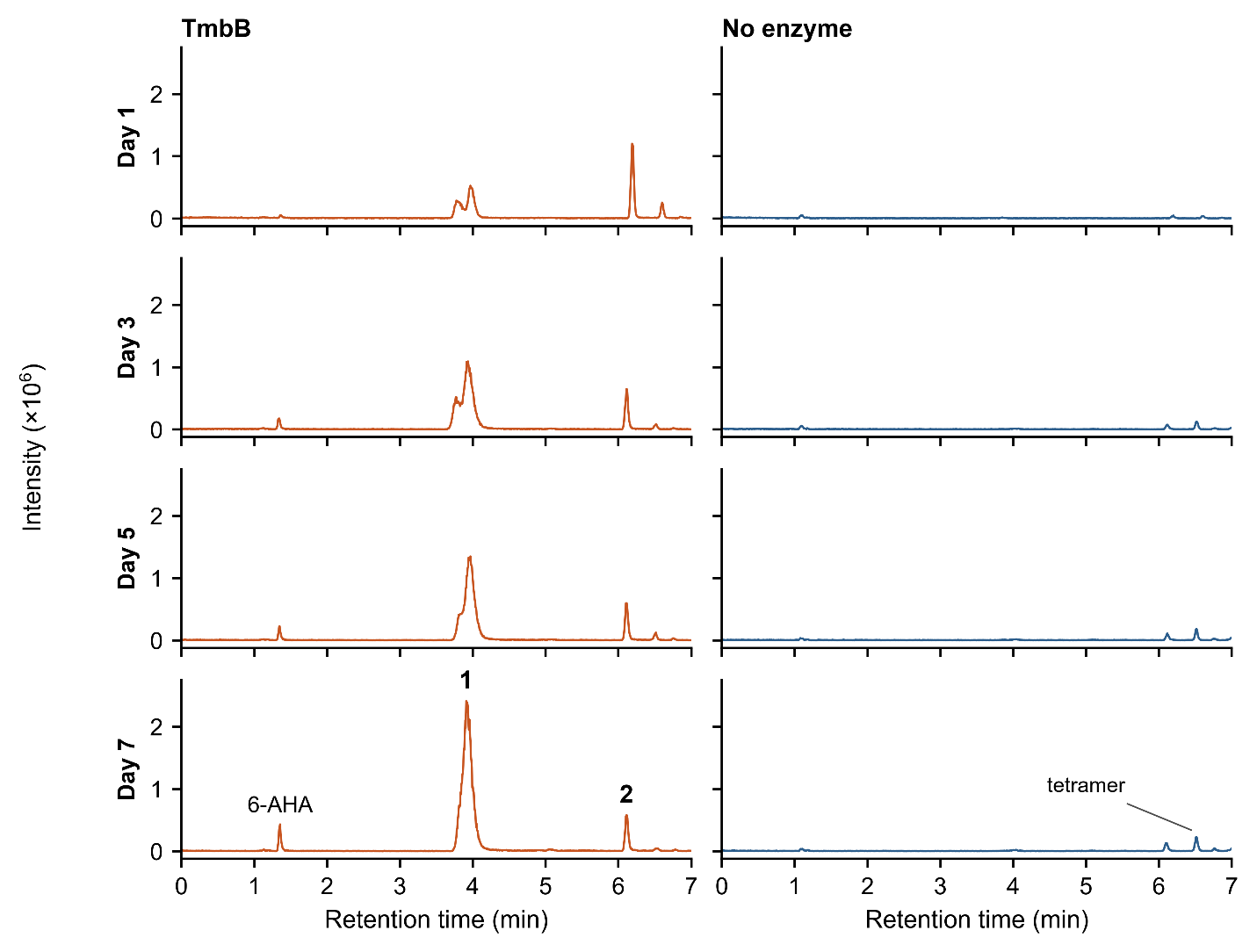

**Figure S20.** Representative time course of nylon-6 film degradation by TmbB, monitored by UPLC-MS. Nylon-6 films (7.2 mg) were incubated in 100 mM Tris-HCl (pH 8.0) at 45 °C with shaking at 400 rpm in the presence of enzyme (100 µM) or buffer alone (control), and soluble products were sampled after 1, 3, 5 and 7 days. Traces are selected ion recordings from one of three independent reactions, and all panels share a common intensity scale. Peaks are labelled for 6-aminohexanoic acid (6-AHA), **1**, **2**, and the linear tetramer of nylon-6. TmbB released 6-AHA, **1**, and **2** at every timepoint. In the control, 6-AHA was not detected and **1** was present only in trace amounts, while minor quantities of **2** and the tetramer were observed. Trimer **2** was most abundant at day 1 and declined thereafter, consistent with slow turnover of this species by TmbB.

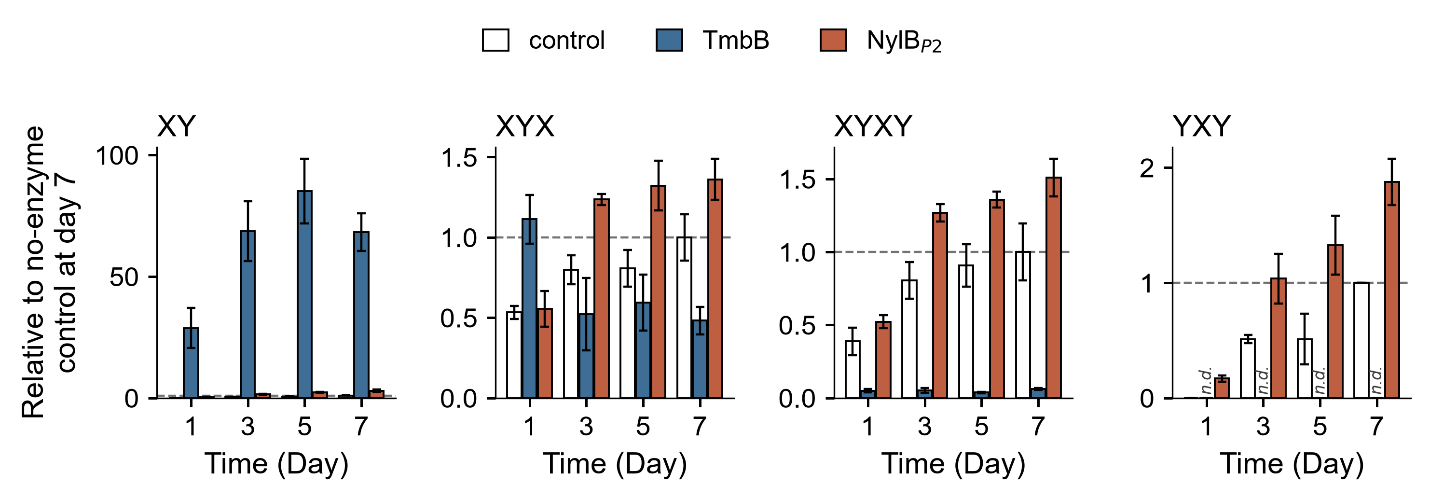

**Figure S21.** Nylon-6,6 oligomers released from film over seven days, with and without enzyme. Nylon-6,6 films (7.20 mg) were incubated in 100 mM Tris-HCl buffer (pH 8.0) at 45 °C with agitation (400 rpm) in the presence of 100 µM enzyme or buffer alone (control). Soluble products were quantified by UPLC-MS. Each species is expressed relative to the no-enzyme control at day 7 (dashed line), so values below the line indicate less of that species than the film releases on its own. X = adipic acid, Y = hexamethylenediamine. n.d., not detected; YXY was not detected in the day 1 control, nor in any sampled timepoints with TmbB. Data represent the mean ± SD of three independent experiments.

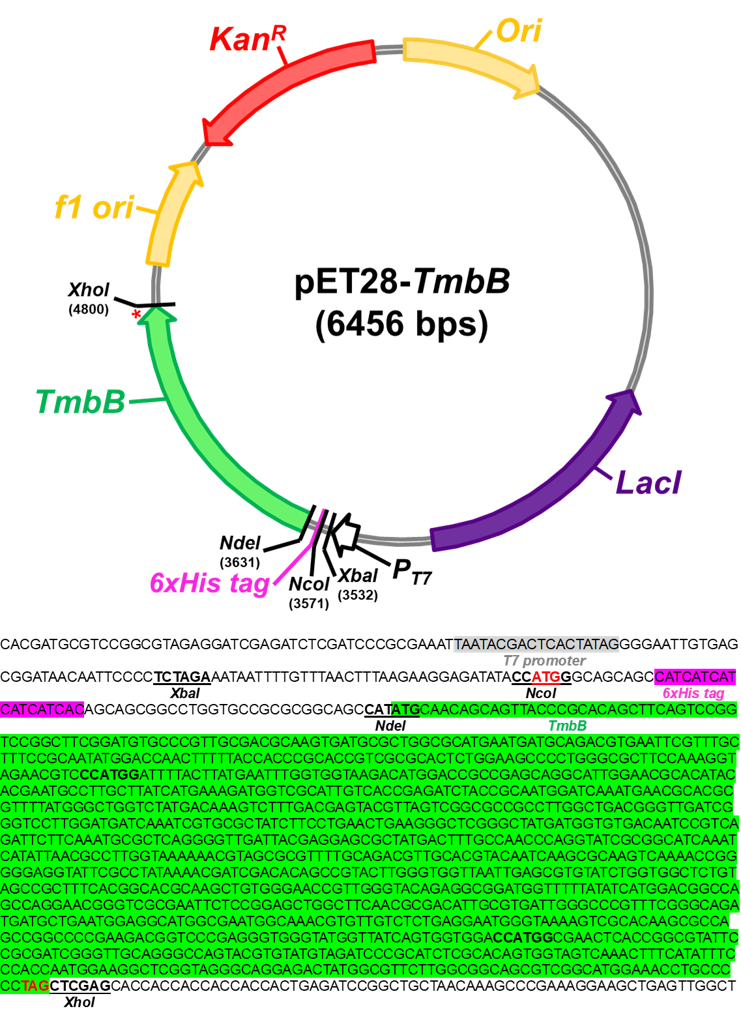

**Figure S22.** Plasmid map of pET28-TmbB. The DNA sequence including *tmbB* (green) are shown from the T7 promoter to the termination codon. Abbreviations: Kan^R^ (kanamycin resistance), *lacI* (lac repressor), *ori* (origin), f1 *ori* (f1 origin), P_T7_ (T7 promoter) and 6xHis tag (six histidine tag). Other genes, such as *tmcB*, *tpxB*, *hvmB*, and *sftB*, have been constructed with the same structural design.

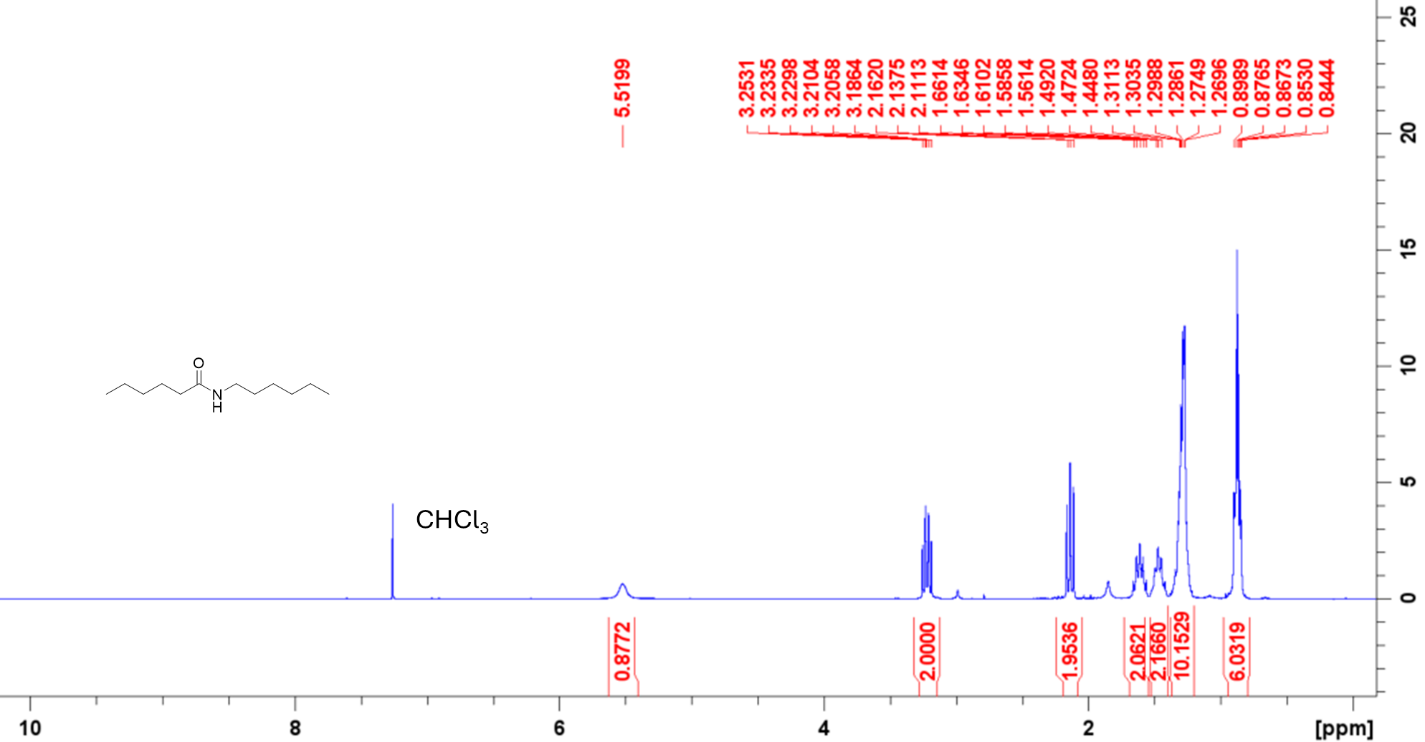

### **Figure S23.** ^1^H NMR spectrum (400 MHz, CDCl_3_) of **4**.

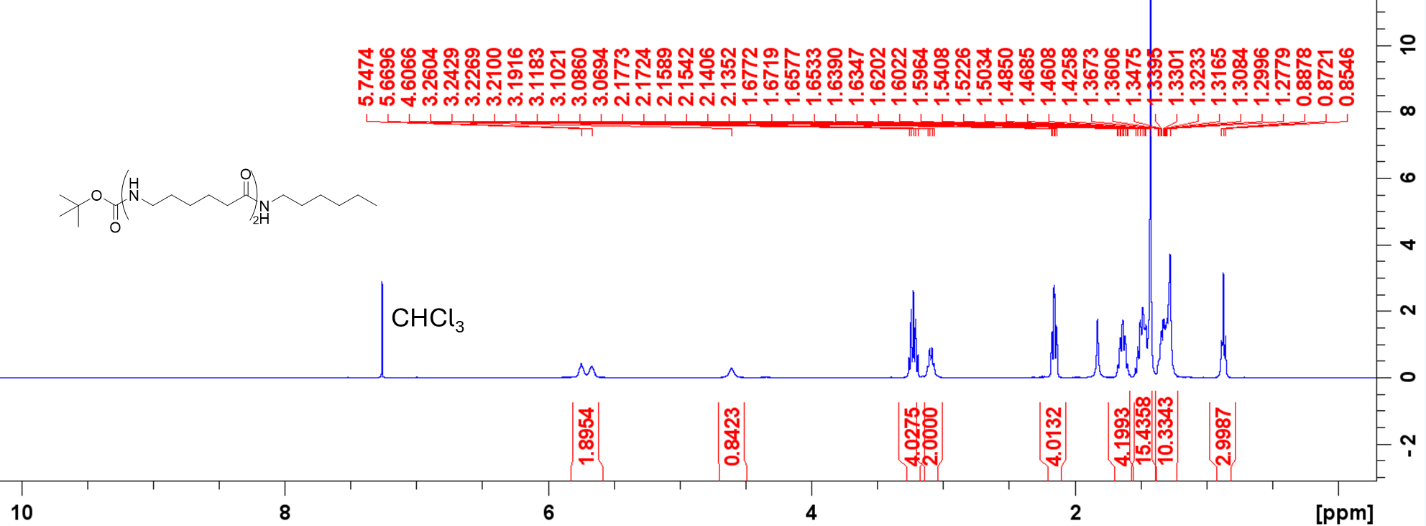

### **Figure S24.** ^1^H NMR spectrum (400 MHz, CDCl_3_) of **Boc-S1**.

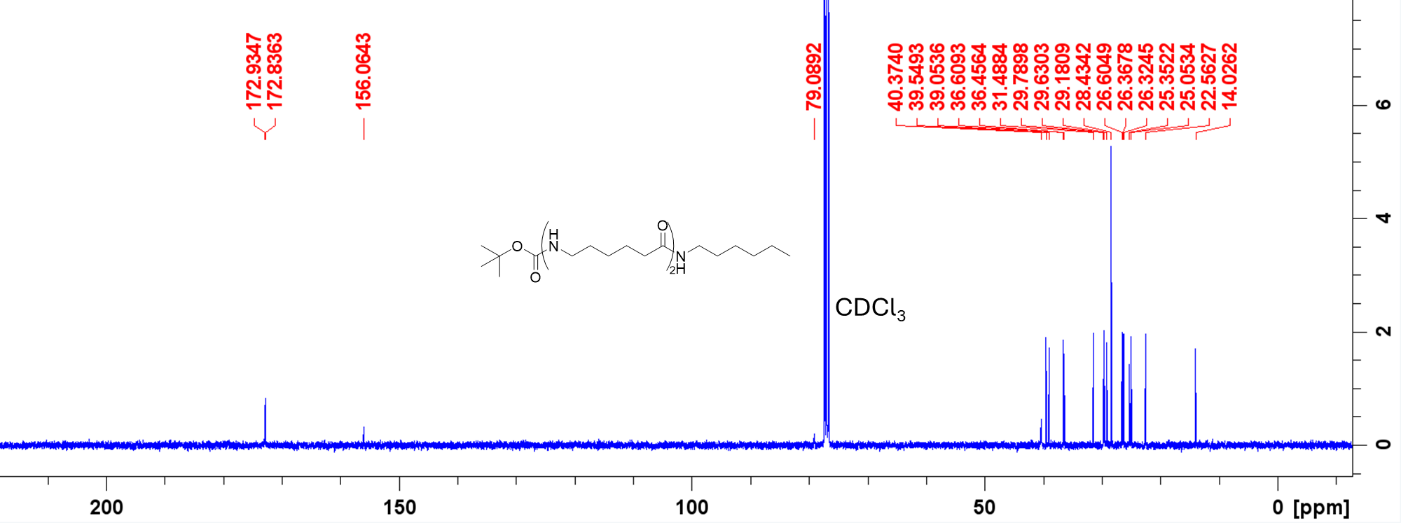

### **Figure S25.** ^13^C NMR spectrum (101 MHz, CDCl_3_) of **Boc-S1**.

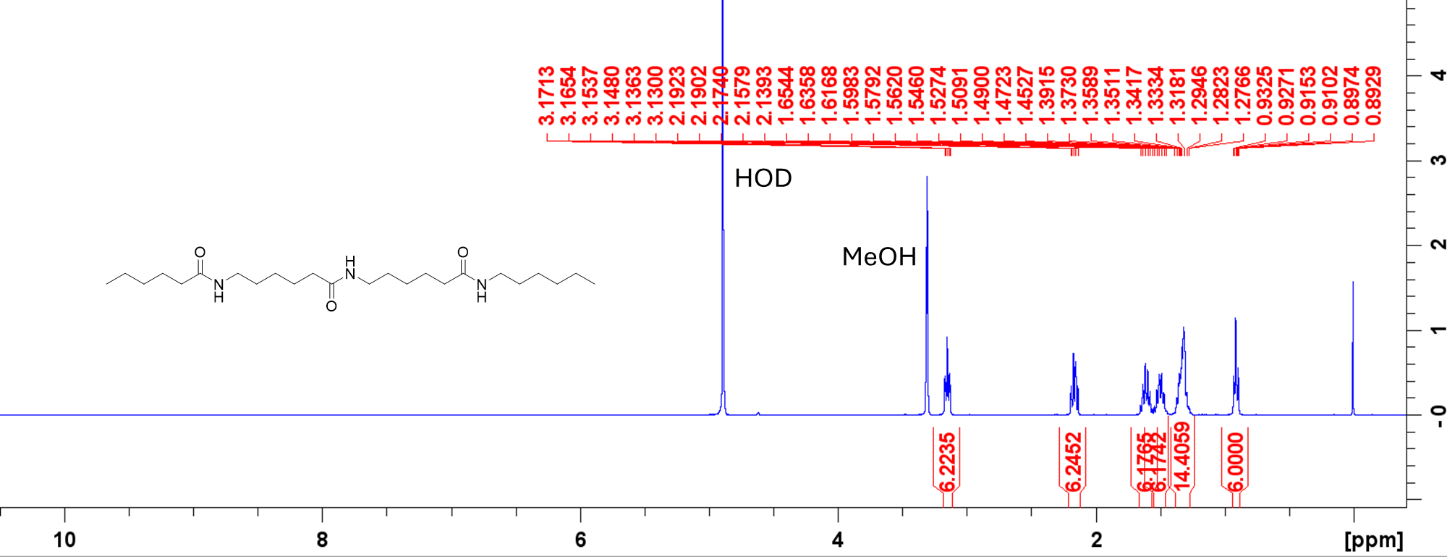

### **Figure S26.** ^1^H NMR spectrum (400 MHz, CD_3_OD) of **11**.

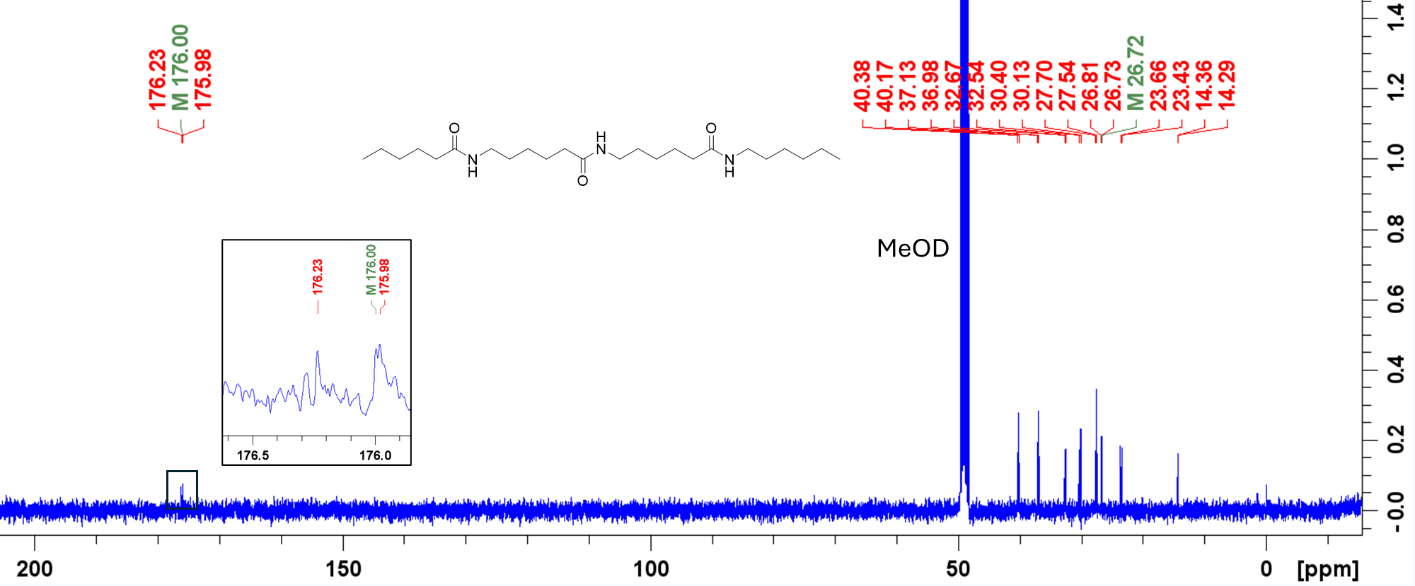

### **Figure S27.** ^13^C NMR spectrum (101 MHz, CD_3_OD) of **11**.

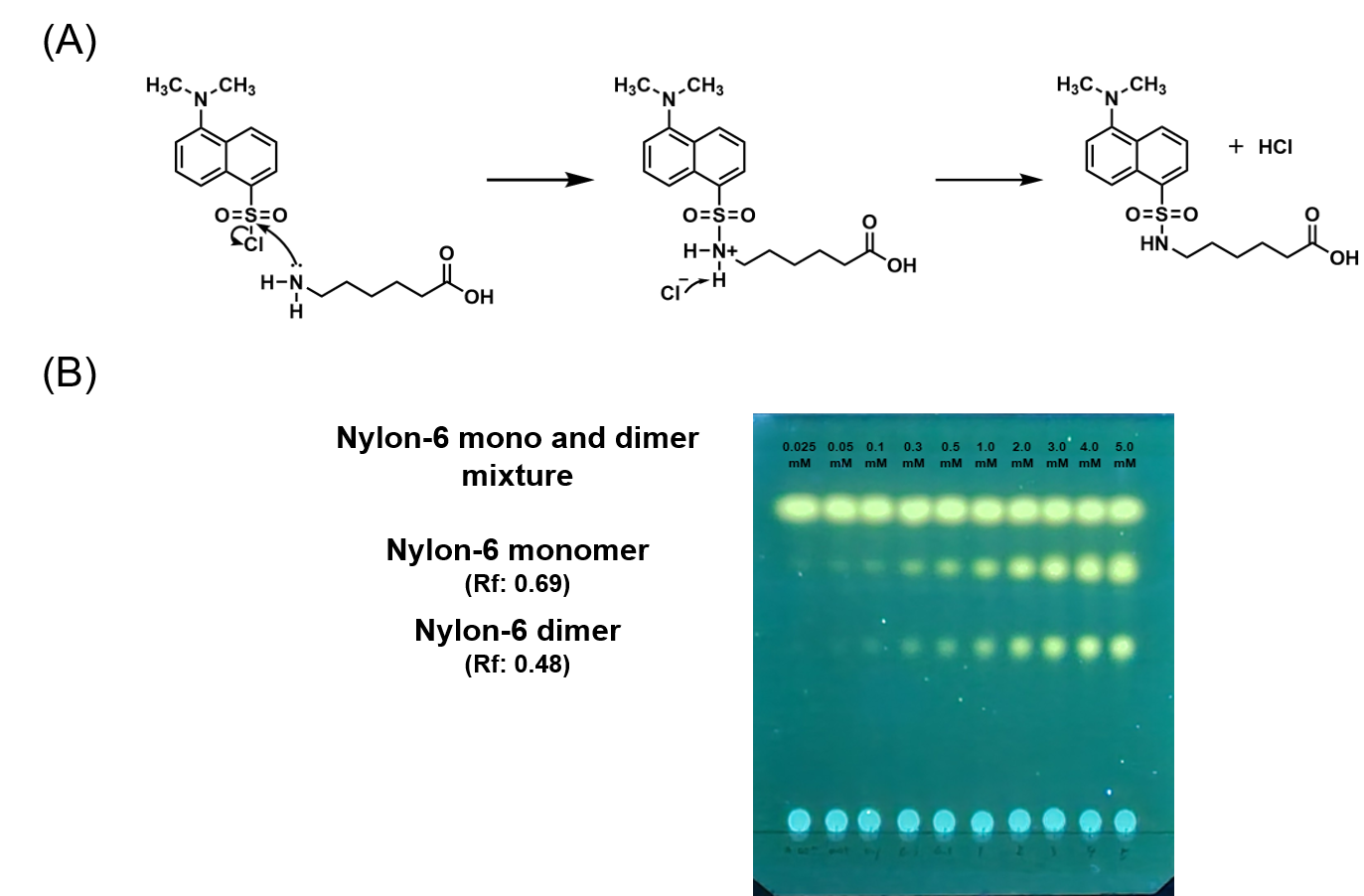

**Figure S28.** Identification of dansylated nylon-6 standards by thin layer chromatography. (A) Reaction scheme illustrating the dansylation of 6-aminohexanoic acid (6-AHA) monomer. (B) Thin layer chromatography (TLC) showing the separation of 1-µL samples ranging from 0.025 mM to 5.0 mM of dansylated nylon-6 monomer and dimer under 364 nm irradiation. Fluorescent spots corresponding to each concentration are indicated. All experiments were performed in triplicate.

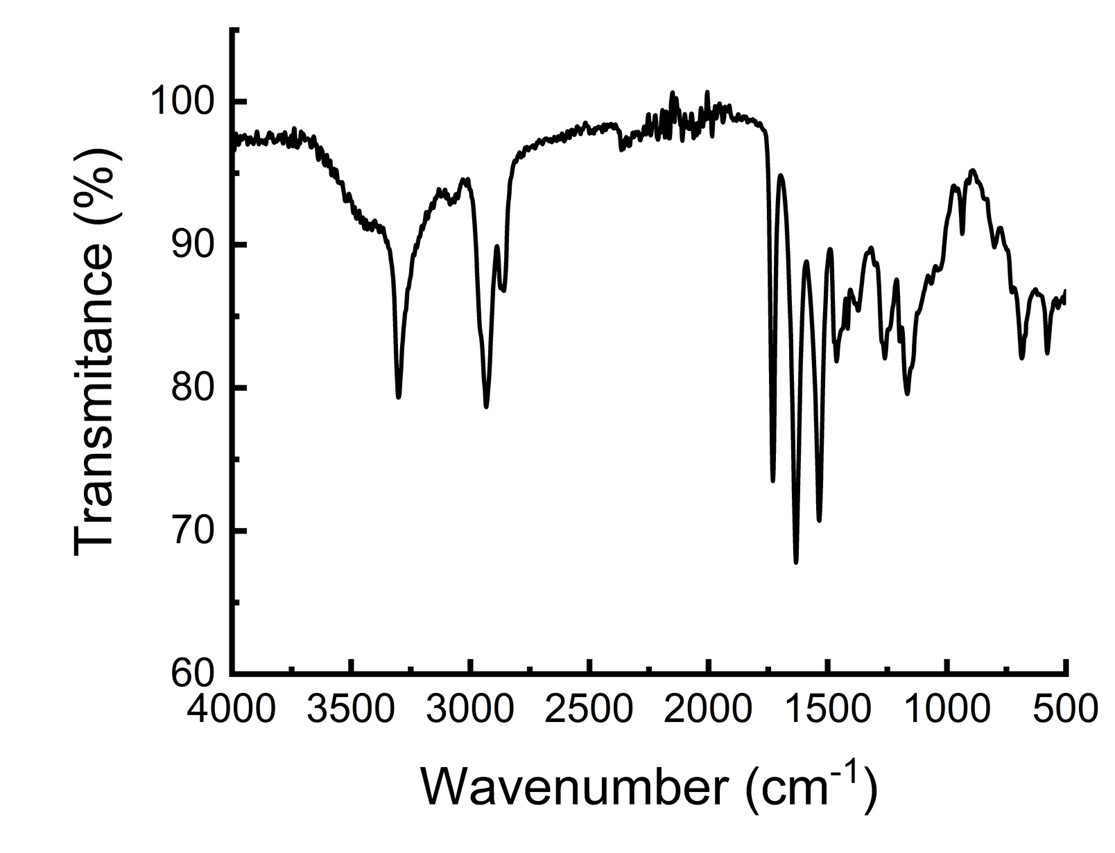

**Figure S29.** Fourier transform infrared (FTIR) spectrum of nylon-6,6 film. Nylon-6,6 film was synthesized on a laboratory scale, and its FTIR spectrum was recorded to confirm characteristic functional groups. The spectrum displays key absorption bands corresponding to N-H stretching (3300 cm^-1^), CH₂ stretching (2930 cm^-1^), amide I (C=O stretch, 1630 cm^-1^) and amide II (N-H bend / C-N stretch, 1535 cm^-1^) vibrations, indicative of successful polymer formation.
